# Revisiting the founding IS110 element reveals molecular diversification and pairing-register plasticity in bridge recombination

**DOI:** 10.64898/2026.12.16.774488

**Authors:** Zhiyu Zhong, Liyuan Jia, Lei Yang, Junfeng Ran, Rong Zheng, Ruikang Qiu, Haoyu Zeng, Min Zhang, Yuhui Sun

## Abstract

The discovery of bridge RNA (bRNA)-guided recombination in IS110-family transposable elements has opened new opportunities for programmable genome engineering. Yet IS110 itself, the founding member of this family, remains poorly understood. Here we investigate its natural transposition, clarify its previously ambiguous boundaries, and demonstrate preferential integration of its circular donor mimic into genomic poly-C targets. Its recombinase features a distinct DDDD catalytic motif and an extended coiled-coil linker predicted to contact DNA substrates. By reprogramming its bRNA target-binding loop, we uncover plasticity in RNA-DNA pairing registers, enabling a tunable recognition window. We further demonstrate stable chromosomal delivery and functional expression of biosynthetic pathways and identify high-producing strains through insertion-site diversification. These findings highlight pairing register as an additional dimension of bRNA design and establish IS110 as a programmable DNA integration platform for actinobacterial strain engineering.

## Introduction

As a bacterial insertion sequence (IS)^1^, IS110 was first identified in the 1980s in the model actinomycete *Streptomyces coelicolor* through its transposition from the chromosome into plasmids^2,3^, but the underlying mechanism was unknown. Nearly four decades later, the discovery of RNA-guided recombination in IS110-family elements provided a framework for understanding these transposable elements (Supplementary Fig. 1) ^4–6^.

Pioneering studies of IS621 established a mechanism in which a bridge RNA (bRNA) directs recombination between target and donor DNA^4,5,7^. The bRNA contains two DNA-binding loops: a target-binding loop (TBL) and a donor-binding loop (DBL), which recognize their respective DNA substrates and position them for strand exchange by a tetramer of IS621 recombinase. Reprogramming the bRNA guides in these interactions, namely the left and right target guides (LTG and RTG) paired with the corresponding target regions (LT and RT), and the left and right donor guides (LDG and RDG) paired with the donor regions (LD and RD), enables target and donor recognition to be altered without modifying the recombinase. Just as programmable nucleic acid recognition (binding, then cleavage or modification) has reshaped modern genome engineering^8,9^, this unique mechanism marks a paradigm shift in large-scale DNA rearrangements, including insertions, inversions and deletions, and has stimulated rapid efforts to mine diverse elements, engineer their components, and apply them in bacterial, mammalian, and plant cells^10–16^.

However, the IS110 family is highly diverse in recombinase sequence, bRNA architecture and associated DNA substrates^4,6,10,11,17,18^, whereas current understanding of bridge recombination is based on only a small fraction of family members. The founding IS110 itself has remained uncharacterized as a bridge recombination system, even with the emerging mechanistic framework. Among the challenges are defining its native DNA substrates and determining the base-pairing register between its poly-C target and the TBL. Elucidating its mechanism may also lay the groundwork for programmable genome engineering in its native host and other actinobacteria, an important group of soil-dwelling, antibiotic-producing bacteria that are often challenging to manipulate genetically^19–22^.

Here we characterize transposition-associated features of IS110 from *S. coelicolor* and establish its activity as a programmable bridge recombination system. We define its native circular donor, investigate its catalytic and bRNA-guided DNA recognition features, and demonstrate tolerance of alternative TBL-target base-pairing registers, enabling a tunable recognition window. We further demonstrate its utility for chromosomal delivery of a polyketide synthase (PKS) biosynthetic gene cluster (BGC) and insertion-site diversification of a non-ribosomal peptide synthetase (NRPS) encoding gene. Recognizing the limitations of conventional IS110-family classifications, we also propose a provisional framework integrating phylogenetic relationships and middle-region architectures of IS110-family recombinases to facilitate future comparative studies and discussions within the research community.

## Results

### Transposition of circularized IS110 into genomic poly-C targets

A first step towards understanding bridge recombination is to define the precise sequences of the target and donor DNA substrates. IS boundaries reflect the post-recombination state^4^, and the pre-recombination state can usually be inferred by comparing occupied and unoccupied loci. For IS110, however, this comparison was confounded by length-variable poly-C tracts flanking each copy (Supplementary Fig. 2). We therefore mapped the IS110 termini using the natural right-end-to-left-end (RE-LE) junction formed in the circular intermediate, which may represent the donor substrate for the next round of integration (Fig. 1a). Divergent-primer PCR confirmed the presence of IS110 mini-circles (Fig. 1b), and Sanger sequencing of the junction showed that the flanking poly-C tracts were not included apart from a single core C (Fig. 1c). On this basis, we revise the annotated length of IS110 from the previously estimated 1,550 bp^3^ to 1,540 bp and identify the native donor sequence from the junction.

**Fig. 1.**
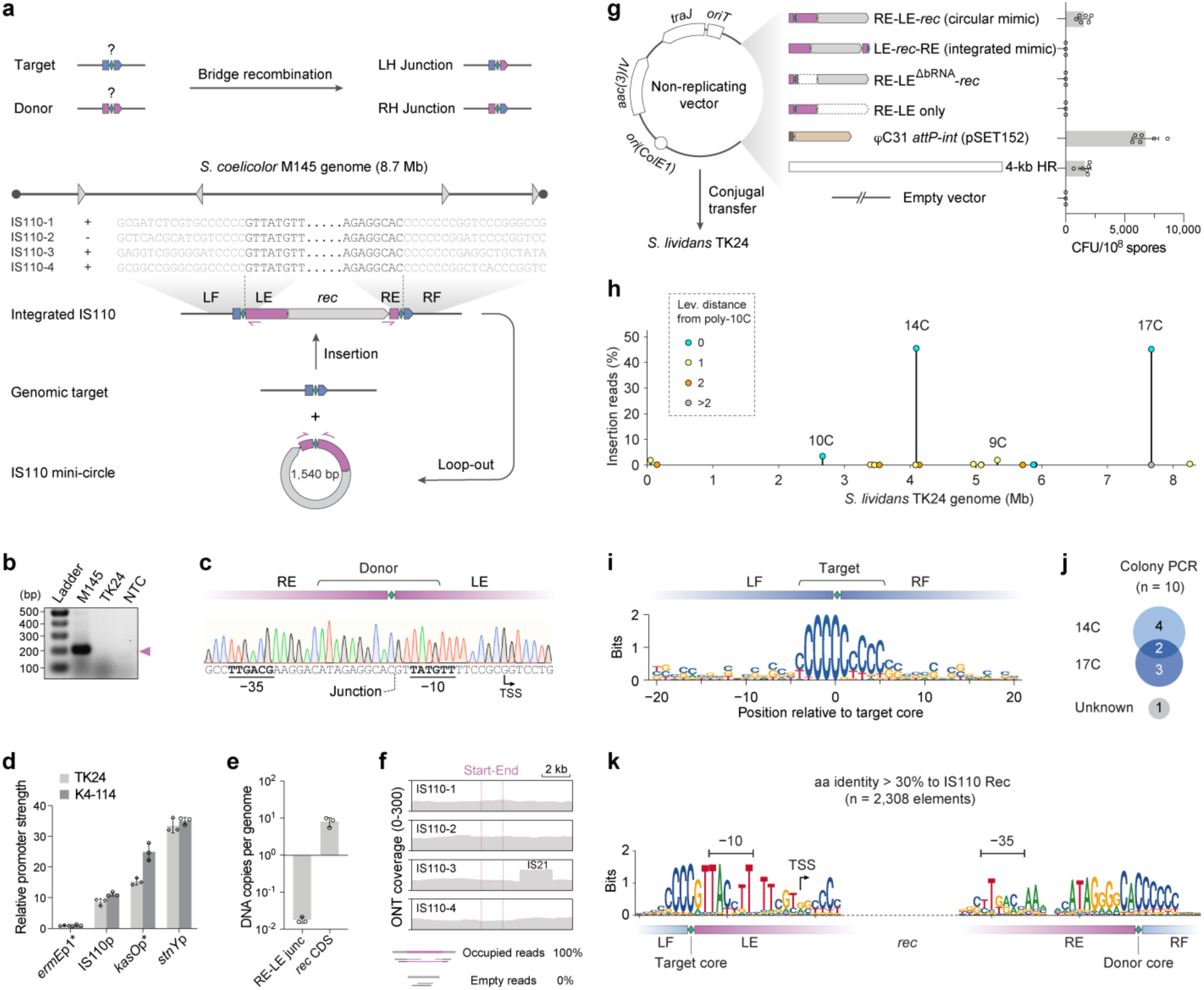
Identification of native donor and target of IS110 from its circular intermediates and transposition activity. **a**, Schematic aligning bridge recombination products with IS110 transposition. Bridge recombination between target and donor generates the left-half (LH) and right-half (RH) junction sequences observed at four integrated IS110 copies in the *S. coelicolor* M145 genome. The natural circular intermediate defines the native donor required for bridge recombination. LE, left end; RE, right end; *rec*, recombinase coding gene; LF, left flank; RF, right flank. **b**, PCR detection of the RE-LE junction using the divergent primer pair shown in (a). *S. lividans* TK24 lacks endogenous IS110. NTC, no-template control. **c**, Sanger sequencing of the RE-LE junction PCR product in M145. The −35 and −10 box are underlined. TSS, transcription start site. **d**, Relative promoter strength of IS110p in two *S. lividans* strains (TK24 and K4-114), measured using reporter gene expression and normalized to *ermE*p1*. Data are mean ± s.d. **e**, Relative DNA abundance in M145 as quantified by qPCR. **f**, ONT-seq coverage of the M145 genomic DNA around the four integrated IS110 copies. No reads spanning the predicted empty sites were detected. The genomic region downstream of IS110 copy-3 contains IS21. **g**, Chromosomal integration activity of plasmids carrying IS110 elements in TK24. These plasmids lack a *Streptomyces* replicon, allowing selection for chromosomal integration. *ori*(ColE1), *E. coli* replicon; *aac(3)IV*, apramycin-resistance gene; *oriT*, origin of transfer; *traJ*, *oriT*-binding protein gene. Data are mean ± s.d. **h**, Genome-wide insertion profile of circular IS110 mimic plasmid (pSBR06) in pooled TK24 exconjugants, determined by WGS at 480× coverage, 2 biorep combined for plotting. **i**, Sequence logo of 19 unweighted pSBR06 insertion sites. Information content is shown in bits. **j**, Summary of colony PCR results using primer pairs targeting the two major insertion sites. **k**, Conserved sequence logo of the IS110 boundaries in their integrated form.

Mini-circle formation reconstituted a junction promoter (IS110p), with a −35 box (TTGACG) in RE and a −10 box (TATGTT) in LE separated by an 18 bp spacer (Fig. 1c). Abundant forward-strand transcription from a plasmid carrying the RE-LE region was confirmed by strand-specific RNA sequencing (Supplementary Fig. 3). We found that IS110p exhibited host specific activity, being approximately tenfold stronger than *ermE*p1* in *Streptomyces* but showing no detectable activity in *E. coli* (Fig. 1d and Supplementary Fig. 4). In closely related IS110 elements, separated *Streptomyces* σ^70^-like −35 and −10 promoter motifs^23^ were also observed (Fig. 1k), suggesting that they may reconstitute functional promoters upon circularization to activate transcription, as described in IS621^4,7^ and earlier in other IS^24–26^.

Although the mini-circle was rare, at approximately one copy per 50 genome equivalents as quantified by qPCR (Fig. 1e), its persistent presence raised the question of whether it could deplete the original chromosomal copies or generate new insertions during our long-term laboratory propagation of *S. coelicolor* M145, since its genome was first sequenced in 2002^27^. Neither PCR nor long-read nanopore whole-genome sequencing (WGS) at 120× depth detected the predicted empty sites at any of the four native IS110 loci (Fig. 1f and Supplementary Fig. 5). This pattern is consistent with a copy-out-like model proposed for CazIS110, in which a mini-circle forms while preserving the original chromosomal copy^13^. WGS revealed a duplication of IS21 near IS110 copy-3, whereas only one candidate read supported an additional IS110 insertion (Supplementary Fig. 5). These observations suggest that spontaneous IS110 mobilization occurs, if at all, were rare in the sampled population and that new insertions have not accumulated to full population occupancy.

We then reconstituted IS110 activity in a heterologous host. Non-replicating plasmids carrying either the circular mimic (RE-LE-*rec*) or the integrated mimic (LE-*rec*-RE) were introduced into *Streptomyces lividans* TK24, which is closely related to *S. coelicolor* M145 and lacks endogenous IS110 (Supplementary Fig. 2). The circular IS110 construct pSBR06 yielded approximately 1,500 exconjugants per 10^8^ spores, whereas the integrated mimic produced none, and deletion of either the bRNA or the recombinase abolished integration (Fig. 1g). To benchmark its activity, we compared pSBR06 with two established integration methods. pSBR06 yielded 22.3% as many exconjugants as pSET152, a widely used φC31 integrase*-attP* vector^28^, and a number comparable to that of a construct carrying a 4-kb homologous genomic fragment (Fig. 1g).

WGS of pooled TK24::pSBR06 exconjugants identified 19 insertion sites across the 8.3-Mb genome (Fig. 1h). Unweighted alignment of all insertion sites defined a minimal 9C target motif, CCCC|CCCCC (Fig. 1i). Two major loci each accounting for approximately 45% of insertion-supporting reads, are annotated as containing 14C and 17C, respectively, in the reference genome^29^, but actually exhibited intrinsic length heterogeneity, as observed for poly-C tracts in other bacteria^30–32^ (Supplementary Fig. 6). Two of the ten colonies tested were PCR-positive at both major insertion sites (Fig. 1j and Supplementary Fig. 6). Additionally, poly-C-associated boundaries were identified in related elements (Fig. 1k and Supplementary Fig. 7), pointing to a broader conservation of this targeting feature (Supplementary Discussion 1).

### Insights into IS110 bridge recombination

bRNA is the key for DNA recognition and bridge recombination^4^. For IS110, the LE-encoded ncRNA is GC-rich (71%), consistent with its host genome and higher than the 50% GC content of IS621 bRNA. Having identified the donor and target of IS110, we were able to generate a base-pairing matrix between RNA and DNA to find the conserved guide regions (Supplementary Fig. 8). Diagonal signals suggested the LTG (nt 47–51; CCCCC), RTG (nt 69–77; GGGGGGUGG), LDG (nt 114–121; AU<u>G</u>AGAGG, with G116 usually absent from other elements) and RDG (nt 177–185; CAUAACGUG) of IS110 bRNA. Secondary-structure prediction with masked guide regions recovered the TBL and DBL dual-loop architecture (Fig. 2a). TBL formation is supported by a strong stem with consecutive G-C base pairs, but the DBL stem appears less well-constrained. An additional stem-loop (nt 221−245) containing the ribosome-binding site is predicted, but is not conserved across other elements (Supplementary Fig. 9). To assess the contribution of individual structural features to insertion activity, we established an *in-trans* plasmid to enable bRNA mutagenesis and truncations while expressing the bRNA and recombinase from separate promoters (Fig. 2b and Supplementary Fig. 6). Terminal truncations all reduced activity, whereas adding a 3′ uridine increased activity 2.7-fold. Deleting the DBL internal stem-loop (nt 137−155) or bulge (nt 156−161), implicated in IS621 dimer-dimer tetramerization, nearly or completely abolished activity. Removing C36 from the TBL stem retained WT-level activity. Removing the IS110-specific G116 from the LDG increased activity 4.2-fold, possibly by extending contiguous LD-LDG pairing. DBL-stem stabilization was not uniformly beneficial but the C99U or A200G substitutions, each predicted to resolve the native C99/A200 mismatch, increased activity 5.6-fold and 4.4-fold, respectively, providing some support for the proposed local base pairing of the DBL stem.

**Fig. 2.**
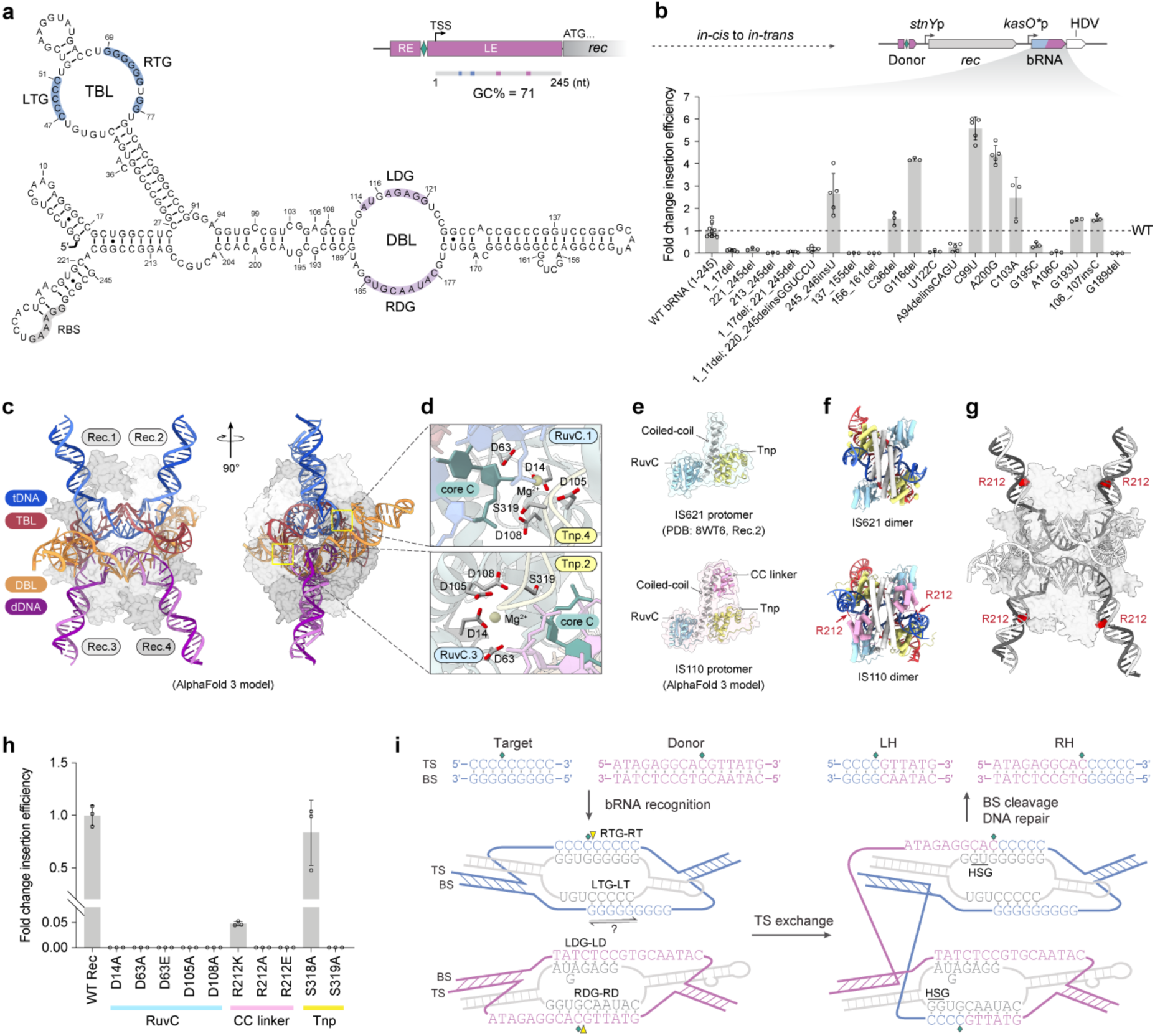
Characterization and modelling of IS110 bridge recombination. **a**, Predicted secondary structure of IS110 LE encoded bRNA. Nucleotides 1−245 are numbered from transcription start site (TSS) to the last nucleotide before the start codon of recombinase. Guide regions (LTG/RTG in TBL, LDG/RDG in DBL) were annotated according to a conserved base-pairing matrix (Supplementary Fig. 8), and were masked during structure prediction assuming their pairing with DNA. **b**, Effects of bRNA variants on insertion activity. In *in-trans* IS110 insertion plasmid, the donor was separated from IS110p, the recombinase and bRNA were expressed independently from *stnY*p and *kasO*p*, respectively, and an HDV ribozyme was added to define the bRNA 3′ end. Data are mean ± s.d. **c**, AlphaFold 3 predicted IS110 bridge recombination complex. **d**, Close-up view of the catalytic centre. The top strand (TS) core C nucleotide and catalytic residues are labelled. **e**, Comparison of IS621 and IS110 recombinase protomers. **f**, Top views of the IS621-TBL-tDNA and IS110-TBL-tDNA dimeric complexes. **g**, AlphaFold 3 model of the IS110 bridge recombination complex, with the four R212 residues projecting into the DNA minor groove highlighted in red. The DNA bottom strand (BS) are shown in black. **h**, Effects of recombinase mutations on insertion activity. Data are mean ± s.d. **i**, Schematic of IS110 bridge recombination process. The TBL and DBL recognize the genomic poly-C target and RE-LE donor junction, respectively. S319 (yellow triangle) forms covalent 5′-phosphoserine linkages with the target and donor TS immediately downstream of their respective core C nucleotides (green diamond), followed by TS exchange and handshake base pairing involving the symmetric GGUG motifs. Ligation generates a Holliday junction intermediate, then resolved by bottom-strand cleavage and DNA repair to yield the recombination products. LH, left half; RH, right half.

We next modelled the IS110 bridge recombination complex using AlphaFold 3^33^. The overall architecture resembled that of IS621^5^, with the TBL and DBL recognizing target and donor DNA, respectively (Fig. 2c). AlphaFold 3 positioned D14, D63, D105 and D108 of the RuvC domain and S319 of the Tnp domain at a composite active site (Fig. 2d and Supplementary Fig. 10). Alanine substitution of each RuvC aspartate or S319 reduced insertion activity below detection, whereas S318A at the adjacent position had no detectable effect, supporting the predicted active-site organization; D63E (matching the corresponding residue in the IS621 DEDD motif^5^) also abolished activity, supporting a functional requirement for the native DDDD motif in this system (Fig. 2h). Unlike IS621, IS110 has a longer linker connecting the two helices within the coiled-coil (CC) domain (Fig. 2e and Supplementary Fig. 11). Replacing the IS110 CC-linker (H165-G234, 70 aa) with the putative 5-aa IS621 linker (AREVQ) abolished detectable integration (Supplementary Fig. 12). Structural similarity searches suggested an HhH-like DNA-binding domain within this region (Supplementary Fig. 13 and 14). In the AlphaFold 3 model, the CC-linker is positioned distal to the catalytic centre. R212, a residue within this linker of each recombinase protomer, extends into the DNA minor groove and engages the substrates (Fig. 2f-g). The R212K mutant reduced insertion activity, whereas R212A and R212E variants showed no detectable integration (Fig. 2h), suggesting roles for both positive charge and arginine-specific side-chain properties. We thus speculate these contacts act as anchors to stabilize the U-shaped DNA substrates to facilitate recombination.

A remaining mechanistic ambiguity concerned whether cleavage occurs before or after the core C, as both scenarios generate identical junctions. To trace its fate, we replaced the donor core C with T, G or A (without concurrent substitution on bRNA). Only the C-to-T substitution was tolerated, the introduced T was retained in the right-half junction after insertion and was recovered in the regenerated donor, consistent with a model in which cleavage occurs after the core position (Supplementary Fig. 15). Together, these observations support a working model of IS110 bridge recombination (Fig. 2i).

### Base-pairing register plasticity in TBL reprogramming

Programmability is a major advantage of RNA-guided systems, but for IS110 it is obscured by uncertainty in the base-pairing register between the TBL and its poly-C target (Fig. 2i and Supplementary Fig. 16). Our initial design for TBL reprogramming followed the 9C alignment, with the LTG pairing region extended by three nucleotides in an attempt to increase specificity, yielding a proposed 12-bp recognition window (LT, −6 to +1; RT, −3 to +5) (Fig. 3a). We selected *whiE-ORFIII* as a phenotypic target^34^, as its disruption abolishes grey spore-pigment production and generates white colonies (Fig. 3b). PCR and amplicon sequencing confirmed the expected insertion junctions without indels in white colonies, supporting successful TBL reprogramming (Fig. 3c); however, only 5.3% of colonies were white (Fig. 3d). WGS revealed weak sequence constraints at the two leftmost LTG-paired positions, whereas the right-side N10 region (−4 to +5) matched the designed pairing scheme (Fig. 3e-g, top). To determine whether this was the only functional pairing register, we tested progressively shifted LTGs against the same target (Fig. 3a). The LT −7 to 0 design yielded 5.7% white colonies, whereas LT −8 to −1 increased this proportion to 18.8%. Further leftward shifts yielded no white colonies (Fig. 3d). WGS revealed a higher proportion of on-target insertions and an expanded recognition window consistent with the designed TBL-target pairing (−8 to +5, N14) (Fig. 3e-h). The insertion junction remained unchanged (between 0 and +1, with no indels) across different designs, revealing tolerance to shifts in the pairing register. The tunable recognition window also changed the targeting scope of IS110. N10 recognition favours broadly distributed insertions, with an average of 33 genomic matches per guide, some occurring hundreds of times (up to 1,069), and only 1,664 uniquely addressable sites. By contrast, N14 recognition provides 209,961 uniquely addressable sites across the TK24 genome (Fig. 3i).

**Fig. 3.**
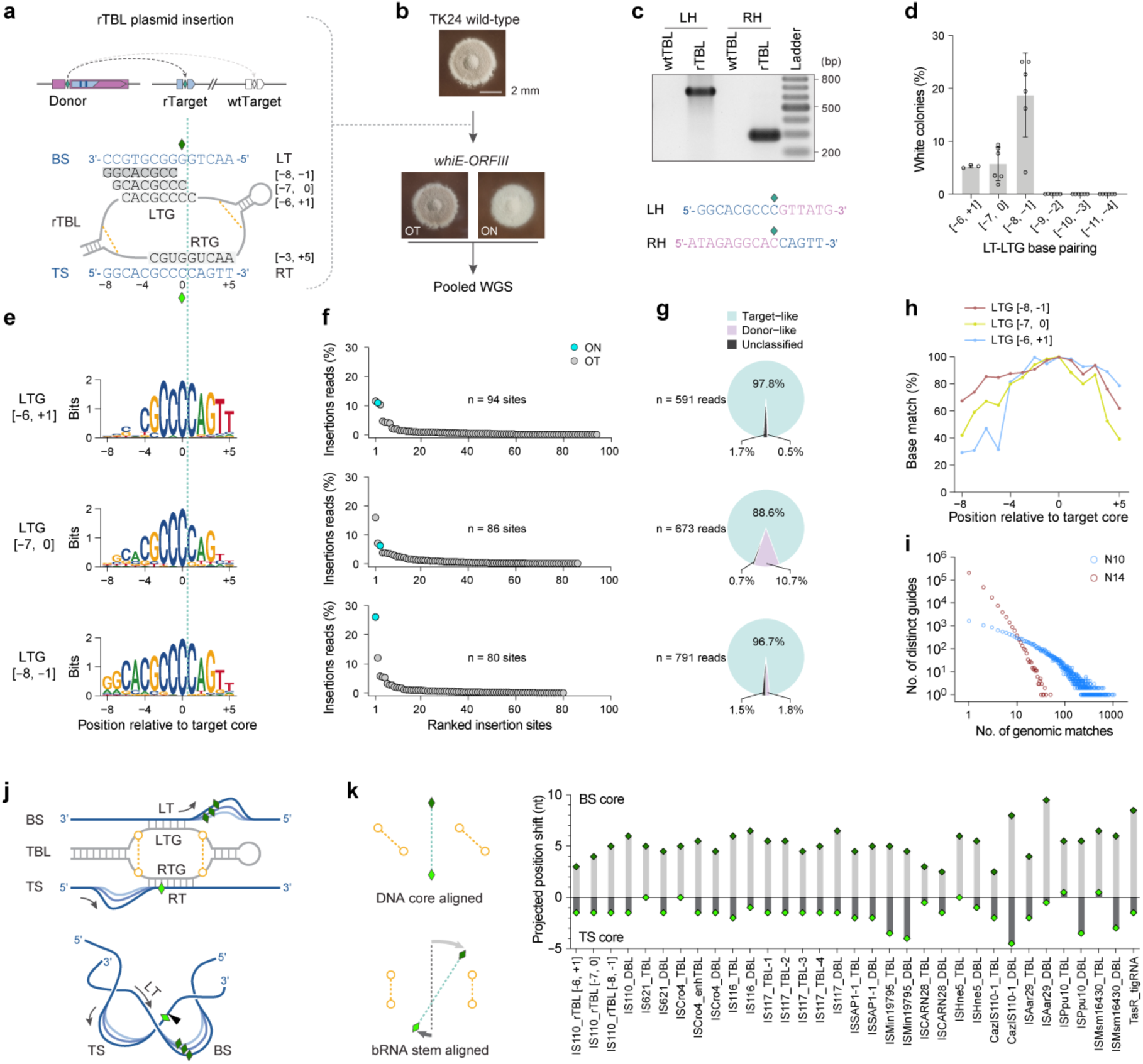
Tunable target recognition window through alternative base-pairing registers. **a**, Schematic of redirected genomic insertion with reprogrammed TBL (rTBL) plasmids. bRNA nucleotides 44-51 (LTG) were reprogrammed to recognize the target DNA bottom strand (BS), and nucleotides 69-77 (RTG) were reprogrammed to recognize the target DNA top strand (TS), with insertion occurring between positions 0 and +1. **b**, Inactivation of *whiE-ORFIII* in TK24 results in white colonies, providing a phenotypic readout of targeted insertion. OT, off-target; ON, on-target. **c**, Insertion junctions detected by PCR followed by amplicon sequencing. LH, left half; RH, right half. **d**, Proportion of white colonies obtained with different LT-LTG base pairing designs. **e**, Enriched sequence logos of insertion sites identified by WGS of pooled TK24 exconjugants carrying rTBL plasmids, weighted by read count. **f**, Genome-wide insertion profiles of rTBL plasmids. **g**, Classification of insertion-supporting reads by similarity to the intended target or donor sequence (Levenshtein distance ≤ 5; otherwise unclassified). **h**, Percentage of matching bases at each position relative to the intended target sequence. For e-h, data from WGS at 250× coverage; two biological replicates combined for plotting. **i**, Distribution of distinct guides grouped by the number of perfectly matched genomic sites in the TK24 genome, based on N10 and N14 k-mer searches. **j**, Proposed model explaining flexible base-pairing registers. Base-pairing with the structurally constrained bRNA may induce local DNA strand displacement, extruding a single-stranded 3′ overhang of suitable length for strand exchange. Loop nucleotides adjacent to stem are highlighted in yellow. **k**, Variation in projected DNA core positions between the TBL and DBL and across IS110 elements. DNA core position shift are defined as the change in the projected TS and BS core positions on a common reference plane between DNA core alignment (green dash) and bRNA stem alignment (black dash).

To rationalize this tolerance, we considered the strand-exchange model of IS621^5^ and the non-complementary DNA strand observed in the TIGR-Tas complex^35^ (Supplementary Fig. 17). With a relatively rigid bRNA scaffold constrained by its stems and the Tnp wedge, different pairing registers may induce varying degrees of DNA displacement and be tolerated as long as the resulting top strand 3′ overhang after cleavage remains within a permissible length range to reach the opposing DNA substrates (Fig. 3j). Observations across other IS110 elements revealed differences in projected DNA core positions between the TBL and DBL, as well as among different elements (Fig. 3k). A one-nucleotide leftward shift of the LTG was also tolerated in IS621-mediated GFP inversion in *E. coli* (Supplementary Fig. 18), supporting pairing register plasticity could extend to other IS110 elements. Together, these results demonstrate successful TBL reprogramming and identify the pairing register as an independent design parameter for tuning target recognition (Supplementary Discussion 2).

### IS110 enables BGC delivery and insertion-site exploration

Actinobacteria are prolific producers of secondary metabolites and important hosts for heterologous biosynthesis of complex natural products^19–22,36^. We evaluated the potential of IS110 as a chromosomal integration platform for this group. With respect to genetic stability and host portability, no loss of the integrated plasmid was detected during serial passage of TK24::pSBR06 for one month without antibiotic selection (Supplementary Fig. 19); beyond this model strain, pSBR06 also generated exconjugants in five biotechnologically important *Streptomyces* and *Saccharopolyspora* strains (Supplementary Fig. 20), addressing two basic requirements for practical use.

We then cloned an 11.5-kb RK-682 PKS BGC^37^ as cargo into pSBR06 and introduced the resulting construct into TK24 (Fig. 4a). All examined recombinants carried the chromosomally integrated BGC (Supplementary Fig. 21). LC-HRMS detected RK-682 in the insertion strains (Fig. 4b), with production from the nominal 14C and 17C site insertion strains reaching 45.5% and 69.6%, respectively, of the level obtained with the *attB* control (Fig. 4c), consistent with our previous observation that heterologous gene expression varies across chromosomal loci and is associated with local chromosome organization^38^. Thus, IS110 supports chromosomal delivery and functional expression of a multigene biosynthetic pathway.

**Fig. 4.**
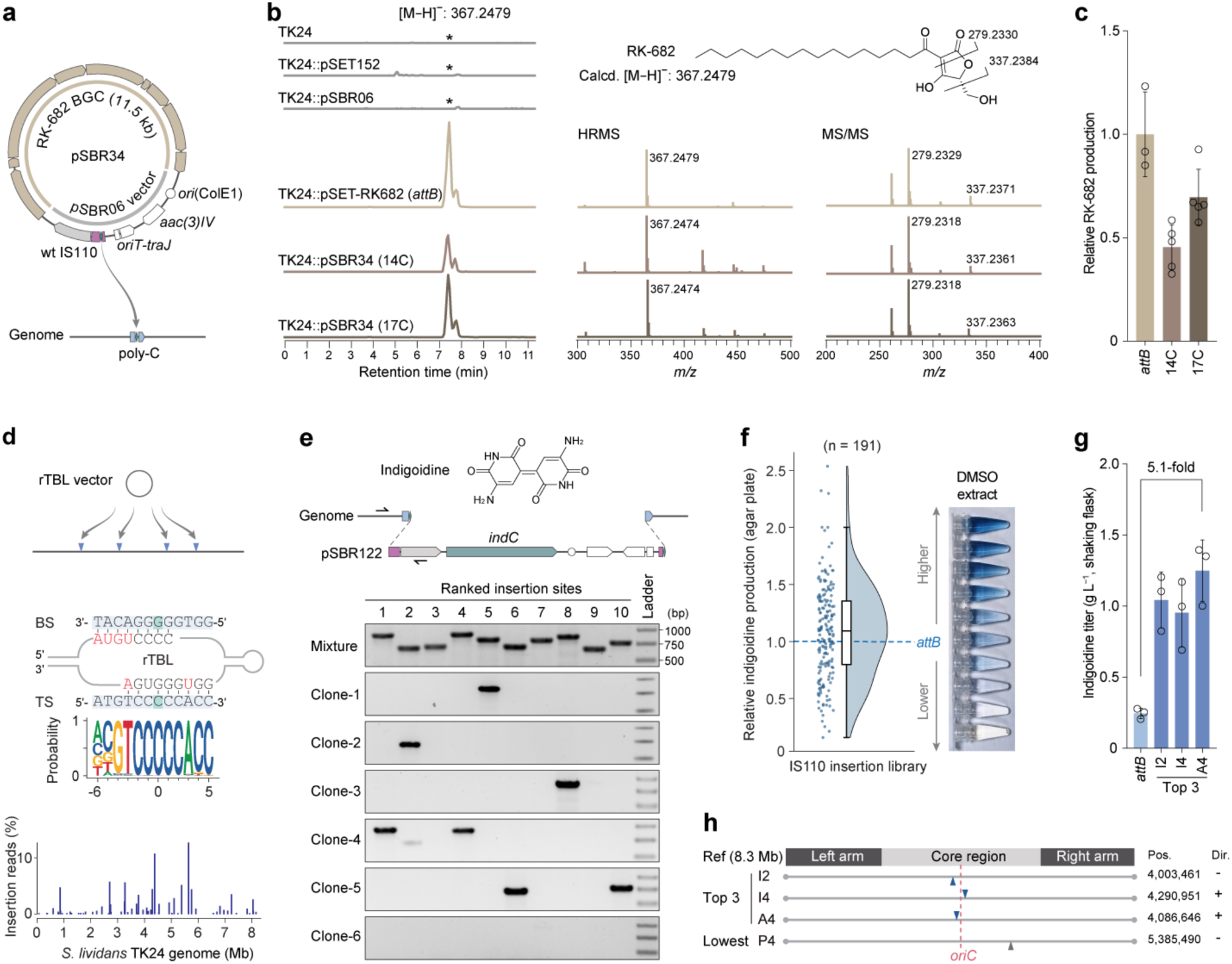
IS110-mediated heterologous expression of natural product. **a**, Delivery of the RK-682 PKS BGC to poly-C targets in the *S. lividans* TK24 genome with the wild-type IS110 vector. **b**, LC-HRMS analysis of RK-682 production. RK-682 was detected as the [M−H]^−^ ion at *m/z* 367.2479, with MS/MS fragment ions at *m/z* 337.2334 and 279.2330. Positive control: pSET-RK682 (φC31 *attB* site integration); negative control: pSBR06 and pSET152. Asterisk indicates undetected. **c**, Relative RK-682 production. Data are shown as mean ± s.d. **d**, Scattered chromosomal integration enabled by TBL reprogramming. Mutated TBL nucleotides shown in red. The positional probability matrix (PPM) shows WGS-defined target sequences, with insertion between positions 0 and +1. The lower track shows the insertion profile across the TK24 genome. **e**, Delivery of the *indC* NRPS gene using the reprogrammed TBL vector and PCR genotyping of insertion sites. Primer pairs targeted the ten highest-ranked loci, which together accounted for 60.8% of insertion-supporting reads. All ten loci were detected in pooled genomic DNA, whereas individual colonies carried insertions at one, two or none of these loci. **f**, Rapid screening of indigoidine production in 191 independently isolated integrants using an agar-plug assay. Production was normalized to that of the φC31 *attB* integration control. **g**, Shake-flask validation of the three highest-producing isolates identified in the primary screen (strain No. I2, I4, A4). Indigoidine titres were quantified using an authentic indigoidine standard. Data are mean ± s.d. **h**, WGS revealed genomic integration sites of pSBR122 in the three highest-producing isolates and the lowest-producing isolate (strain No. P4). *oriC*, origin of chromosome replication.

The optimal insertion target is difficult to predict, when disruption of endogenous genes and dosage effects are also taken into consideration. We asked whether IS110 could be exploited to diversify integration configurations and identify superior producers from the library. To pursue this, we reprogrammed TBL to recognize a 10-nt repeated target and confirmed the scattered integration profile by WGS (Fig. 4d). A 3.8-kb *indC* gene, encoding a single-module NRPS that produces indigoidine, a blue biopigment with emerging industrial applications^39^, was then used as cargo to enable phenotypic screening. Targeted PCR confirmed that integration remained distributed across different loci after cargo addition (Fig. 4e). Among 191 independently isolated integrants, indigoidine production varied substantially on agar plates (Fig. 4f). The three highest-producing isolates were further validated by shake-flask fermentation, and produced 3.9- to 5.1-fold more indigoidine than the φC31 *attB* control, reaching up to 1.25 g L^−1^ without any additional antibiotic supplementation (Fig. 4g and Supplementary Fig. 22). WGS revealed improved production was associated with single-copy integrations at different loci near the origin of chromosome replication (*oriC*) (Fig. 4h). The disrupted operons also provided a candidate set for investigating potential influences on biosynthetic production (Supplementary Fig. 23). Overall, rather than relying on fixed attachment sites, IS110 enables active exploration of genomic insertion sites for enhanced production.

### Revisiting founding IS110 in the evolutionary landscape of its family

Characterization of founding IS110 reveals molecular features distinct from those of IS621, the archetypal bridge recombination system. These differences raise questions about where founding IS110 fits within the family and how representative it is. We reassessed the molecular diversity and evolutionary relationships of IS110 recombinases (Fig. 5a). Family-wide sequence and structural comparisons reveal that architectural variation is concentrated in the middle region, particularly the CC-linker, whereas the N-terminal RuvC-like and C-terminal Tnp-associated domains are relatively conserved (Fig. 5b and Supplementary Figs. 24–25, 29– 30).Given the limited sequence conservation of the coiled-coil region, we defined the middle region as the intervening sequence between these two conserved regions, encompassing the coiled-coil region and its flanking linkers. Notably, middle-region length (MRL) exhibited a multimodal distribution, providing an operational basis for defining five length groups (LenG1–LenG5; Fig. 5c and Supplementary Fig. 24).

**Fig. 5.**
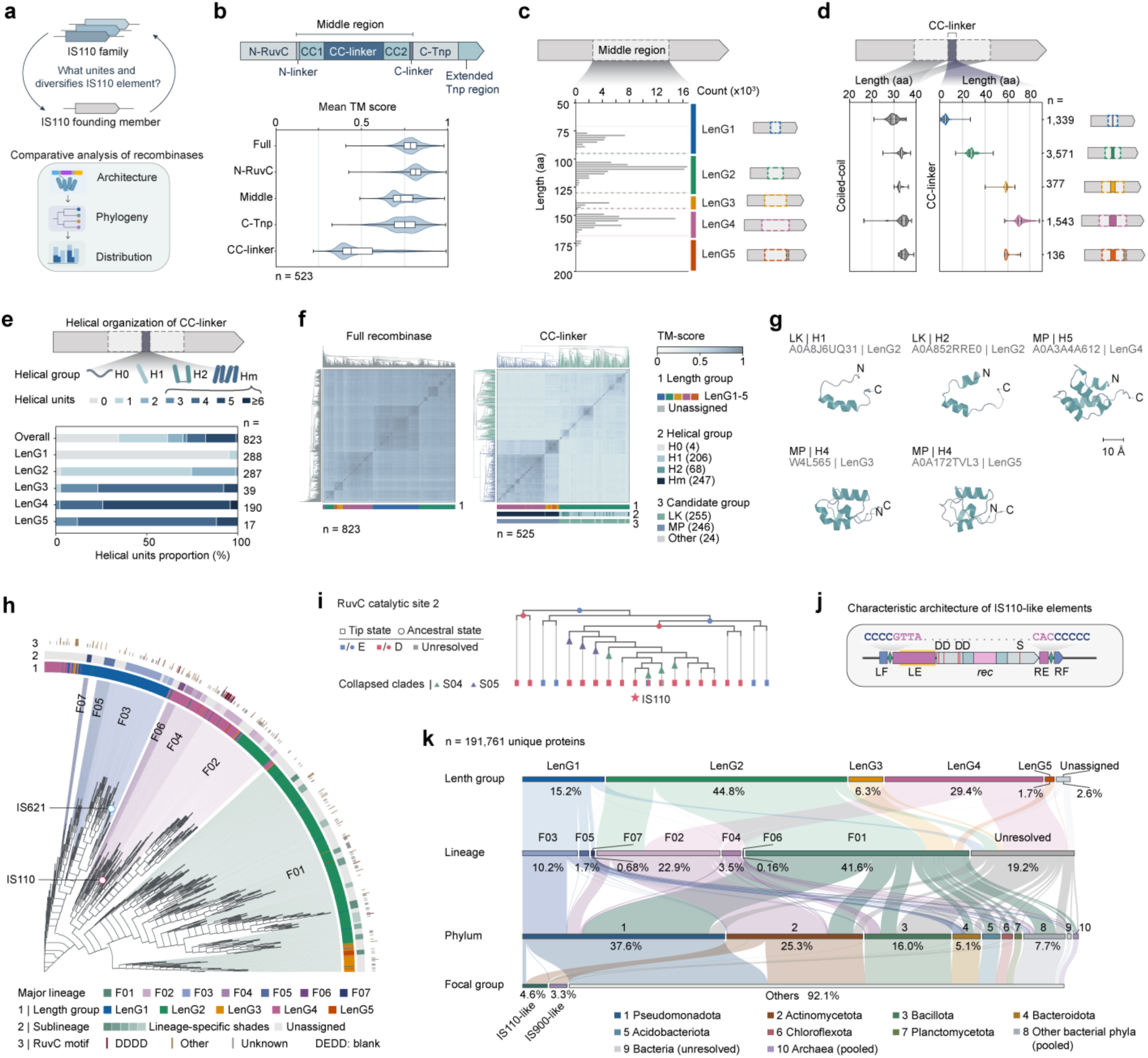
Architectural diversification and evolutionary relationships of IS110 recombinases. a, Conceptual framework for revisiting the founding member in the context of IS110 family diversity. **b,** Schematic architecture of IS110 recombinases and distributions of mean pairwise TM-scores for full-length recombinases and individual structural regions across 523 matched members. **c,** Multimodal distribution of middle-region lengths and definition of five length groups (LenG1–LenG5). **d,** Length distributions of coiled-coil helices and CC-linkers across the five length groups, with representative architectural schematics. **e,** Distribution of CC-linker helical units across all 823 members and individual length groups. Helical units were defined as contiguous DSSP H/G/I segments of at least four residues; H0, H1, H2 and Hm denote zero, one, two and three or more units, respectively. **f,** Pairwise structural similarity matrices and UPGMA dendrograms of full recombinases (n = 823) and CC-linkers (n = 525), annotated by length group, helical organization and candidate structural group, as applicable. **g,** Representative CC-linker structures illustrating variation in helical organization across length and candidate structural groups. Scale bars, 10 Å. **h,** Maximum-likelihood phylogeny of 1,079 representative IS110 recombinases, with shaded sectors indicating major lineages (F01–F07) and annotation tracks indicating length group, sublineage and RuvC catalytic motif. **i,** Ancestral-state reconstruction of the second residue of the RuvC catalytic tetrad. **j,** Schematic representation of characteristic sequence and architectural features of IS110-like elements. **k,** Alluvial diagram showing relationships among length groups, phylogenetic lineages, host phyla and focal element groups. Flow widths represent relative member abundance.

CC-linker length variation accounted for much of the MRL diversity, whereas the length difference between LenG3 and LenG5 was largely attributable to an additional segment in the C-linker of LenG5 members (Fig. 5d and Supplementary Figs. 25–28). Beyond length variation, the CC-linker exhibited diverse helical organizations across length groups (Fig. 5e). The generally higher structural similarity within length groups further supports MRL as an informative descriptor of recombinase architecture (Supplementary Figs. 29–30). Clustering of structured CC-linkers further identified two broad organizational patterns: relatively simple linker configurations (LK) and multi-helical packing arrangements (MP), differentially distributed across length groups (Fig. 5f,g and Supplementary Fig. 31). Despite their different MRLs, LenG3 and LenG5 frequently exhibited similar four-unit (H4) organizations, whereas LenG4 predominantly exhibited five-unit (H5) organizations with distinct packing configurations. Structural diversification also extended to the C-terminal region, where LenG3 and LenG5 frequently exhibited longer, predominantly helical extensions (Supplementary Fig. 32).

To place founding IS110 within the evolutionary diversity of the family, we reconstructed a family-wide maximum-likelihood phylogeny, delineating seven major lineages (F01–F07; Fig. 5h and Supplementary Fig. 33). Notably, members of individual length groups exhibited significant phylogenetic clustering without forming exclusive monophyletic groups. This association persisted in phylogenies reconstructed without the middle region, indicating that MRL represents a phylogenetically informative, but not lineage-defining, architectural trait (Supplementary Fig. 34).

Founding IS110 was located within the LenG4-enriched lineage F02, among a group of recombinases sharing the DDDD catalytic motif. Ancestral-state reconstruction supported inferred glutamate-to-aspartate substitutions at the second catalytic position, consistent with DEDD-to-DDDD transitions (Fig. 5i and Supplementary Figs. 35–36). Notably, related DDDD-bearing recombinases formed distinct sublineages, including F02-S04, represented by founding IS110 and its poly-C-associated homologues (Fig. 5j), and the neighbouring F02-S05, containing IS900 and IS116, whose reported target-site preferences differ from those of founding IS110. Thus, recombinases sharing the DDDD catalytic configuration exhibit distinct evolutionary and target-recognition characteristics. Family-wide analysis revealed that the IS110-like and IS900-like groups accounted for 4.60% and 3.29% of the surveyed recombinases, respectively, with both groups predominantly associated with Actinomycetota (Fig. 5k and Supplementary Fig. 37).

Together, these analyses reveal substantial variation in middle-region architecture across IS110 recombinases and place founding IS110 within an evolutionarily differentiated lineage of DDDD-bearing lineage. MRL provides a descriptor of recombinase architectural diversity, with implications for classification and evolutionary studies, while CC-linker diversification merits further investigation in the context of structure–function relationships and recombinase engineering. The predominance of IS110-like recombinases in Actinomycetota, together with the demonstrated activity of founding IS110 across actinomycete hosts, highlights their potential as a resource for actinobacterial genome engineering and broader biotechnological applications.

### Potential links between IS110 and TIGR-Tas

IS110 has been proposed to be evolutionarily related to TIGR-Tas^35^ based on their structural similarity (Supplementary Fig. 17), but experimental support remains lacking. An intriguing observation is that a *Streptomyces* multicopy plasmid carrying the IS110 RE-LE-*rec* region with mutations in RuvC (D14A) and Tnp (S318A, S319A), originally constructed to profile bRNA transcription, was genetically unstable in TK24 (Supplementary Fig. 3). Among 31 recovered exconjugants, 14 (45.2%) carried mutations, including point mutations in the −10 or −35 promoter elements (6/31) and deletions of approximately 80 to 300 bp around the donor region (8/31). This genetic instability recapitulates the escape mutation phenotype observed in TIGR-Tas plasmid maintenance assays^35^, suggesting a possible functional transition.

A more striking connection emerged from IS117, historically the second reported member of the IS110 family and also identified in *S. coelicolor*^40^. All previously described bridge recombination systems contain two DNA-binding loops, unlike the spacer array of TIGR-Tas. But under careful dissection to the notably longer LE of IS117 (562 bp within the 2,527 bp element), we propose that it may contain five DNA-binding loops (Supplementary Fig. 38). This multi-loop arrangement provides a simple explanation for the long-standing puzzle that how a single IS can recognize divergent targets as observed in the 1990s^41–43^, and narrows the architectural gap between bRNA and tigRNA.

It will be interesting to determine whether other IS110 systems can be engineered to acquire TIGR-Tas-like activities for DNA cleavage^35^ or gene regulation^44^, or vice versa, thereby expanding the current dual-loop concept of bRNA into an array. From a resource perspective, nonredundant IS110 recombinases are 15-fold more abundant than Tas proteins in nature (Supplementary Fig. 39), offering a substantially larger repertoire for engineering.

## Discussion

Here we show that IS110, the founding member of the family that gave rise to bridge RNA-guided recombination, undergoes poly-C-targeted transposition and can be reprogrammed for genome engineering in actinomycetes. The hypermutable nature of its poly-C targets has long complicated IS boundary assignment and obscured bRNA-target pairing configurations. By resolving these ambiguities and defining the native DNA substrates, our study connects the natural biology of IS110 to the molecular mechanisms and engineering potential of bridge recombination.

IS110 expands our understanding of the molecular diversity of bridge recombination. Its functional GC-rich bRNA provides a naturally occurring scaffold for future bRNA engineering, while the distinct DDDD motif and extended CC-linker suggest variations in catalytic centre and DNA-binding organization relative to IS621. Its single-cytosine core may also impose fewer sequence constraints than the canonical CT core, although the consequences for substrate compatibility remain to be determined. Importantly, the ambiguity of poly-C recognition led us to recognize that bRNA-target pairing registers are not fixed. Their adjustment can change targeting window, establishing pairing register as an additional consideration in bRNA design.

As a technological advancement, IS110 enables programmable control over the genomic integration landscape through bRNA-guided target recognition. Our demonstration of BGC delivery and insertion-site diversification establishes a foundation for this approach in actinomycetes, where heterologous expression is important to natural product discovery and pathway engineering^36,45,46^. This approach is conceptually orthogonal to universal methods, such as chassis, promoter, codon and ribosome-binding site optimization. Future pooled bRNA libraries could expand genomic coverage, and as knowledge of favourable loci accumulates, targeted reintegration may ultimately enable a single IS110 platform to support both forward genetic discovery and rational strain design. Achieving this would require greater control over targeting specificity, for which our demonstration of tunable recognition windows provides an engineering entry.

Beyond individual recombination systems, the diversity of IS110-family proteins remain incompletely captured by current classifications. Variation in recombinase central-region architecture provides an additional basis for distinguishing related systems, while the multiple DNA-binding loops of IS117 suggest that canonical dual-loop bRNA is not an intrinsic architectural limit. In summary, these findings revisit the founding member of the IS110 family, help resolve a longstanding gap in its characterization and broaden the framework for understanding and engineering bridge recombination.

## Methods

### Nomenclature

We use IS110 superfamily as an operational term for the broader group of homologous recombinases containing an N-terminal RuvC-like domain, a coiled-coil-containing middle region and a C-terminal Tnp-associated domain. IS110-type and IS1111-type denote historically annotated insertion-sequence groups; assignment to these groups was not inferred from middle-region length alone. The founding *S. coelicolor* A3(2) IS110 element is referred to as founding IS110 or *S. coelicolor* IS110 to distinguish it from the superfamily. Throughout this study, IS110 refers to the element itself unless otherwise specified. Recombinase and transposase refer to the encoded protein, whereas insertion sequence and transposon refer to the mobile DNA element. The labels LenG1–LenG5 denote operational middle-region length groups, not formal taxa or phylogenetic clades.

### Detection of IS110 mini-circle

The *S. coelicolor* A3(2) strain M145 used in this study was obtained from the John Innes Centre and derived from the same stock used for the original genome sequencing in 2002^27^. Genomic DNA was extracted by ethanol precipitation method following the standard protocol^47^. The RE-LE junction of the circular IS110 intermediate was detected by PCR using a divergent primer pair. PCR products were purified and subjected to Sanger sequencing. The abundance of the IS110 mini-circle was quantified by SYBR green-based qPCR on LightCycler 96 (Roche). qPCR program: 95 °C 2 min, (98 °C 10 s, 58 °C 15 s, 72 °C 20 s)×40 cycles. DNA copy number was calculated using the 2^-ΔCt^ method relative to *SCO3671*, a single-copy gene located near *oriC*. Primers are listed in Supplementary Table 1.

### Plasmid cloning

*E. coli* DH10B was used as host for plasmid cloning. Antibiotics (apramycin 25 μg ml-1, ampicillin 100 μg ml^−1^) were added when required. Plasmids were generally constructed by PCR to introduce overlaps between insertion fragments and vectors, followed by Gibson assembly to make the final constructs. All *Streptomyces* non-replicating plasmids used in this study started from pSBR05, which used the pSET152 backbone (*ori*(ColE1), *acc3(IV)*, *traJ*, *oriT*, φC31 *attP-int*)^28^, while replacing the φC31 *attP-int* region with tandem terminators (ECK120010818 and ECK120033736). IS110 elements to be tested were then inserted to pSBR05 downstream of the tandem terminators for further experiments. For example, the integrated IS110 mimic plasmid pSBR21 was constructed by directly PCR amplify the IS110 LE-*rec*-RE fragments from M145 genomic DNA and inserted into pSBR05; the circularized IS110 mimic plasmid pSBR06 (RE-LE-*rec*) was constructed by PCR amplify the RE fragment and the LE-*rec* fragment separately, then inserted into pSBR05. Point mutations on recombinase protein or bRNA reprogramming were introduced to pSBR06. For *in-trans* IS110 vector, the donor, *stnY*p-recombinase, *kasO*p*-bRNA-HDV were cloned into pSBR05 to generate pSBR44b. bRNA truncations and scaffold modifications were introduced to pSBR44b by Gibson assembly in the same way. Before testing, all constructs were validated by Sanger sequencing or whole plasmid sequencing on a nanopore-based sequencer (G-seq1M, Geneus Technology) performed by Tsingke Biotech. Plasmids used in this study are described in Supplementary Table 1.

### Conjugal transfer

Plasmids were introduced into *Streptomyces* and *Saccharopolyspora* strains by intergeneric conjugation from the methylation-deficient *E. coli* strain ET12567/pUZ8002^48^ following the standard protocol^47^. *E. coli* strains were inoculated into 2×TY medium containing appropriate antibiotics (apramycin 50 μg ml^−1^, chloramphenicol 25 μg ml^−1^, kanamycin 50 μg ml^−1^) and grown at 37 °C and 220 rpm overnight. Cultures were diluted 1:100 into fresh 2×TY containing antibiotics at half concentration and grown for 3−4 h until OD_600_ = 0.4−0.6. Cells were collected by centrifugation, washed twice with antibiotic-free 2×TY and concentrated to 1/10 vol. For sporulating strains, spores of *S. lividans* TK24 and *Streptomyces albidoflavus* J1074 were harvested from SFM agar plates, whereas those of *Streptomyces hygroscopicus* subsp. *jinggangensis* 5008 and *Streptomyces avermitilis* MA-4680 were harvested from ISP4 agar plates. Spores were stored in 20% (v/v) glycerol at −20 °C. For each conjugation, 10^8^ spores were heat-shocked at 50 °C for 10 min, cooled to room temperature, and pre-germinated in 2×TY at 37 °C for 1 h. For *Saccharopolyspora erythraea* and *Saccharopolyspora spinosa*, young mycelia were collected from TSBY liquid culture after grown at 28 °C and 220 rpm for 36 h, washed twice and resuspended in fresh medium. Equal volumes of concentrated *E. coli* and recipient spores or mycelia, typically 100 µl each, were mixed gently and spread onto SFM plate containing 30 mM MgCl_2_ for *S. lividans* TK24 and *S. albidoflavus* J1074, or onto ISP4 agar plates without additional MgCl_2_ supplementation for *S. hygroscopicus* subsp. *jinggangensis* 5008, *S. avermitilis* MA-4680, *S. erythraea* and *S. spinosa*. Plates were incubated at 28 °C for 12 h and then overlaid with 1 ml sterile water containing 50 µg ml^−1^ apramycin and 30 µg ml^−1^ nalidixic acid. After air-drying under a laminar hood, plates were returned to 28 °C. Exconjugants were counted after 7 days of growth. Chromosomal integration efficiency for non-replicating plasmids was calculated from the number of exconjugants generated using the same number of input spores.

### RNA sequencing and analysis

To profile bRNA transcription, the IS110 RE-LE region was cloned into a *Streptomyces* multicopy vector (*ori*(ColE1), *acc3(IV)*, *tsr*, *oriT*, pSG5 replicon), and was sandwiched between tandem terminators (ECK120010818 and ECK120033736) upstream and fd terminator downstream, plasmid named for pSBR192. The resulting TK24::pSBR192 strain was grown on YMS agar at 28 °C for 5 days. Mycelia were scraped directly from the agar surface using a glass coverslip and washed twice with cold PBS. Total RNA was extracted with TRIzol. Strand-specific RNA sequencing was performed by Sangon Biotech. Ribosomal RNA was depleted before construction of a dUTP-based strand-specific library, followed by paired-end 150 bp sequencing on a DNBSEQ-T7 platform. Adapters and low-quality reads were removed using BBDuk^49^. Clean reads were aligned to the plasmid reference using HISAT2^50^ with --no-spliced-alignment --rna-strandness RF --dta. Alignments were sorted and indexed using SAMtools^51^.

### Promoter activity assays

Promoter activity assays in *Streptomyces* were performed following the previously described method^52^, the original pSET152-*stnY*p-*indC* reporter plasmid was a gift from Prof. Shuangjun Lin. IS110p and other tested promoters were cloned to replace *stnY*p. The resulting constructs were integrated as single copies into the genomes of *S. lividans* strain TK24 or K4-114. Promoter activity was assessed by relative indigoidine production and normalized to that of *ermE*p1*. For promoter activity assays in *E. coli*, *mCherry* replaced *indC* as the reporter gene. Plasmids were transformed into *E. coli*. Overnight growth cultures were transferred to a 96-well plate at 100 µl per well, then relative mCherry fluorescence units (RFU) and optical density at 600 nm (OD_600_) were measured using a microplate reader (Varioskan LUX, Thermo Fisher Scientific). Promoter activity was calculated as RFU/OD_600_. Each culture was subsequently spotted onto an LB agar plate, cultured overnight and imaged from above (ChampChemi, Sagecreation).

### Analysis of spontaneous IS110 mobilization

The four endogenous IS110 copies in the M145 genome were examined by PCR using locus-specific primers (Supplementary Table 1) to detect occupied and predicted empty sites. PCR products were analysed by agarose gel electrophoresis. Genomic DNA from M145 was subjected to Oxford Nanopore long-read sequencing at 120× coverage. Additional IS110 insertion sites were identified using a modified version of the nanoporepipeline from BridgeRNA2024^4^. The pipeline identifies reads spanning junctions between a specified sequence, either plasmid DNA or IS110, and the host genome, and reports the corresponding insertion coordinates and target sequences. The CT-core requirement of the original pipeline, which was designed for IS621, was modified to accommodate the single-C core of IS110. The 20-nt IS110 end sequences used for junction detection were 5′-GTTATGTTTTCCGCGGTCCT-3′ (LE) and 5′-GACGAAGGACATAGAGGCAC-3′ (RE). Reads supporting either the left or right insertion junction were counted without a minimum read count or insertion frequency threshold. For M145 analysis, an IS110-free reference genome was generated by manually removing the four annotated IS110 copies and used for insertion-site mapping.

### Genome-wide mapping of IS110 plasmid insertion sites

Genomic DNA was extracted from pooled TK24 exconjugants carrying the non-replicating IS110 plasmid pSBR06 or its rTBL variants. Each biological replicate contained more than 300 exconjugants, with two biological replicates per condition. Genomic DNA was subjected to Oxford Nanopore long-read sequencing and down sampled to 480× coverage for pSBR06 and 250× coverage for rTBL plasmids before analysis. Insertion sites were identified using the modified pipeline described above, with the TK24 reference genome (NZ_CP009124.1). Reads supporting each insertion site were counted to determine its relative insertion frequency. Poly-C tract lengths were examined using the pSBR06 nanopore sequencing data. Reads mapped to the five highest-ranked insertion sites were classified as occupied or unoccupied according to the presence or absence of integrated plasmid sequences. The number of consecutive cytosines at each site was determined from individual reads. Chromosomal insertion sites were further verified by PCR using genomic and plasmid-specific primers (Supplementary Table 1), followed by Sanger sequencing or nanopore amplicon sequencing.

### Collection and curation of *S. coelicolor* IS110-related recombinases sequences

IS110-related protein records were retrieved from the NCBI Protein database^53^ on 22 September 2026 using the query IS110[All Fields] AND (bacteria[filter] OR archaea[filter]), yielding 517,813 records. The dataset was supplemented with 351 reference sequences retrieved from the ISfinder database^18^ on 25 March 2026. ISfinder coding sequences with putative frameshifts or incorrect start or stop annotations were reviewed; corrected or closely related substitutes were used where justified. The combined dataset was clustered at 100% amino-acid identity using CD-HIT^54^ to obtain 232,587 nonredundant sequences (nr100). Hereafter, nrX denotes a nonredundant protein sequence set clustered at X% amino acid sequence identity. An additional 90%-identity collection was generated with MMseqs2 easy-cluster (--min-seq-id 0.9 -c 0.8). The September 2026 dataset underpinned protein-length, structural and taxonomic analyses; selected locus, motif and bridge-RNA analyses used a separately retrieved March 2026 collection. Dataset-specific retrieval dates and accession mappings were retained to distinguish these releases.

### Phylogenetic analysis of *S. coelicolor* IS110-related recombinases

The *S. coelicolor* IS110 recombinase was used as a query to search the nr100 protein dataset using BLASTP^55^ (E-value ≤ 1 × 10^-5^; -max_target_seqs 1000000). Hits with ≥ 30% amino acid sequence identity and ≥ 80% alignment coverage of both the query and subject sequences were retained (n = 36,979). These sequences were clustered using MMseqs2^56^ at 50% sequence identity and 80% coverage, yielding 17,597 representatives for initial phylogenetic analysis. Representative sequences were aligned using MAFFT^57^, and the alignments were trimmed using trimAl^58^ with the -gappyout option. Maximum-likelihood (ML) phylogenetic inference was performed using IQ-TREE 3^59^, with the best-fit substitution model selected by ModelFinder^60^. Branch support was assessed using 1,000 ultrafast bootstrap replicates^61^ and 1,000 SH-like approximate likelihood-ratio test (SH-aLRT) replicates^62^ (-m MFP -bb 1000 -alrt 1000 -nt AUTO). The DDDD-associated clade and its sister clade were selected as a focal lineage for further analysis. All corresponding nr100 proteins represented by these clades were retrieved and reclustered at 70% sequence identity and 80% coverage using MMseqs2^56^. A second full-length ML phylogeny was reconstructed using the same inference framework. ISfinder reference proteins were mapped to the resulting phylogeny using BLASTP^55^to annotate three principal phylogenetic groups. Catalytic tetrads were assigned by comparison with conserved catalytic residues in homologous RuvC domains, distinguishing complete DEDD and DDDD motifs from incomplete or unresolved assignments. These full-length phylogenies were used to characterize lineage membership and extant motif distributions, rather than to infer ancestral catalytic states.

### Analysis of insertion boundaries of *S. coelicolor* IS110-related elements

The candidate IS110 transposase orthologue dataset comprised 2,095 protein sequences at the nr95 level. The corresponding genomic loci were identified, and sequences encompassing each IS110 CDS, together with up to 400 bp upstream and 200 bp downstream, were extracted. Loci were retained if at least 200 nt of the upstream flank and 20 nt of the downstream flank were available. The extended genomic sequences were aligned using MAFFT^57^ (--auto). IS110 boundaries were identified from conserved poly-C-associated sequence motifs following the consensus CCCC|NNN…NNNCAC|CCCC, with the flanking CCCC motifs located immediately outside the inferred IS boundaries. The corresponding LE and RE regions were identified. Target DNA sequences were constructed by joining the left and right genomic flanks, whereas donor DNA sequences were constructed by joining the right and left element ends, using 25 nt from each component region. Candidate elements with fewer than 10 nt of usable sequence in either flanking region were excluded. Merged flanking nucleotide sequences were dereplicated using CD-HIT-EST (-c 1.0 -n 10 -G 1 -s 1.0 -aL 1.0 -aS 1.0 -r 0 -d 0 -T 8 -M 0). Following boundary identification, sequence filtering and removal of duplicate nucleotide sequences, the final dataset comprised 2,308 nonredundant element-flank sequences corresponding to 1,563 distinct transposase amino acid sequences. Alignment columns with at least 50% sequence coverage were retained, and integrated sequence logos were generated using ggseqlogo^63^.

### Identification and comparative analysis of candidate bridge RNAs

Using the *S. coelicolor* IS110 sequence as a reference, putative promoters were identified based on conserved −35 and −10 elements. The region extending from the inferred transcription start site (TSS; +1) to the nucleotide immediately preceding the CDS was extracted as the candidate noncoding RNA (ncRNA) region. Candidate ncRNA sequences shorter than 170 nt were excluded. The retained ncRNAs were clustered at 90% nucleotide sequence identity using CD-HIT-EST, with the corresponding tDNA and dDNA sequences retained for each representative. Representative ncRNAs were aligned together with the 245-nt *S. coelicolor* IS110 bRNA reference using MAFFT E-INS-i (--genafpair --maxiterate 1000).

### Base-pairing matrix of bridge RNA and DNA

Covariation analysis across large and phylogenetically diverse datasets revealed the dual-loop recognition pattern of bRNAs the first-time^4^, but has limited resolving power for individual or closely related systems. We therefore developed a comparative complementarity-scoring method to identify conserved guide regions. A total of 743 representative bRNA-tDNA-dDNA sets were included in the analysis, with their corresponding recombinases sharing 31.55–94.32% amino acid sequence identity with IS110. For each bRNA-DNA pair, a position-by-position interaction matrix was generated by scoring local runs of consecutive complementary bases, with longer contiguous pairing tracts assigned higher scores. Then, matrices were merged and normalized to identify the recurrent complementarity signals across homologous systems.

### Bridge RNA secondary-structure analysis

The reference bRNA secondary structure was mapped onto the ncRNA alignments and manually inspected to identify candidate bRNA boundaries. Consensus secondary structures were predicted using ConsAlifold^64^ from 20 groups of ncRNA multiple sequence alignments prepared from sequences passing the 170-nt minimum-length filter, and visualized using R2R^65^.

### Structural modelling of IS110 recombinases and the bridge recombination complex

Structures of IS110 recombinase monomers and the IS110 bridge recombination complex were predicted using AlphaFold 3 via AlphaFold Server^33^. Monomeric structures were modelled individually using the corresponding full-length protein sequences without additional molecular components. For complex prediction, the 100-nt target DNA sequence was designed based on the IS110-copy2 insertion-site flanking sequences in *S. coelicolor* M145, with the target site defined as 11C, whereas the 100-nt donor DNA sequence was centred on the RE-LE junction of IS110 mini-circle. The anticipated TBL-tDNA pairing arrangement was defined using one candidate 12-bp recognition window (LT, −6 to +1; RT, −3 to +5) as a reference. Local non-complementary positions were introduced between the paired strands of the target and donor DNA substrates to favour strand opening and the formation of the intended bRNA-DNA hybrids during structure prediction. The wild-type bRNA sequences were supplied as separate TBL (nt 27−91) and DBL (nt 95−204) fragments. The complex was modelled with four copies of the wild-type IS110 recombinase (405 aa), four individual 100-nt DNA strands (two target-derived and two donor-derived), one copy of each RNA fragment and four Mg^2+^ ions. Predicted structures were visualized using UCSF ChimeraX^66^.

### Structural comparison and similarity searches

Structural superpositions among IS110 recombinases were performed using Matchmaker in UCSF ChimeraX^66^. To identify structural similarities with other protein families, the full-length *S. coelicolor* IS110 structure (AlphaFold Protein Structure Database^67^, AF-P19780-F1-model_v6) and its CC-linker region (residues H165−G234) were independently queried against the PDB25 representative dataset using the DALI server^68^. Retrieved structural matches were manually inspected for local similarities, and selected PDB structures were superimposed using ChimeraX Matchmaker for comparison and visualization.

### In silico analysis of genomic target sites with different recognition window lengths

The TK24 reference genome was searched using a custom Python script for perfect matches to 8−15 nt sequences containing a conserved central motif and variable flanking nucleotides. Both strands were searched. The number of genomic matches for each distinct sequence was counted.

Sequences with zero matches were excluded, and sequences with one match were considered uniquely addressable.

### IS621-mediated GFP inversion in *E. coli*

Plasmids used in this assay were designed based on the IS621 study^4^. The effector plasmid expressed the IS621 recombinase under the T7p and IS621 bRNA-HDV under the J23119p. The reporter plasmid contained a Bba_R0040-target-inverted_GFP-donor cassette. Both plasmids were co-transformed into *E. coli* BL21(DE3), and transformants were selected using kanamycin and spectinomycin. The resulting strains were cultured on LB agar supplemented with 0.07 mM IPTG overnight, after which cells were harvested for flow cytometry. A total of 1,000,000 events were acquired per sample using a flow cytometer (ID7000, Sony). GFP-positive cells indicated successful inversion. Alternative LTG and RTG pairing registers were designed by modifying the bRNA while keeping the reporter plasmid unchanged.

### Plasmid loss assay

Plasmids were introduced into TK24 by intergeneric conjugation, and exconjugants were serially passaged on SFM agar with or without apramycin selection (50 μg ml^−1^). Three independent serial passage lineages served as biological replicates. At each passage, spores from the densest growth region were streaked onto fresh SFM agar and incubated at 28 °C for one week to allow the next round of sporulation. Ten colonies per replicate were replica-plated in parallel onto SFM agar with and without apramycin. Plasmid stability was calculated as the percentage of apramycin-resistant colonies. The initial conjugation plate was designated P0, and serial passage was continued for five consecutive growth-and-sporulation cycles (P1-P5).

### Heterologous production and LC-HRMS analysis of RK-682

The RK-682 BGC^37^ was introduced into TK24 by IS110-mediated genomic poly-C site insertion (pSBR06 vector), giving TK24::pSBR34-14C and TK24::pSBR34-17C, or by φC31 *attP-int* mediated genomic *attB* site insertion (pSET152 vector) as positive control; insertion sites were verified by junction PCR. TK24 wild-type, TK24::pSBR06 and TK24::pSET152 served as negative controls. For RK-682 production, seed cultures were inoculated from mycelia cultured on SFM plate into TSBY liquid medium and grown at 28 °C and 220 rpm for 2 days, and then transferred into R5^-^ liquid medium^23^ at 7.5% (v/v) inoculum and cultivated at 28 °C and 220 rpm for 5 days. Mycelia were harvested by centrifugation (4,000 × *g*, 5 min), washed twice with Milli-Q water and weighed, then extracted with 40 ml ethyl acetate overnight. After centrifugation (4,000 × *g*, 20 min) the organic phase was evaporated to dryness, and the residue was redissolved in 1 ml HPLC-grade methanol, centrifuged (13,000 × *g*, 10 min) and filtered through a 0.22 μm organic-phase membrane. Extracts were analysed on an Agilent 6545 LC/Q-TOF system with electrospray ionisation in negative ion mode, using a Phenomenex C18 column (5 µm, 4.6 × 250 mm) at 1 ml/min with an injection volume of 10 µl and 20 mM ammonium acetate (A) and HPLC-grade methanol (B) as mobile phases: 0–14 min, 85 to 95% B; 14–18 min, 95% B; 18–19 min, 95 to 85% B; 19–22 min, 85% B. RK-682 (C_21_H_36_O_5_) was detected as [M–H]^−^ at calculated *m/z* = 367.2479; its identity was confirmed by targeted MS/MS of this precursor at collision energies of 20% and 40%. Production was expressed as a relative yield calculated as the summed RK-682 peak area divided by the corresponding cell weight.

### Screening of insertion libraries for enhanced indigoidine production

The *stnY*p-*indC* was introduced into TK24 using either the original pSET152 vector or the pSBR122 vector (rTBL IS110). Indigoidine extraction was adapted from a previous method with modifications^69^. For rapid screening of the insertion library, exconjugants were inoculated from the conjugation plate onto YMS agar plates supplemented with 50 µg ml^−1^ apramycin and 40 µg ml^−1^ nalidixic acid, and cultured at 28 °C for 7 days. Agar plugs containing the resulting lawns were collected using a 6-mm-diameter metal punch and weighed. Indigoidine was extracted with 10 vol DMSO (v/w; approximately 600 µl DMSO per 60 mg agar plug). After centrifugation, 100 µl of each extract was transferred to a 96-well plate, and the absorbance at 612 nm was measured using a microplate reader (Varioskan LUX, Thermo Scientific). Relative indigoidine production was normalized to that of the pSET152 control group. Three independent agar plugs were analysed per strain. The three highest-producing strains identified in the preliminary screen were further verified in scaled-up cultures in the absence of antibiotic selection. Seed cultures were prepared in TSB (per litre: 17 g tryptone, 3 g soy peptone, 5 g NaCl, 2.5 g K_2_HPO_4_, 2.5 g glucose) and grown at 28 °C, 220 rpm for 36 h; 7.5% (v/v) of each seed culture was then inoculated into a 250 ml flask containing 50 ml TSB and cultivated at 28 °C, 220 rpm for 5 days. Mycelia from 100 µl of culture were collected by centrifugation at 13,000 × *g* for 2 min, the supernatant was discarded, and the pellet was extracted with 1 ml DMSO by vortexing for 10 min followed by sonication in an ice-water bath for 30 min. Extracts were clarified by centrifugation and the absorbance at 612 nm was recorded as described above.

For precise quantification, a standard curve relating absorbance at 612 nm to indigoidine concentration was generated by serially diluting commercially obtained indigoidine standard powder (CAS no. 2435-59-8) in DMSO. Indigoidine titres in the culture broth (g L^−1^) were then calculated from the standard curve after correction for the extraction dilution factor. To further confirm the identity of indigoidine produced by TK24::*indC*, the extracts were analysed by LC-HRMS using the same instrument and column as described above for RK-682, with an injection volume of 5 µl. The mobile phases consisted of HPLC-grade water (A) and methanol (B), with the following gradient program: 0-25 min, 10 to 90% B; 25–28 min, 90% B; 28–28.5 min, 90 to 10% B; 28.5–30 min, 10% B. Mass spectrometric detection was performed in negative ion mode, and indigoidine (C_10_H_8_ N_4_O_4_) was detected as [M–H]^−^ at calculated *m/z* = 247.0473.

### Analysis of protein length distributions and domain architecture

Protein domains were identified using HMMER hmmsearch with a custom profile derived from Pfam^70^ PF01548 for the N-terminal RuvC-like domain (designated PF01548-N1; Supplementary Fig. 40) and PF02371 for the C-terminal Tnp-associated domain (independent E-value ≤ 1 × 10⁻⁵). The middle region was defined as the sequence between the two HMM-defined domains. Full-length protein lengths were examined using the initial nr100 collection, and regional length distributions were analysed using histograms and kernel density estimation. Five operational middle-region length groups (LenG1–LenG5) were defined from the observed distribution modes using inclusive ranges of 70–98, 99–134, 135–147, 148–172 and 173–200 aa, respectively. A full-length interval of 300–460 aa was applied where specified for downstream analyses.

### Collection and structural annotation of IS110 proteins

Predicted IS110 protein structures were obtained from AlphaFold DB v6 (August 2026; 14,230 models)^67,71^. After clustering full-length sequences at 90% identity, the highest-mean-pLDDT model per cluster was retained if its mean pLDDT was ≥ 70, yielding 6,674 models. An ISfinder reference panel comprised 350 structures after excluding one putatively truncated reference: two experimental cryo-EM structures (IS621, PDB: 8WT6; ISCro4, PDB: 9T56) retrieved from PDB^72^, 291 models retrieved from AFDB and 57 models predicted using AlphaFold 3^33^. All 7,024 structures underwent common structural annotation. Secondary structure was assigned with mkdssp^73^, treating DSSP H, G and I states as helical, and candidate coiled coils were assessed using COILS^74^ (MTIDK matrix; 28-residue window). The first two successive candidate helices of ≥ 21 residues within the middle region were evaluated as CC1 and CC2. Helix axes were obtained by singular-value decomposition of Cα coordinates, allowing evaluation of antiparallel geometry and crossing angle; candidates with a CC1-CC2 length difference > 14 residues were excluded. The CC-linker was defined by the residues between CC1 and CC2, and the N- and C-side connecting segments by the remaining middle-region residues. Models lacking a qualifying helix pair or having mean CC-linker pLDDT <70 were excluded. After filtering, 6,878 models remained (289 ISfinder and 6,589 AFDB), which were clustered at 90% identity using MMseqs2 (--min-seq-id 0.9 -c 0.8 --cov-mode 0) to obtain 6,585 representatives. Predicted protein structures were inspected and illustrated using UCSF ChimeraX^66^.

### Middle-region sequence conservation analysis

For exploratory comparisons, middle-region sequences from L1–L5 were independently clustered at 30%, 30%, 50%, 30% and 60% amino-acid identity, yielding 819, 392, 327, 277, and 388 representatives, respectively. Within-class sequences were aligned using MAFFT E-INS-i; alignment columns with ≥ 50% non-gap occupancy were included in sequence logos. For the cross-class comparison, 50 proteins per class were sampled without replacement with weights proportional to ln(cluster size + 1), jointly aligned (n = 250) and visualized using columns with ≥ 10% non-gap occupancy across the combined alignment.

Structural-region comparisons were conducted separately on CC1, CC2, the CC-linker and the complete CC1–linker–CC2 segment. After exact deduplication using the complete segment, a pooled sample comprised 401 representatives at 30% identity. Class-specific samples comprised 322, 585, 380, 483, and 136 proteins for L1–L5. Additional MMseqs2 clustering was performed at 40% for L1, 50% for L2 and 60% for L4; L3 and L5 required no further similarity clustering. The L2 subset of 585 was retained as the closest available sample to the nominal 500-sequence target. CC1 and CC2 were aligned independently using MAFFT L-INS-i, whereas linker-containing regions were aligned with E-INS-i. The separate helix alignments were concatenated by protein identity where required; untrimmed regional alignments were used to build profile HMMs with HMMER hmmbuild. Protein multiple-sequence alignments were visualized with ESPript^75^.

### Structural similarity analysis of IS110 recombinases

Pairwise structural similarities among IS110 recombinases were evaluated using US-align, with the mean of the two length-normalized TM-scores used as a symmetric similarity measure. Structural dendrograms were constructed by average-linkage clustering (UPGMA) using 1 − mean TM-score as the dissimilarity measure. Within- and between-LenG structural similarities were summarized using all valid unordered pairwise comparisons. To identify structural similarities with other protein families, the full-length *S. coelicolor* IS110 structure (AF-P19780-F1-model_v6) and its CC-linker region (residues H165–G234) were independently queried against the PDB25 representative dataset using the DALI server. Selected structural matches were inspected and superimposed using ChimeraX Matchmaker.

### Annotation and structural analysis of CC-linkers

CC-linker boundaries were defined by the intervening residues between the structure-guided CC1 and CC2 helices. Helical organization was assessed by counting consecutive DSSP helical states (H, G and I) spanning at least four residues. Linkers were classified as H0, H1, H2 or Hm, corresponding to zero, one, two or at least three qualifying helical units, respectively. A subset of 525 CC-linker structures was retained for pairwise structural comparison and hierarchical clustering. Candidate structural groups were assessed by integrating structural similarity, helical organization and three-dimensional packing. Members lacking sufficient evidence for discrete subtype assignment were retained in unresolved or pooled variant groups. Dendrogram branches were coloured by candidate group when all descendant members shared the same assignment and grey otherwise.

### Annotation and comparative analysis of C-terminal structural variation

Homologous terminal-helix endpoints were inferred by combining profile HMM mapping, three-dimensional structural alignment and DSSP annotation. Supported endpoints required concordant mapping across 15 profiles (coordinate spread ≤ 3 aa), local structural support and agreement between sequence- and structure-derived endpoints within three residues. The sequence-derived coordinate was retained as the supported homologous endpoint (Ehom). Assignments lacking sufficient evidence were classified as candidate or unresolved. The C-tail was defined as the sequence downstream of Ehom. Continuous anchor elongation was identified when the homologous anchor helix extended more than three residues beyond Ehom, whereas additional distal helices were defined as separate downstream DSSP H/G/I segments spanning at least five residues. C-tail lengths and additional distal helix frequencies were summarized across LenG1–LenG5 using supported and evaluable assignments. Wilson 95% confidence intervals were calculated for proportions. Representative C-terminal structures were aligned separately against founding IS110 (AF-P19780-F1-model_v6) and experimental IS621 (PDB 8WT6, chain B) using US-align. Rigid-body transformations derived exclusively from C-core Cα atoms were applied to the entire C-extended regions without further terminal-region fitting. Structures were visualized using PyMOL.

### Family-wide phylogenetic analysis of IS110 recombinases

For family-wide phylogenetic analysis, proteins ≥ 300 aa were screened using HMMER with PF01548-N1 and PF02371 profiles for the N-terminal RuvC-like and C-terminal Tnp-associated domains, respectively (independent E-value ≤ 1 × 10⁻⁵). Of 185,916 candidates, 178,809 passed the domain-length filters (N > 80 aa; C > 100 aa). Concatenated N+C sequences were clustered using MMseqs2 at 40% amino-acid identity and 80% coverage (--min-seq-id 0.4 -c 0.8), yielding 1,079 representatives. Their full-length sequences were aligned using MAFFT E-INS-i v7.525 and trimmed using trimAl -gappyout, retaining 282 alignment positions. An unrooted maximum-likelihood (ML) tree was inferred using IQ-TREE 3.1.4 with ModelFinder, 2,000 ultrafast bootstrap (UFBoot) replicates and 1,000 SH-aLRT replicates (seed 12345). Q.PFAM+F+R9 was selected under the Bayesian information criterion.

### Phylogenetic sensitivity analysis and association with middle-region length

To assess the contribution of different sequence regions to phylogenetic inference, five alternative alignments were constructed from the same 1,079 representatives. Independently aligned N- and C-terminal sequences were analysed separately (N and C) or as a concatenated matrix (NC-A). Two additional matrices were derived from the full-length alignment by removing middle-region residues followed by realignment-site trimming (NC-B), or retaining columns with ≥ 95% of nongap residues assigned to either terminal region and masking the remaining residues outside the dominant region (Full-mask). ML phylogenies were inferred with IQ-TREE using region-specific substitution models and N/C partitioning where applicable. Topological concordance among the six trees was assessed using normalized Robinson–Foulds distances, exact quartet discordance and supported split recovery. Strongly supported splits were defined by UFBoot ≥ 95% and SH-aLRT ≥ 80%. Phylogenetic associations of LenG1–LenG5 were evaluated using multistate parsimony scores and same-class nearest-neighbour fractions based on topological distances. Statistical significance was assessed using 9,999 tip-label permutations preserving group sizes, with Benjamini–Hochberg correction applied within the predefined test sets. The correspondence between length groups and individual phylogenetic lineages was evaluated using the maximum F1 score across both sides of each unrooted tree split.

### Evolutionary analysis of catalytic motif variants

Catalytic motif variation was examined by mapping homologous residues within the N-terminal RuvC-like domain using multiple sequence alignments and reference recombinases. Recombinases were annotated according to the amino acid composition of the four catalytic residues, with DEDD and DDDD representing the principal motif states examined. Sequences containing additional substitutions, ambiguous residues or alignment gaps at the corresponding positions were recorded separately. To investigate the evolutionary relationships of DDDD-type recombinases, two complementary datasets were subjected to phylogenetic analysis. Dataset A comprised recombinases related to IS110, with sequence representatives selected based on amino acid sequence similarity. IS621 and ISCro4 were included as reference outgroups. Dataset B comprised representative ISFinder recombinases and additional RuvC-related reference proteins, providing a broader evolutionary framework for evaluating catalytic motif diversification. Maximum-likelihood phylogenies were reconstructed from the corresponding sequence alignments Local ancestral-state analyses were additionally conducted for supported clades containing DEDD- and DDDD-type recombinases. Putative motif-state transitions were inferred by comparing reconstructed ancestral and descendant states, with ancestral-state probabilities retained as measures of inference uncertainty. Evolutionary direction was interpreted conditional on the adopted rooting strategy, tree topology and ancestral-state reconstruction model. Where applicable, site-specific evolutionary rates and selective constraints were evaluated using amino acid substitution-rate estimates and fixed-effects likelihood (FEL) analysis.

### Taxonomic distribution of IS110 recombinases

For taxonomic analyses, IS110 recombinase records within the 300–460-aa length range were subjected to accession-level quality control and exact full-length amino acid sequence deduplication, yielding 192,054 unique sequences (nr100). Taxonomic assignments were reconciled at the accession level and aggregated by unique protein sequence. Sequences were summarized according to their taxonomic lineages and middle-region length groups (LenG1– LenG5), retaining unresolved and mixed assignments as separate categories where applicable. To assess the influence of sequence redundancy, nr100 sequences were mapped to existing MMseqs2 clusters defined at 95% amino acid identity and 80% bidirectional coverage. A total of 192,025 sequences were mapped to 99,096 clusters. Taxonomic distributions were compared using two complementary nr95 counting schemes: one representative sequence per cluster and fractional weighting of cluster members such that each cluster contributed a total weight of one. Identical inclusion criteria were applied to the corresponding matched datasets. Taxonomic composition was visualized using hierarchical diagrams and length-group composition plots. Percentages were calculated using the corresponding panel-specific denominators, with low-frequency and unresolved taxa grouped as indicated in the figure legends. Sequence counts and cluster-weighted estimates were interpreted as measures of database representation rather than host abundance, species richness or ecological prevalence.

### Profile HMM-based identification of IS110-like and IS900-like recombinases

Two reference sets comprising 2,095 IS110-like and 3,241 IS900-like recombinases were used to construct group-specific profile HMMs. These reference sets represented DDDD-associated lineages associated with poly-C and non-poly-C flanking sequences, respectively. Reference and background sequences were partitioned into training, validation and test sets at an approximate ratio of 60:20:20, keeping homologous sequence groups (≥ 80% amino acid identity and ≥ 80% bidirectional alignment coverage) within the same partition. Sequences with uncertain group assignments were excluded from supervised model development. The selected IS110-like and IS900-like profiles were constructed from 84 nr70 and 233 nr80 training representatives aligned using MAFFT E-INS-i and L-INS-i, respectively. Full-length profile HMMs were generated using HMMER v3.4 (hmmbuild, --symfrac 0.5). Validation-derived sequence bit-score thresholds were 385.5 and 382.8, respectively. Group assignments were determined by comparing scores centred on their respective thresholds and normalized by the scaled median absolute deviation of the corresponding validation scores. Sequences failing both thresholds or yielding tied normalized scores were left unassigned. The frozen models were evaluated using the internal homology-group holdout set and subsequently applied to the BSAIS110s dataset. HMM-based assignments were treated as operational group annotations rather than direct evidence of catalytic residue composition or DNA flanking-sequence specificity.

### Plasmid instability associated with a mutant IS110 recombinase

pSBR132 was a *Streptomyces* multi-copy plasmid with mutated IS110 recombinase (*ori*(ColE1), *acc3(IV)*, *tsr*, *oriT*, pSG5 replicon, IS110 RE-LE-*rec*^D14A, S318A, S319A^). Before conjugation, its integrity in both the cloning host DH10B and the conjugation donor ET12567/pUZ8002 was verified by nanopore-based whole plasmid sequencing (Tsingke Biotech). pSBR132 was subsequently introduced into TK24. The resulting exconjugants were passaged onto fresh SFM agar with apramycin selection (50 μg ml^−1^) and grown at 28 °C for 5 days, then subjected to colony PCR with primers targeting the RE-LE junction. PCR amplicons were sequenced and aligned to the reference plasmid to identify SNPs and indels.

### Characterization of IS117 from *S. coelicolor* M145

IS117 RE-LE junction was detected with divergent primer pairs and subjected to Sanger sequencing. Secondary structure of IS117 LE ncRNA was predicted with the assistance of RNAfold^76^ to inform locally reverse-complementary regions and visualized with R2R^65^. Known targets (Target2, Target3) and predicted targets (Target1, Target4) were aligned to donor based on the CT core assumption inferred from IS621. Target prediction considered the presence and functionality of the HSG in the RNA.

## Data availability

Long-read genomic sequencing data and RNA sequencing data generated in this study have been deposited to the NCBI SRA under BioProject accession PRJNA1560352. Source data are provided with this paper. The IS110 plasmids pSBR06 and pSBR44c are available from Addgene (IDs 266206 and 266207).

## Code availability

Custom scripts used for data analysis and visualization in this study are available from the corresponding author upon request.

## Acknowledgements

We thank Prof. Shengyou Huang and Dr. Huanyu Tao for their help in RNA structure prediction; Dr. Yi Li, Dr. Mingxing Wang, Dr. Jingyao Tang, Dr. Zhe Deng and Dr. Yating Liu for constructive discussions on recombination mechanism, phylogenetic analysis, and comments on the manuscript. This work is supported by Interdisciplinary Research Support Program of Huazhong University of Science and Technology (HUST, 2026JCYJ064). The computation was completed on the HPC Platform of HUST and LC-HRMS was performed on the Analytical & Testing Center and Medical Subcenter of HUST.

## Author information

These authors contributed equally: Zhiyu Zhong, Liyuan Jia.

## Contributions

Conceptualization: Y.S., Z.Z. and L.J. Methodology: Z.Z. and L.J. Investigation: Z.Z., L.J., L.Y., J.R., R.Z., R.Q. and H.Z. Visualization: Z.Z. and L.J. Formal analysis: Z.Z., L.J., L.Y., M.Z. and Y.S. Project administration: Z.Z. and Y.S. Supervision: Y.S. Funding acquisition: Y.S. and M.Z. Resources: Y.S. Writing—original draft: Z.Z. and L.J. Writing—review and editing: Z.Z., L.J. and Y.S.

