## Supplementary Information for "Revisiting the founding IS110 element reveals molecular diversification and pairing-register plasticity in bridge recombination"

* To whom correspondence should be addressed. E-mail: sunyuhui@hust.edu.cn


### Table of Contents


Supplementary Discussion 1 | Poly-C target preference and the natural propagation of IS110.

Supplementary Discussion 2 | Pairing-register plasticity in bridge recombination.

Supplementary Discussion 3 | Evolutionary implications of CC-linker diversification in IS110 recombinases.

Supplementary Fig. 1 | Nomenclature.

Supplementary Fig. 2 | Comparison of the *S. coelicolor* M145 and *S. lividans* TK24 genomes.

Supplementary Fig. 3 | RNA-seq of IS110 RE-LE junction and donor-proximal sequence instability associated with mutated recombinase.

Supplementary Fig. 4 | Activity of IS110p.

Supplementary Fig. 5 | Analysis of spontaneous IS110 mobilization in *S. coelicolor* M145.

Supplementary Fig. 6 | Poly-C targets exhibited length heterogeneity before IS110 plasmid integration.

Supplementary Fig. 7 | Sequence features of representative IS110-like elements.

Supplementary Fig. 8 | Inference of guide regions on IS110 LE ncRNA.

Supplementary Fig. 9 | Consensus secondary structures of putative LE ncRNA from IS110-related elements.

Supplementary Fig. 10 | Comparative sequence alignments of IS110, IS621 and ISCro4 recombinases.

Supplementary Fig. 11 | Structural comparison of IS621 and IS110 recombinases and bridge recombination complexes.

Supplementary Fig. 12 | Design of IS110 Coiled-coil replacement variants.

Supplementary Fig. 13 | Structural comparison of the IS110 CC-linker with similar regions of proteins from other families.

Supplementary Fig. 14 | Comparison of the IS110 CC-linker and other helical architectures in relation to nucleic acids.

Supplementary Fig. 15 | Determination of IS110 cleavage site by mutated donor core.

Supplementary Fig. 16 | Alternative base pairing registers between TBL and poly-C targets.

Supplementary Fig. 17 | Structural comparison of the IS110–TBL–tDNA complex with related RNA-guided complexes.

Supplementary Fig. 18 | IS621-mediated GFP inversion in *E. coli*.

Supplementary Fig. 19 | Plasmid loss during serial passage.

Supplementary Fig. 20 | IS110-mediated integration across diverse actinomycete hosts.

Supplementary Fig. 21 | Genotyping of IS110- and φC31-*attP*/*attB*-mediated RK-682 BGC delivery.

Supplementary Fig. 22 | Characterization of indigoidine.

Supplementary Fig. 23 | WGS-defined genomic insertion sites in TK24::pSBR122 strains.

Supplementary Fig. 24 | Length distributions and sequence conservation of IS110 family recombinases.

Supplementary Fig. 25 | Length variation and sequence conservation of coiled-coil helices and CC-linkers across middle-region length groups.

Supplementary Fig. 26 | Multiple sequence alignment of representative IS110 family recombinases.

Supplementary Fig. 27 | Representative structures of IS110 family recombinases.

Supplementary Fig. 28 | Regional architectural variation across IS110 recombinase length groups.

Supplementary Fig. 29 | Regional structural similarity of IS110 recombinases within and between length groups.

Supplementary Fig. 30 | Regional structural similarity and diversification of IS110 recombinases.

Supplementary Fig. 31 | Structural diversity of CC-linkers in IS110 recombinases.

Supplementary Fig. 32 | C-terminal architectural variation across IS110 recombinases.

Supplementary Fig. 33 | Phylogenetic relationships and associated diversification of IS110 recombinases.

Supplementary Fig. 34 | Phylogenetic association of middle-region length classes and cross-tree concordance.

Supplementary Fig. 35 | Phylogenetic distribution and diversification of DDDD-type IS110 recombinases.

Supplementary Fig. 36 | Evolutionary diversification and selective constraints of the RuvC catalytic motif in IS110 recombinases.

Supplementary Fig. 37 | Taxonomic distribution of IS110 recombinases and their middle-region length groups.

Supplementary Fig. 38 | Re-interpreting IS117 in the context of bridge recombination.

Supplementary Fig. 39 | Comparison of non-redundant sequence repertoires of IS110 recombinases and Tas proteins.

Supplementary Fig. 40 | Modification of the PF01548 HMM profile to delineate the N-terminal RuvC domain.

Supplementary Fig. 41 | Hypothetical evolutionary scenarios for CC-linker diversification in IS110 recombinases.

Supplementary Fig. 42 | Uncropped images of gels in Main Text.

Supplementary Fig. 43 | Uncropped images of gels in Supplementary Figures.

### Supplementary Discussion 1 | Poly-C target preference and the natural propagation of IS110.

The hypermutable nature of poly-C targets presents a major challenge in studying IS110 transposition. Length heterogeneity at native poly-C loci means that comparisons with a single reference sequence can incorrectly assign variable cytosines to IS termini or interpret pre-existing repeat variation as insertion-associated indels. Consequently, the precise boundaries and native donor configuration of IS110 has long remained unresolved. Our direct determination of the circular RE-LE junction resolves this ambiguity, demonstrating that the donor excludes the flanking poly-C tract apart from a single core C. This finding also calls for reconsideration of the proposed donor-binding arrangements of other poly-C-targeting elements, including IS31940, for which a poly-C-containing donor substrate was tested in the large-scale parallel screen of bridge recombination systems in mammalian cells but showed no detectable activity[1].

The presence of four IS110 copies in the M145 genome suggests that IS110 has undergone historical amplification. The scarcity of detectable spontaneous IS110 mobilization from a single genomic snapshot does not necessarily indicate intrinsically low transposition activity, as new insertions may remain undetected at the population level without favorable selection. Recent studies have demonstrated selection-driven enrichment of IS-associated genomic variants, including ISL3 expansion associated with improved bacterial fitness[2] and non-canonical gene amplifications that facilitate adaptation under selection[3]. However, our attempts to enrich additional IS110 integrations through serial passage under increasing apramycin concentrations were unsuccessful. One possible explanation is that a single chromosomal copy of *aac(3)IV* already confers high-level resistance, as TK24::pSET152 remained viable at concentrations exceeding 1,000 µg $ml^{-1}$, providing little selective advantage for additional integrations. We hope that more dosage-sensitive selection markers will facilitate the experimental reconstitution of intracellular IS110 transposition and enable multicopy integration.

The strong preference of IS110 for poly-C tracts, retained among related elements despite considerable recombinase divergence, raises questions about the evolutionary significance of this unusual target specificity. Although we demonstrated interspecies transposition by experimentally delivering the circular donor through conjugation, the natural route of IS110 dissemination remains unknown. Given the fact that (1) IS110 was originally discovered through its transposition from the *S. coelicolor* chromosome into a φC31 phage-derived plasmid DNA molecule[4], (2) our database mining identified another poly-C targeting IS110 element in the genome of the experimentally isolated, infectious *Streptomyces* phage TurkishDelight (GenBank Accession: MW291017), and (3) a recent study revealed the widespread occurrence of hypermutable poly-G tracts in phage genomes, which can mediate variation in receptor-binding proteins to evade bacterial resistance[5], we hypothesize that IS110 may exploit phages as vehicles for horizontal transfer. Such a route could couple its unusual target preference with dissemination between bacterial hosts, although direct evidence for phage-mediated IS110 transfer remains lacking.

### Supplementary Discussion 2 | Pairing-register plasticity in bridge recombination.

The poly-C target of IS110 complicates the assignment of a unique TBL-target pairing register, as multiple slipped alignments are theoretically possible. However, this ambiguity also provides an unusual opportunity to examine alternative pairing registers that might otherwise be overlooked in systems where the inferred native alignment is taken for granted. Counterintuitively, owing to the limited number of available G/C nucleotides in the TBL, the number of base pairs did not increase beyond the 9C target (Supplementary Fig. 16). We then envisioned a fixed pairing register at a 9C target and reasoned that longer poly-C targets might attract more insertions, but the nominal 14C and 17C loci showed similar insertion-supporting read fractions despite their different tract-length distributions (Fig. 1h), suggesting that tract length alone does not explain the observed distribution. Instead, examination of minimal flanking C numbers indicates alternative pairing registers at different poly-C tract lengths, potentially contributing to differences in integration efficiency (Supplementary Fig. 16). However, no definitive conclusion could be drawn unless defined base-pairing conditions were experimentally tested. Our TBL reprogramming results demonstrate that multiple registers can support productive recombination, challenging the assumption that bRNA reprogramming must preserve the inferred native pairing register. This pairing-register shift model may also help explain several otherwise disconnected observations, including IS621 TBL off-target sites containing one or two additional nucleotides in *E. coli*[6], differences in TBL and DBL performance in ISCro4, shifted motif patterns associated with ISCro4 DBL-mediated insertion in the human genome, and the effects of deleting two nucleotides downstream of the ISCro4 RTG[1]. Importantly, pairing-register plasticity does not imply equivalent recombination efficiencies. How different registers affect recombination efficiency remains to be systematically investigated. We suggest that alternative registers deserve consideration in future bRNA design, experimental comparisons across IS110-family elements, and off-target prediction algorithms.

### Supplementary Discussion 3 | Evolutionary implications of CC-linker diversification in IS110 recombinases.

The pronounced phylogenetic clustering of middle-region length groups (LenGs), despite their lack of exclusive monophyly, suggests that middle-region architecture carries phylogenetic information but does not fully resolve the evolutionary relationships among IS110 recombinases. These observations point to a relatively conserved structural scaffold that accommodates extensive diversification of the CC-linker.

Comparative structural analyses revealed broad associations between LenGs, helical organization and candidate structural groups, without strict one-to-one correspondence. Relatively simple helical configurations (LK) predominated among structured CC-linkers of LenG2, whereas multi-helical packing arrangements (MP) were more prevalent among LenG3–LenG5. Notably, LenG3 and LenG5 frequently shared four-helical organizations and similar spatial arrangements despite their differences in middle-region length, whereas LenG4 exhibited predominantly five-helical organizations with greater variation in helical packing. LenG1 members also tended to possess shorter coiled-coil helices than those in other length groups. These patterns raise the possibility of structural diversification through sequence insertion, deletion and helical remodeling, although uncertainties in structural prediction and regional annotation cannot be excluded.

These observations invite consideration of alternative evolutionary scenarios for the emergence of distinct CC-linker architectures (Supplementary Fig. 41). An ancestral short linker may have diversified through single or multiple acquisition events, followed by structural remodeling, whereas an ancestral long linker may have undergone secondary shortening through sequence loss. Recurrent gain, loss and remodeling of structural elements may also have contributed to diversification across lineages. However, the ancestral CC-linker configuration and the direction of these transitions remain unresolved. Further phylogenetic and ancestral-state analyses, together with structural and functional characterization, will be needed to evaluate these hypotheses and clarify the evolutionary significance of CC-linker diversification.

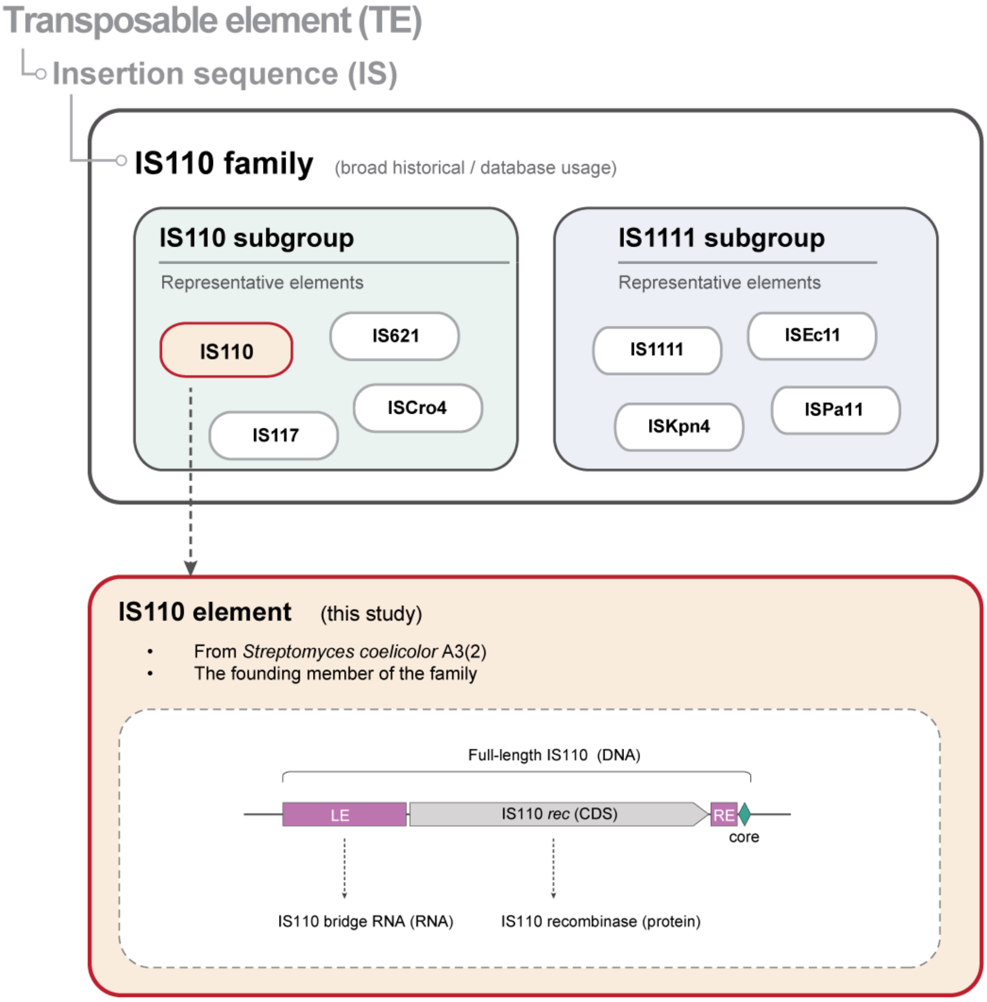


**Supplementary Fig. 1 | Nomenclature.** “IS110” is used at multiple hierarchical levels. In this study, “IS110” denotes the founding IS110 element unless otherwise specified. LE, left end; RE, right end; *rec*, recombinase coding gene; CDS, coding sequence.

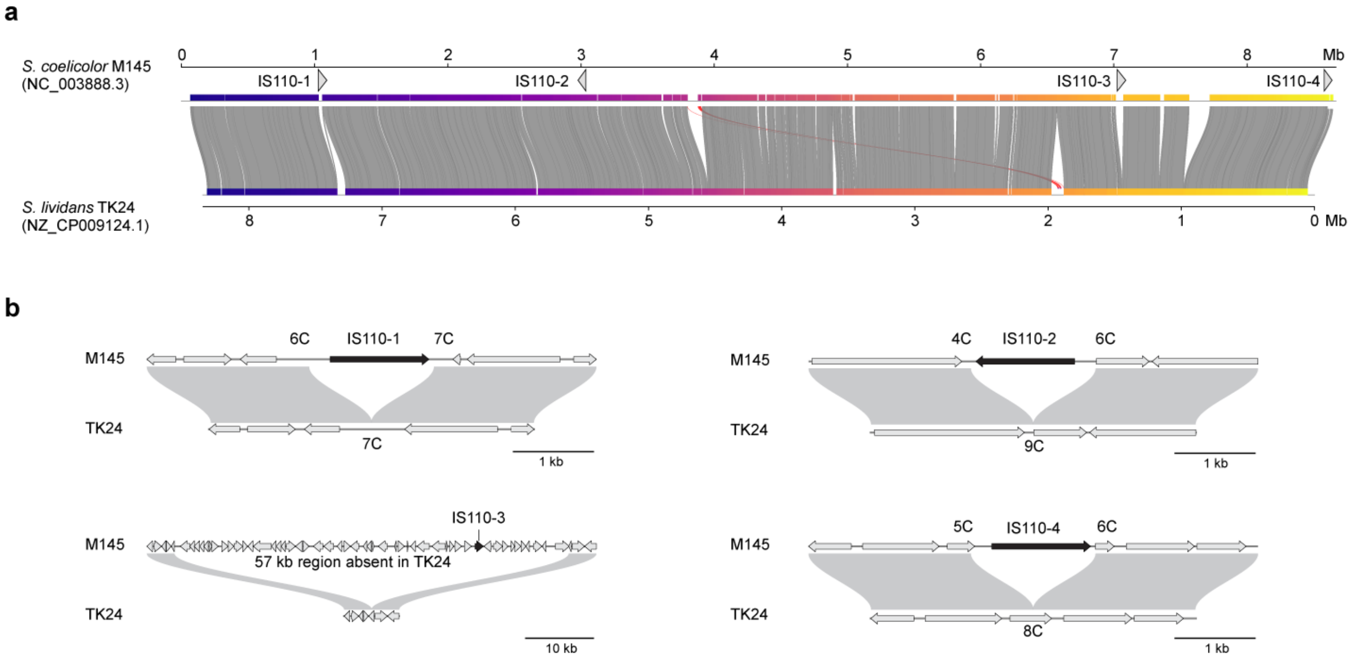



**Supplementary Fig. 2 | Comparison of the *S. coelicolor* M145 and *S. lividans* TK24 genomes. a**, Chromosomal synteny analysis between *S. coelicolor* M145 and *S. lividans* TK24 by pyGenomeViz. For visualization, the TK24 reference genome was reverse-complemented before alignment. Grey lines indicate homologous regions, red lines indicate inversions. **b**, Close-up views of the four IS110 copy in M145 and the corresponding unoccupied loci in TK24. IS110 copy 3 lies within a larger genomic island flanked by additional transposable elements, whereas the other three IS110 copies may represent subsequent insertions. The TK24 sequences at the orthologous, unoccupied loci provide an approximation of the pre-insertion state and support poly-C tracts as the IS110 target sites in M145. However, a unified IS110 boundary cannot be exactly defined by sequence subtraction of TK24 from M145.

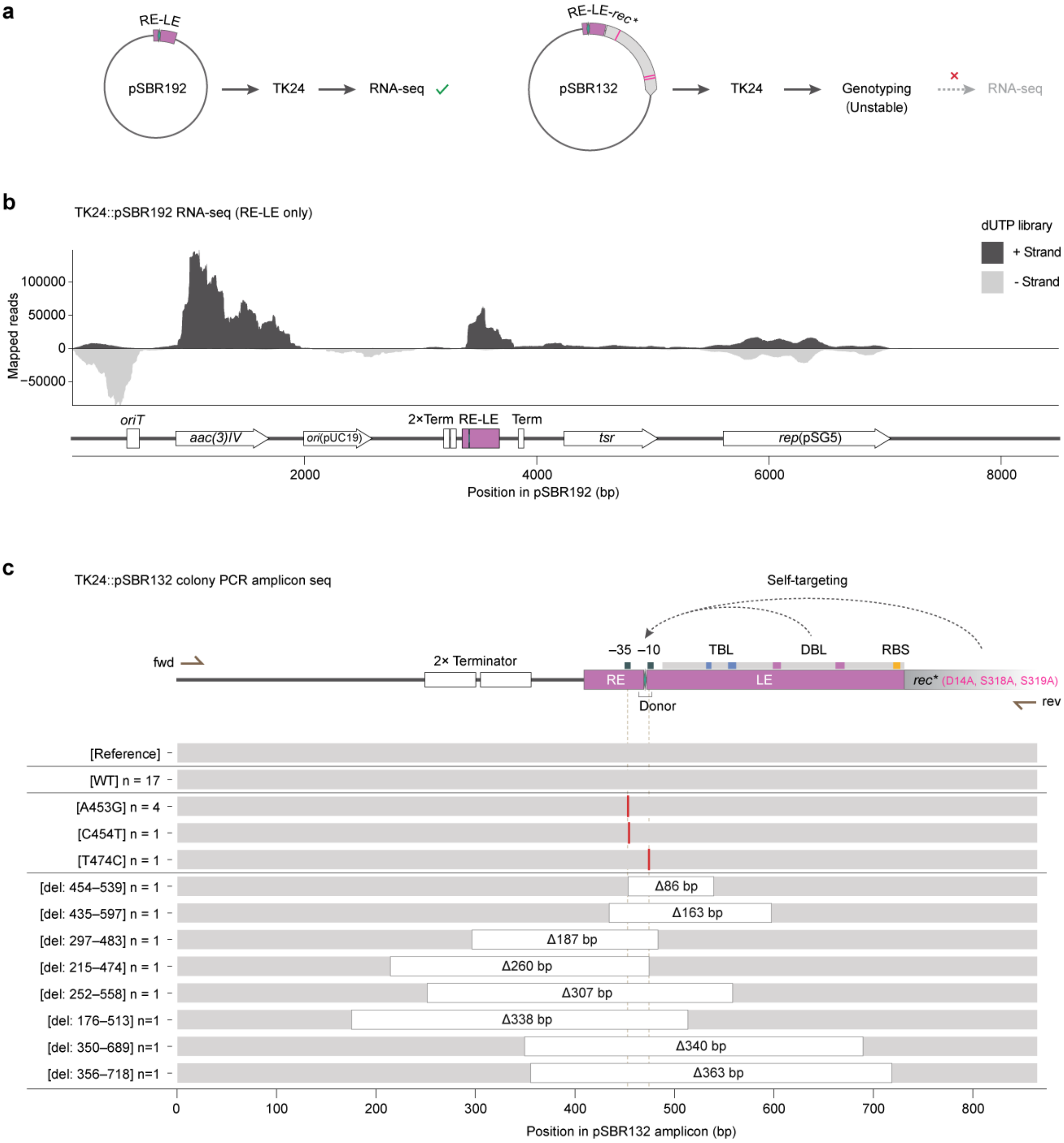



**Supplementary Fig. 3 | RNA-seq of IS110 RE-LE junction and donor-proximal sequence instability associated with mutated recombinase.** **a**, Experimental overview. To profile transcription from the IS110 RE-LE junction, the *Streptomyces* multicopy plasmid pSBR192 carrying the RE-LE region was introduced into *S. lividans* TK24 by conjugation. But initial design (pSBR132) also included the downstream recombinase carrying the catalytic substitutions D14A, S318A and S319A. Although pSBR132 was genetically stable in *E. coli*, it became unstable after introduction into TK24 and was therefore not used for RNA sequencing. **b**, Strand-specific RNA-seq read coverage mapped to pSBR192. Libraries were prepared using the dUTP method, enabling assignment of transcript direction. **c**, Amplicon-sequencing analysis of colony-PCR products from TK24 carrying pSBR132.

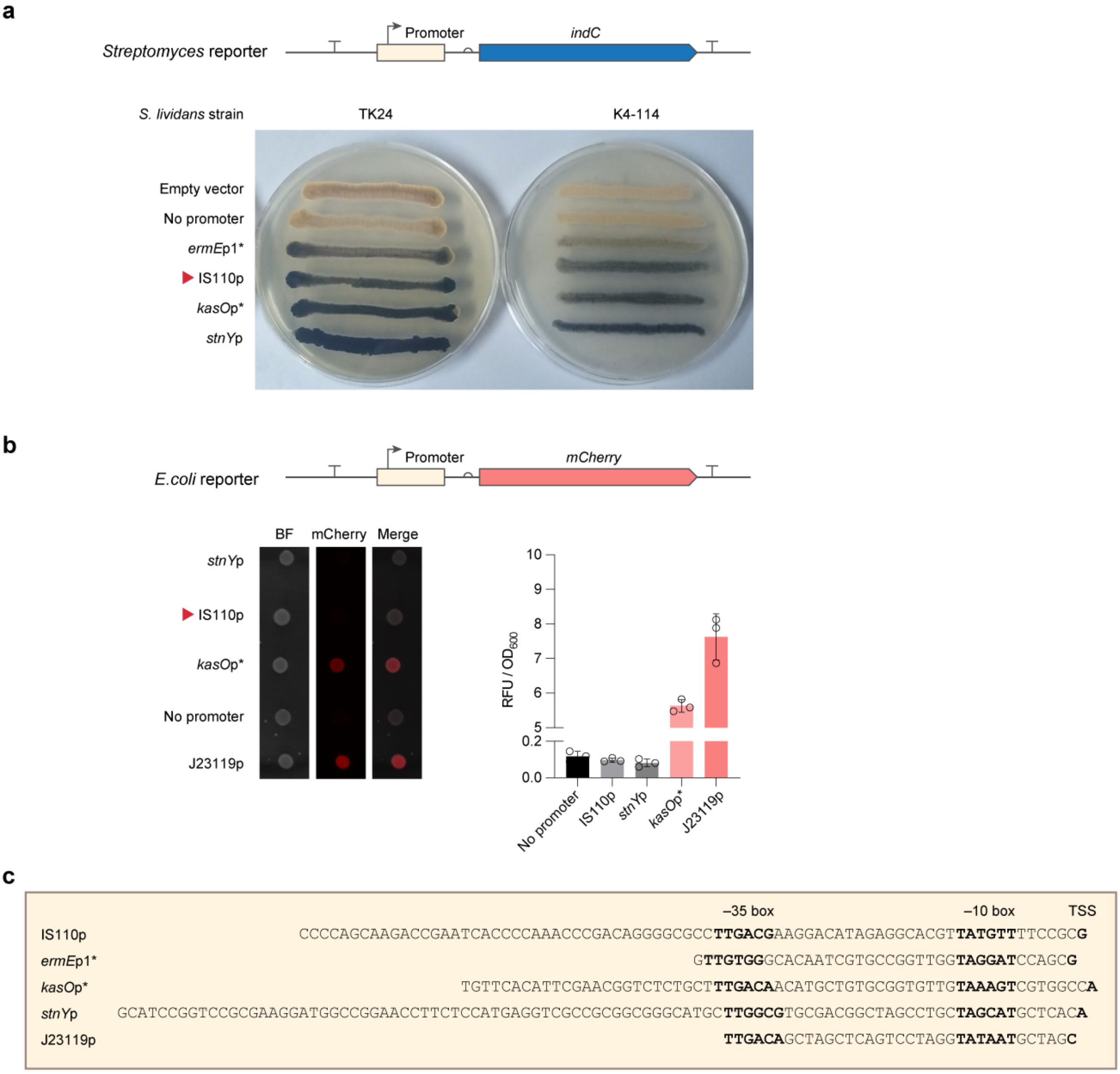


**Supplementary Fig. 4 | Activity of IS110p. a**, IS110p activity in *Streptomyces* measured using the *indC* reporter, which produces the blue pigment indigoidine. Images were acquired from the underside of plates after 7 days of growth. Although the endogenous blue pigment actinorhodin (ACT) was not produced by *S. lividans* TK24 under the tested conditions and is insoluble in DMSO, promoter activity was also evaluated in the ACT biosynthetic gene cluster deletion strain *S. lividans* K4-114 to exclude potential interference. Promoter activities shown in Fig. 1d were quantified by relative indigoidine production. **b**, IS110p activity in *E. coli* measured using an *mCherry* reporter. Images were acquired after overnight growth. BF, bright field. RFU, relative fluorescence units. **c**, DNA sequences of the promoters tested. TSS, transcription start site.

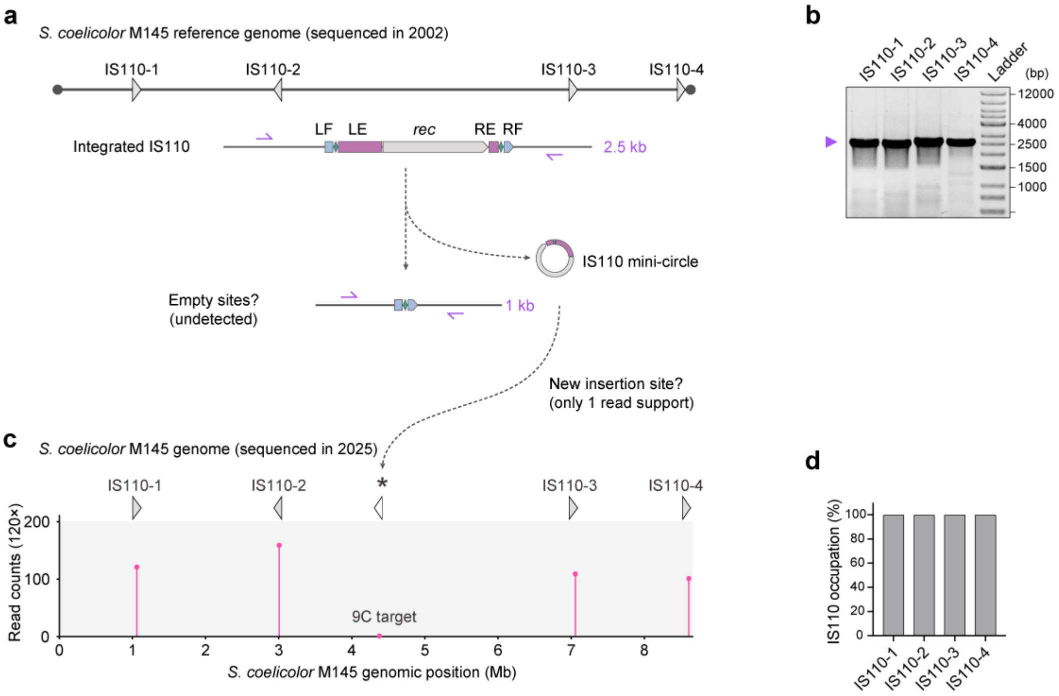


**Supplementary Fig. 5 | Analysis of spontaneous IS110 mobilization in *S. coelicolor* M145.** **a**, Schematic of spontaneous IS110 mobilization. The *S. coelicolor* M145 reference genome (NC_003888.3) was sequenced in 2002. The primers designed to detect occupied and predicted empty sites after excision are shown. **b**, PCR analysis of IS110 excision. Amplicons from the occupied configurations were expected to be approximately 2.5 kb, whereas those corresponding to empty sites after excision were approximately 1 kb. **c**, Identification of IS110 insertion sites in the *S. coelicolor* M145 strain maintained in our laboratory by WGS performed in 2025. Only a single read from 120× coverage supported a new insertion into a 9C target. **d**, IS110 occupancy at the four annotated loci, calculated as the number of reads supporting the occupied configuration divided by the total number of reads supporting either the occupied or predicted empty configuration.

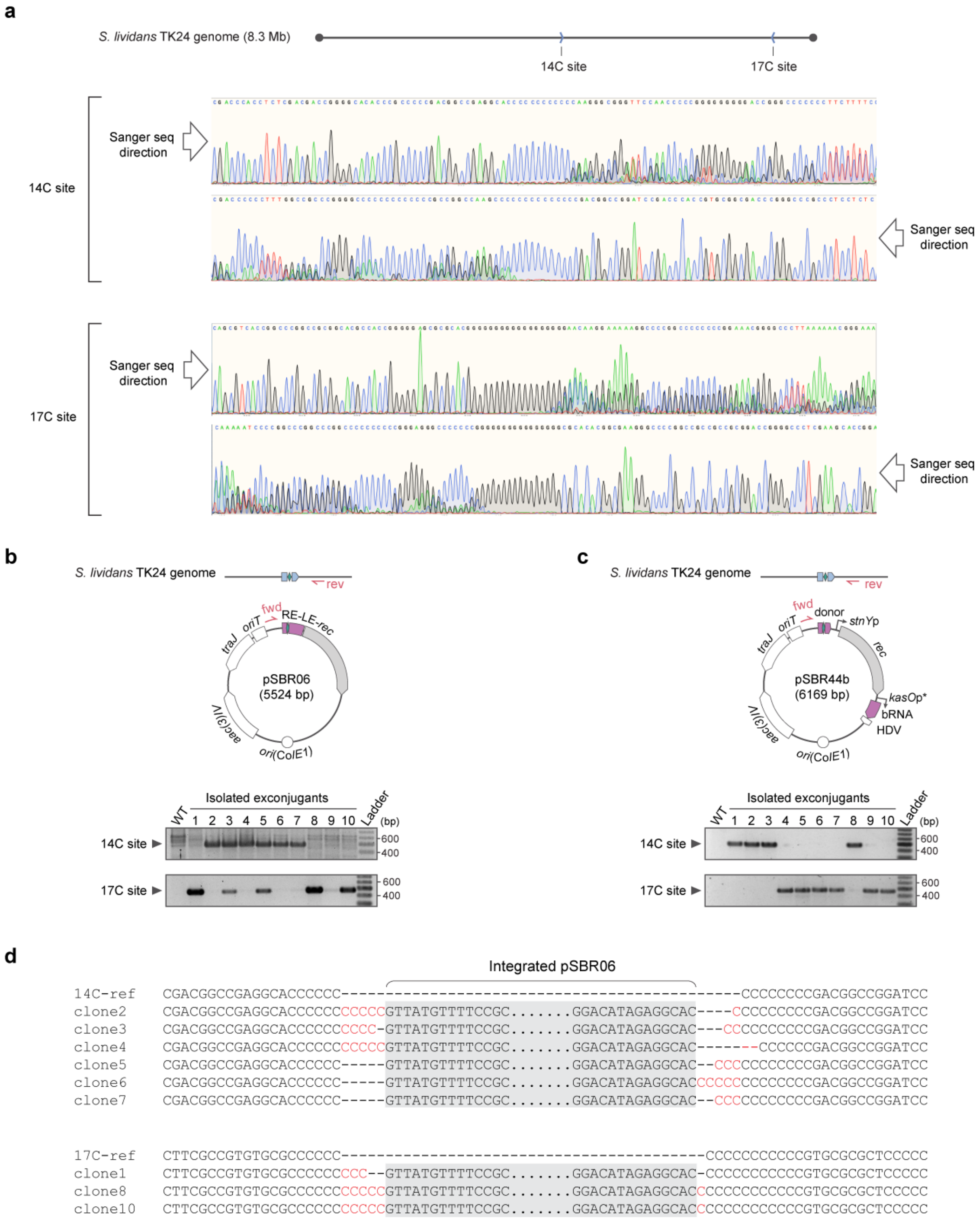


**Supplementary Fig. 6 | Poly-C targets exhibited length heterogeneity before IS110 plasmid integration.** **a**, Sanger sequencing of the two highest-ranked insertion targets, nominal 14C site and 17C site, amplified from wild-type TK24 genomic DNA. Overlapping signals appeared immediately after the poly-C/G tract in both sequencing directions, supporting heterogeneity in homopolymeric tract length. **b,c**, Plasmid maps and colony PCR validation of exconjugants generated using the *in-cis* IS110 vector pSBR06 (b) and the *in-trans* vector pSBR44b (c). Primers spanning the plasmid–genome junctions were used to identify integration at the two highest-ranked sites. **d**, Amplicon sequencing of the insertion junctions of TK24::pSBR06 exconjugants.

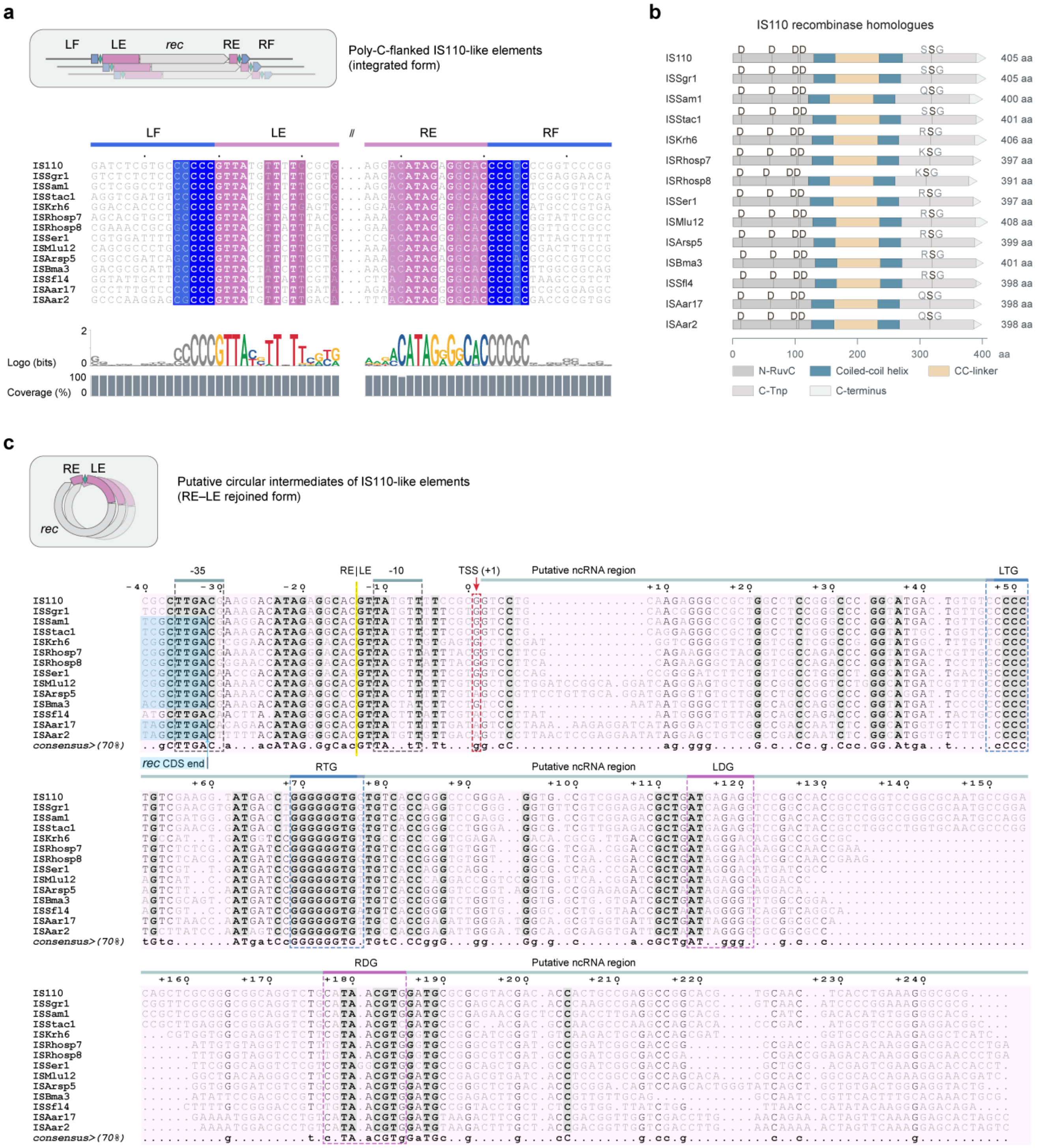



**Supplementary Fig. 7 | Sequence features of representative IS110-like elements. a**, Boundary sequence features of 14 representative IS110-like elements in their integrated forms. Insertion sequence boundaries were inferred from poly-C flanking motifs using IS110 as a reference. Sequence alignments of the left flank (LF), left end (LE), right end (RE) and right flank (RF) are shown with sequence logos and alignment coverage. Conserved nucleotides in the flanking and terminal sequences are highlighted in blue and pink, respectively. **b**, Recombinase architectures of the corresponding IS110-like elements, with structural regions and conserved catalytic motifs indicated. **c**, Comparative sequence analysis of representative IS110-like elements in their putative circular forms. The RE–LE junction, putative promoter elements (−35 and −10), transcription start site (TSS, +1), putative ncRNA region and LTG, RTG, LDG and RDG regions are annotated with reference to IS110. Sequence conservation is indicated by grey shading and character colour. Consensus sequences (>70%) are shown below the alignments. Nucleotide coordinates are relative to the IS110 TSS.

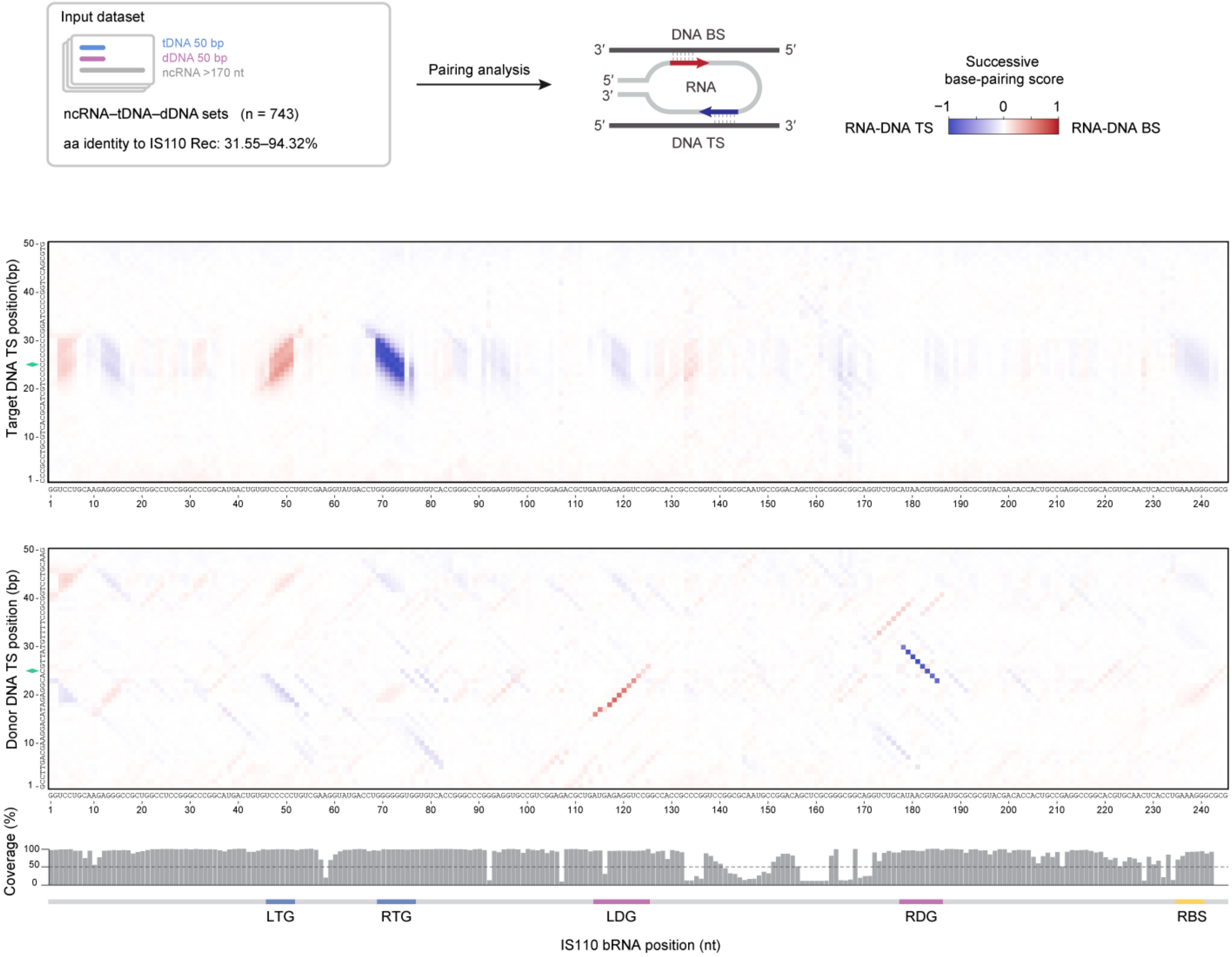


**Supplementary Fig. 8 | Inference of guide regions on IS110 LE ncRNA.** RNA–DNA complementarity analysis was performed on 743 representative ncRNA–tDNA–dDNA sets, as schematically illustrated above. Short +45° diagonals indicate potential pairing of the bRNA with the DNA bottom strand (BS), whereas −45° diagonals indicate potential pairing with the DNA top strand (TS). Representative IS110 target or donor DNA sequences are shown on the y-axis and the IS110 bRNA sequence on the x-axis. The green diamond denotes the recombination core.

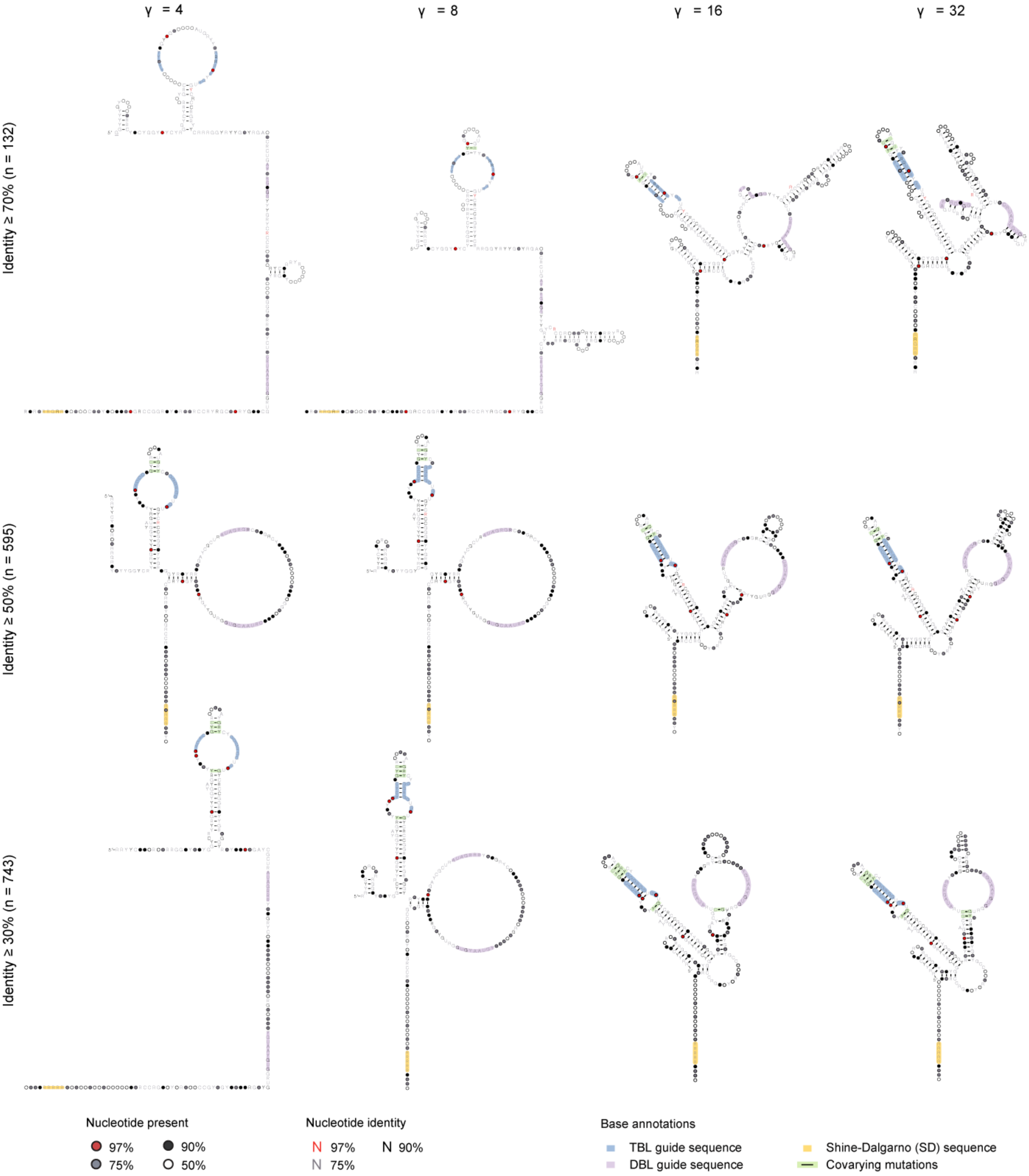


**Supplementary Fig. 9 | Consensus secondary structures of putative LE ncRNA from IS110-related elements.** Elements are grouped by the amino acid sequence identity of their associated recombinases to IS110. Three nested identity groups (≥70%, ≥50% and ≥30%; n = 132, 595 and 743, respectively, including the IS110 reference) are shown from top to bottom. RNA sequences were aligned using MAFFT Q-INS-i, and consensus secondary structures were predicted using ConsAlifold and visualized with R2R. Covarying mutations, target-binding loop (TBL) and donor-binding loop (DBL) guide sequences, and the putative Shine–Dalgarno (SD) sequence are highlighted as indicated.

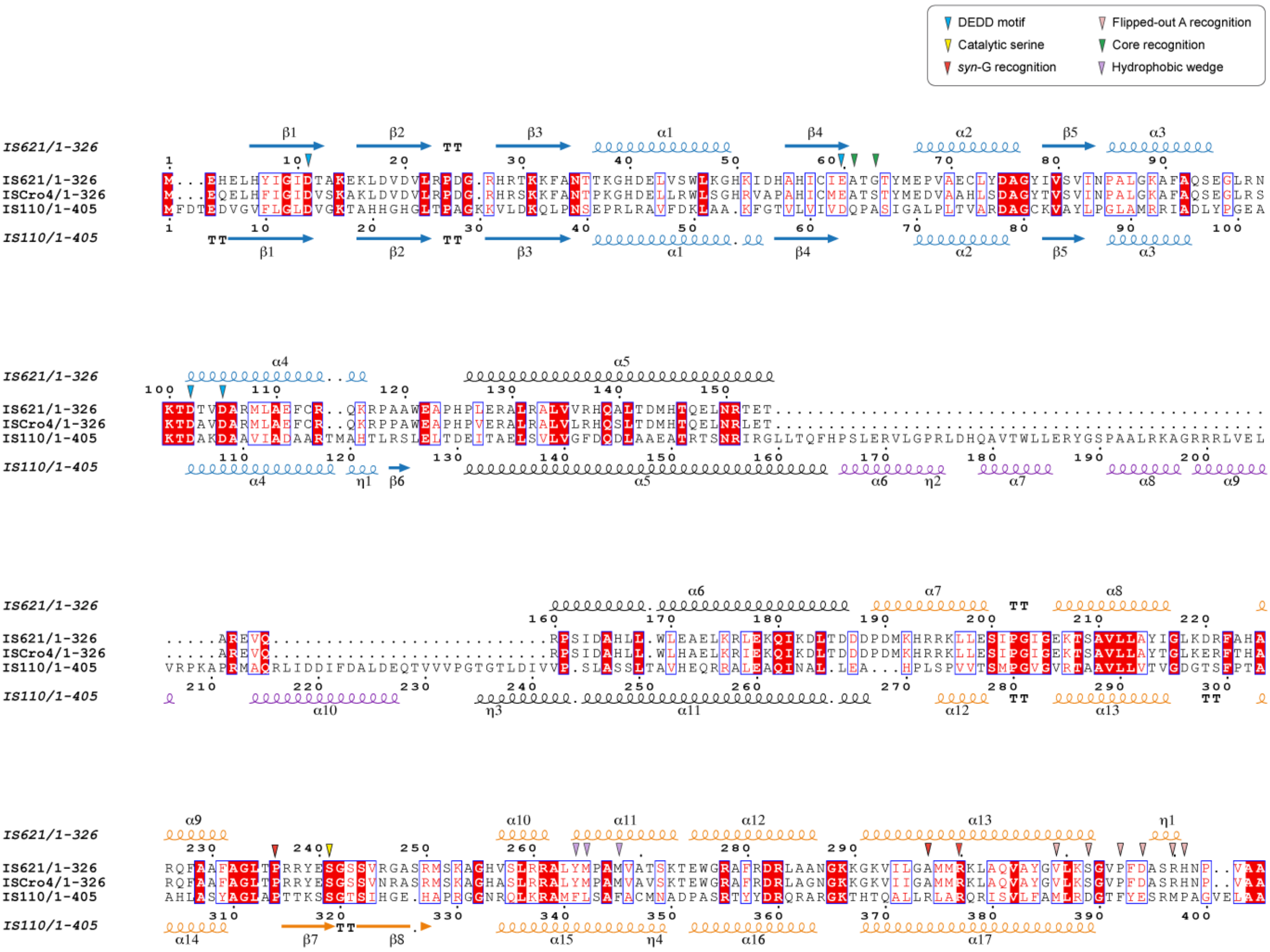



**Supplementary Fig. 10 | Comparative sequence alignments of IS110, IS621 and ISCro4 recombinases.** RuvC (blue), CC (black), IS110 CC-linker (purple) and Tnp (orange). Colored arrowheads indicate previously reported functional residues of IS621.

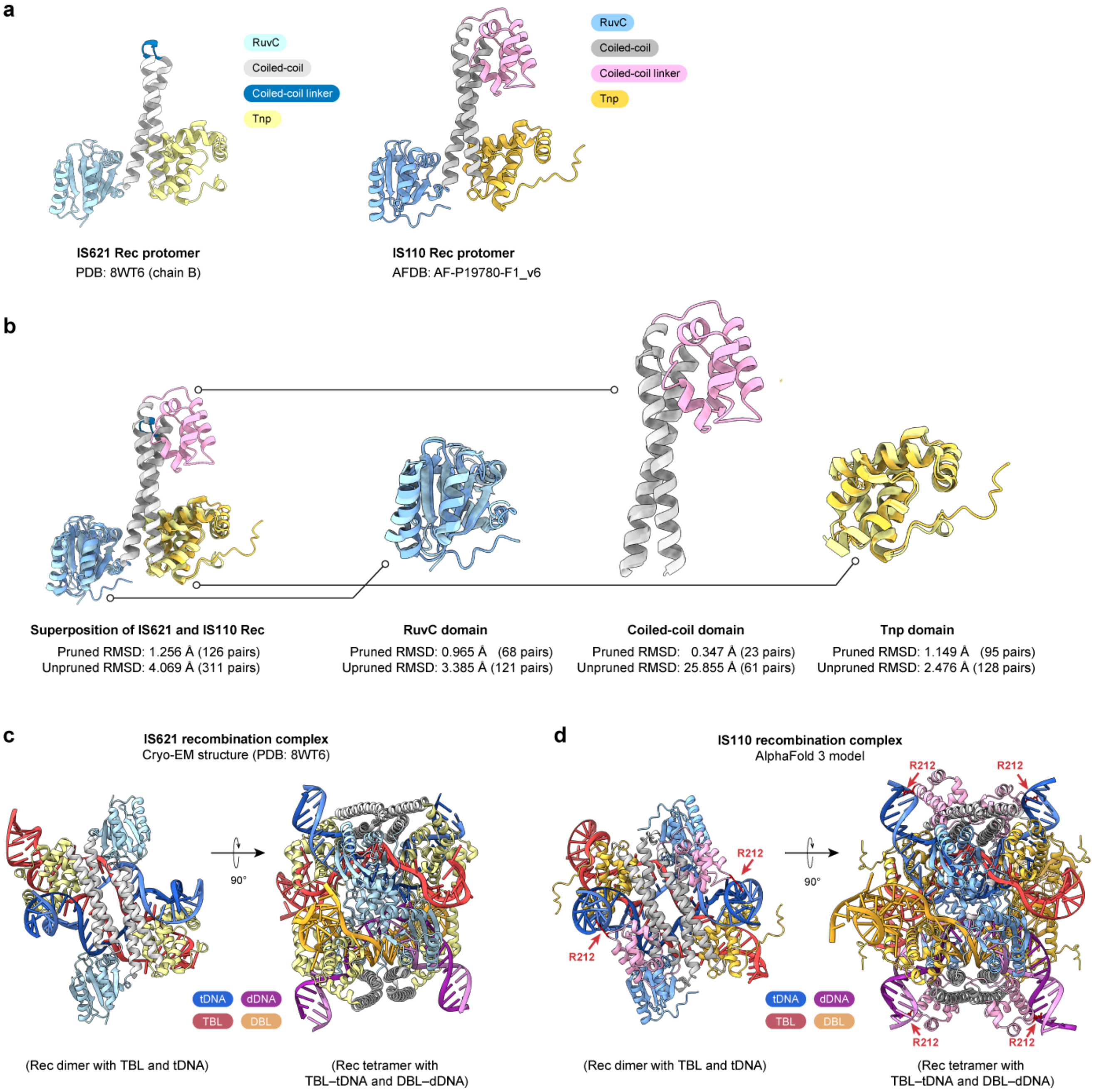



**Supplementary Fig. 11 | Structural comparison of IS621 and IS110 recombinases and bridge recombination complexes.** **a,** Monomeric structures of IS621 and IS110, with the RuvC domain, coiled-coil helices, coiled-coil linker (CC-linker) and Tnp domain coloured as indicated. Residues M1–H3 and N322–A326 of IS621 were not modelled in the cryo-EM structure. **b,** Structural superposition of IS621 and IS110 recombinases and their individual structural regions. RMSD values were calculated using Cα atoms for the retained pairs after iterative pruning and for all initially matched pairs in the final superposition (unpruned). **c,** Cryo-EM structure of the IS621 recombination complex in the pre-strand exchange state (PDB: 8WT6), showing the recombinase dimer with the target-binding loop (TBL) and target DNA (tDNA), and the tetrameric complex additionally containing the donor-binding loop (DBL) and donor DNA (dDNA). **d,** AlphaFold 3 model of the IS110 recombination complex, showing the corresponding dimeric and tetrameric views. The CC-linker residue Arg212 (R212) in each IS110 protomer is shown as red sticks and indicated by red arrows. Nucleic acid components in (c) and (d) are coloured as indicated.

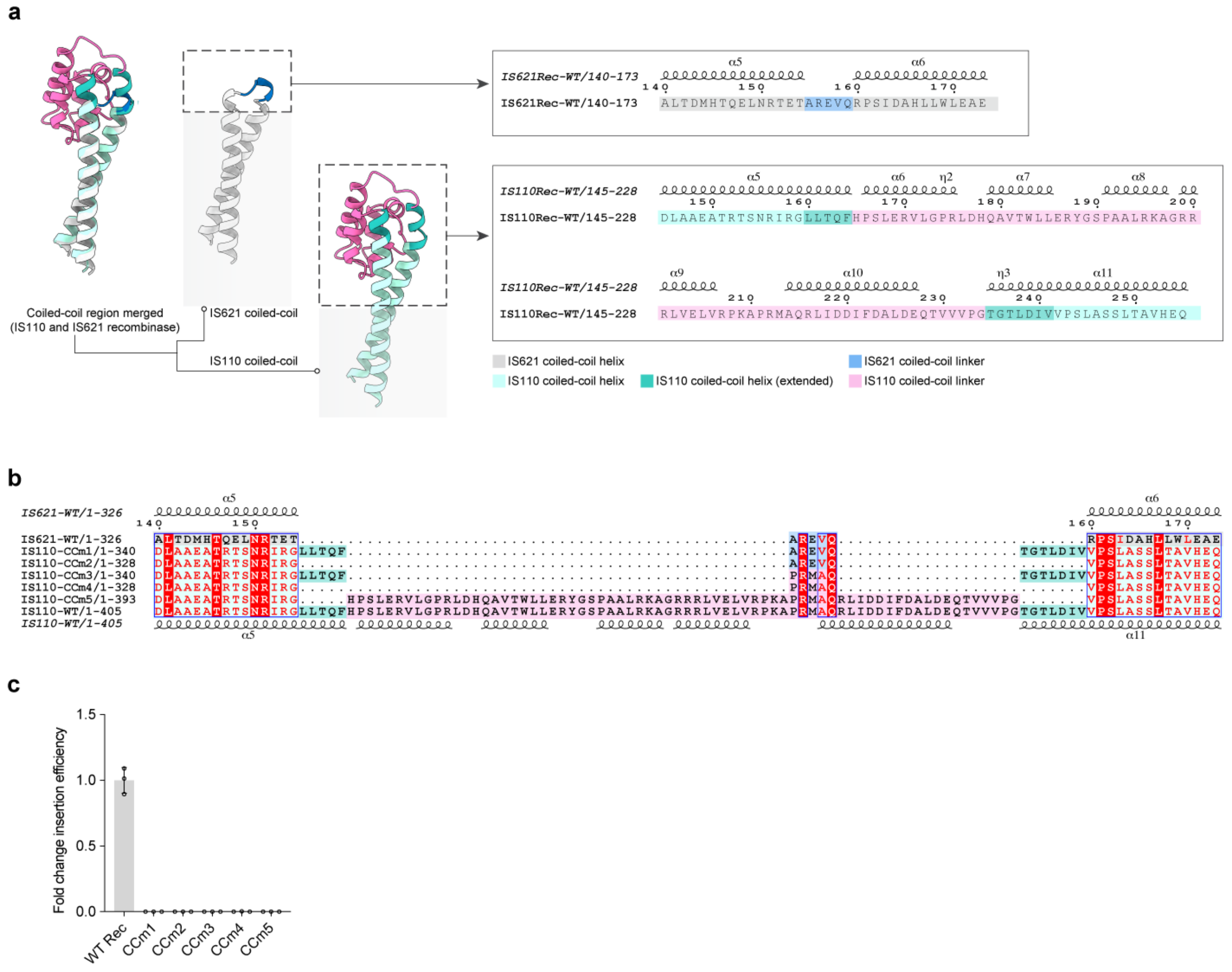


**Supplementary Fig. 12 | Design of IS110 Coiled-coil replacement variants. a**, Structural comparison of the coiled-coil regions of IS621 (cryo-EM structure, PDB: 8WT6) and IS110 (AlphaFold 3 model). The putative coiled-coil helices, their extended segments and the coiled-coil linkers (CC-linkers) are coloured as indicated. The corresponding amino acid sequences and secondary structure elements are displayed on the right using ESPript, with background colours matching the structural representations. **b**, Design of five CC replacement variants (IS110-CCm1–CCm5) based on wild-type IS110. Amino acid sequence alignment of the designed variants and wild-type IS621 and IS110 recombinases. **c**, Effects of CC-linker truncations on insertion activity. Data are mean ± s.d.

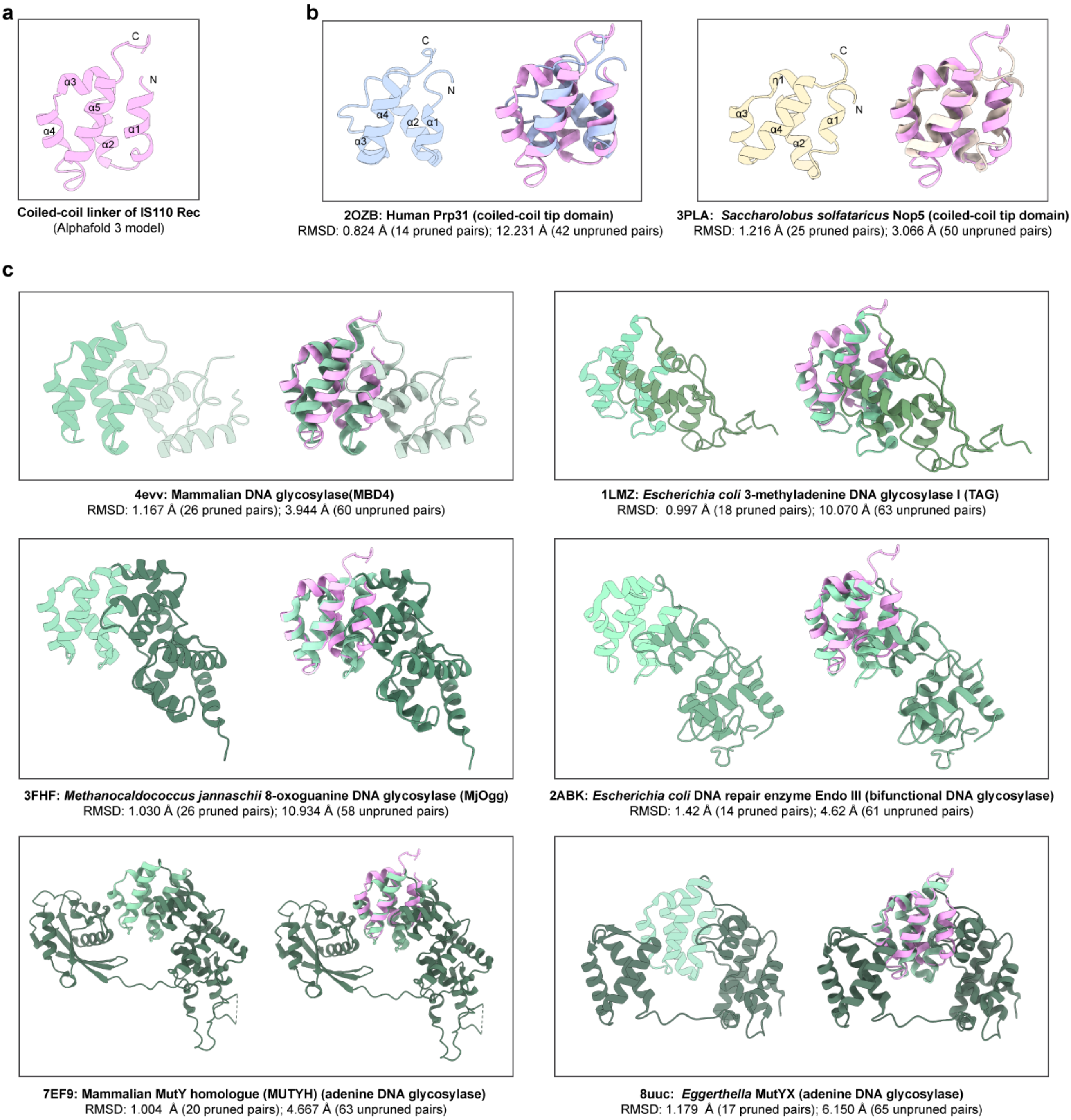


**Supplementary Fig. 13 | Structural comparison of the IS110 CC-linker with similar regions of proteins from other families.** **a**, AlphaFold 3-predicted structure of the CC-linker of IS110 recombinase. **b**, Structural superpositions of the IS110 CC-linker (pink) with the coiled-coil tips of human Prp31 (PDB: 2OZB) and archaeal Nop5 (PDB: 3PLA). **c**, Structural superpositions of the IS110 CC-linker with selected DNA glycosylases (MBD4, TAG, MjOgg, Endo III, MUTYH and MutYX), with the compared regions highlighted in light green.

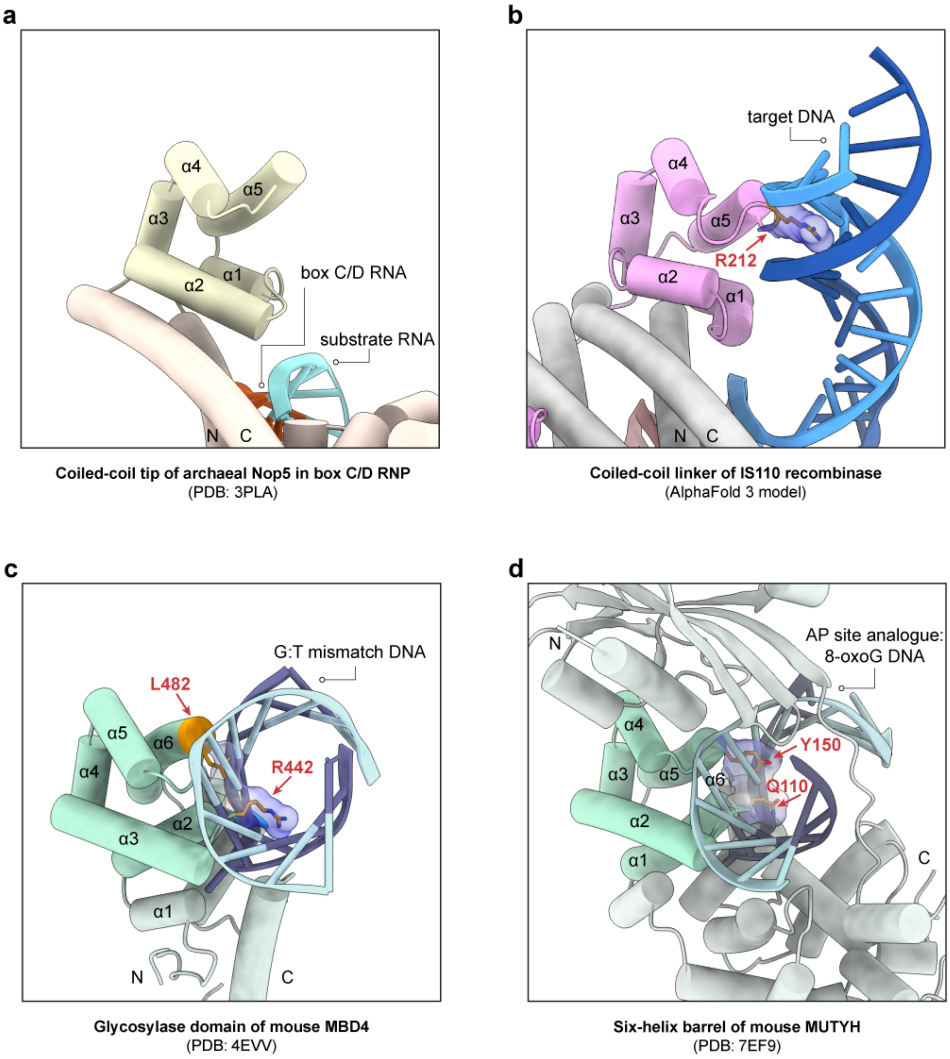



**Supplementary Fig. 14 | Comparison of the IS110 CC-linker and other helical architectures in relation to nucleic acids.** Selected α-helices are numbered. Residues implicated in DNA interactions are labelled in red, with the interaction of IS110 R212 inferred from the predicted structure.

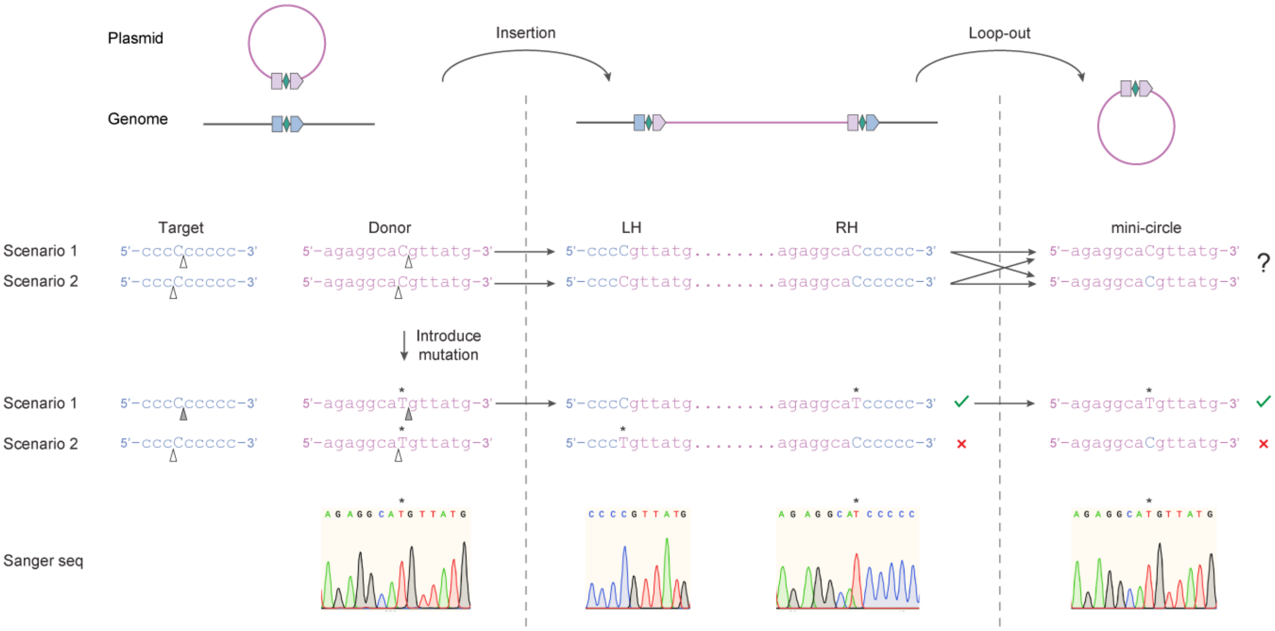


**Supplementary Fig. 15 | Determination of IS110 cleavage site by mutated donor core.** Alternative cleavage models are shown for IS110 insertion and loop-out. The two scenarios are indistinguishable with the native substrates because cleavage before or after the core C generates identical insertion-junction sequences, and the core C in the regenerated donor may be derived from either the left or right half-site. The donor core C was therefore replaced with T. Sanger sequencing revealed that the introduced T was retained in the right half-site but not in the left half-site after insertion, and was also included in the regenerated donor, supporting cleavage after the core nucleotide position.

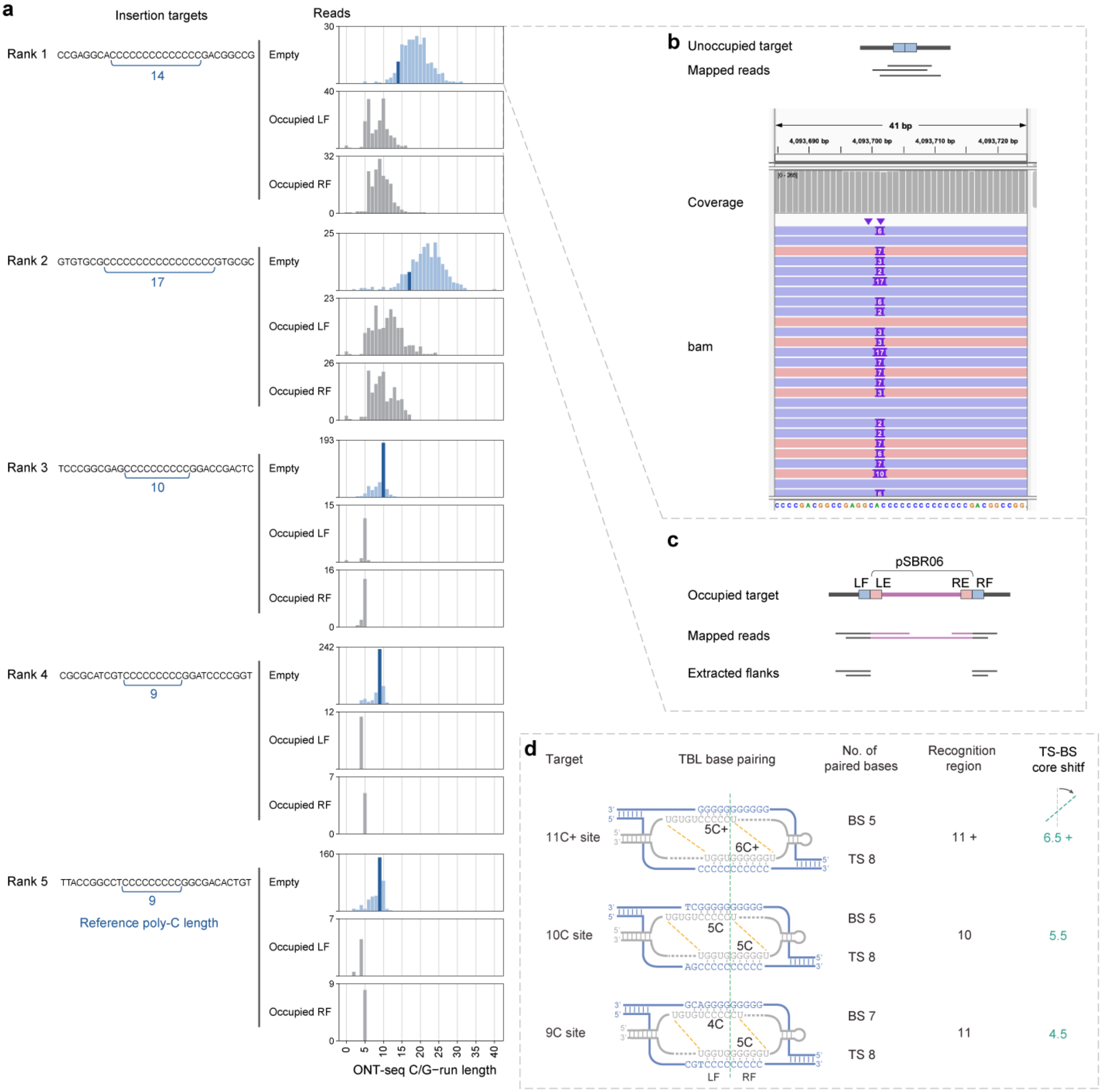



**Supplementary Fig. 16 | Alternative base pairing registers between TBL and poly-C targets. a**, Poly-C tract-length distributions at the five highest-ranked genomic insertion targets of pSBR06. Each target is shown in three panels representing the empty site, the occupied left-flank (LF) junction and the occupied right-flank (RF) junction. In each column plot, the x axis indicates the G/C homopolymer length inferred from ONT sequencing reads, and the y axis indicates the read count. **b**, Representative alignments of reads spanning an unoccupied target, illustrating poly-C tract-length variation at the empty site. **c**, Schematic workflow for analysing poly-C tract lengths at occupied targets. Plasmid-derived sequence was removed from insertion reads, and the terminal cytosines in the genomic flanks were counted. **d**, Proposed TBL-target pairing registers at 9C, 10C and >11C targets. The vertical dashed green line indicates the plasmid insertion site and divides the target DNA into left and right segments. The inferred configurations were L4 + R5 at the 9C target, L5 + R5 at the 10C target and L>5 + R>6 at >11C targets. LTG and RTG pairing registers were assigned according to the numbers of cytosines detected at the LF and RF junctions, respectively. The numbers of paired nucleotides were calculated separately for bottom-strand (BS) and top-strand (TS). The dashed yellow lines connects loop nucleotides immediately adjacent to stem. Projected DNA core position shift was calculated as the change in the projected TS and BS core positions on a common reference plane between DNA core alignment (green dash) and bRNA stem alignment (black dash). Of note that ONT-derived homopolymer lengths are presented to show relative tract-length variation rather than precise absolute lengths.

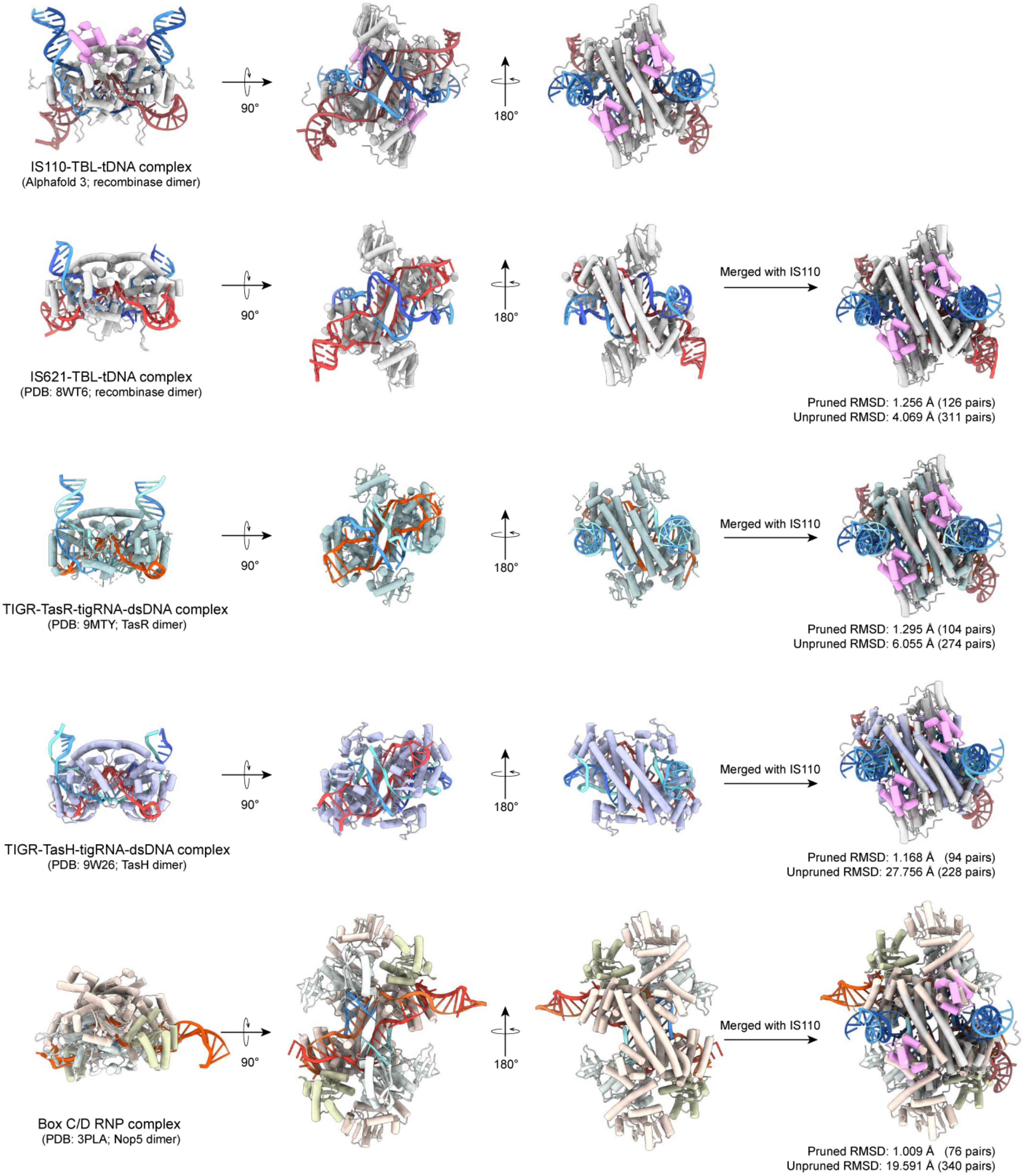


**Supplementary Fig. 17 | Structural comparison of the IS110–TBL–tDNA complex with related RNA-guided complexes.** The AlphaFold3-predicted IS110 complex is compared with IS621, TIGR–TasR, TIGR–TasH and box C/D RNP complexes in three orientations. Structural superpositions with IS110 and corresponding RMSD values before and after pruning are shown. Guide RNA, red; substrate DNA or RNA, blue, with the top strand in light blue and the bottom strand in dark blue; IS110 CC-linker, pink.

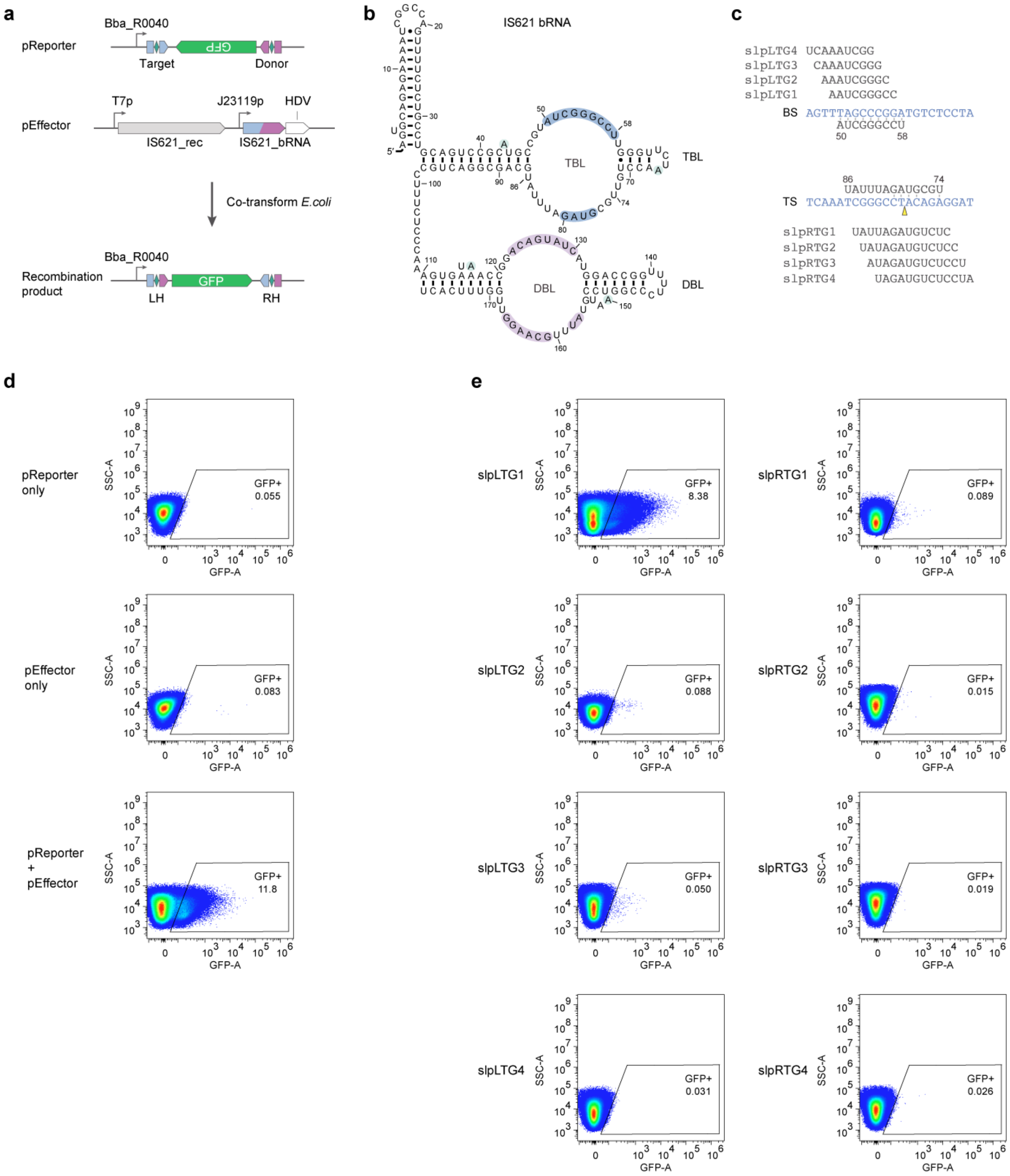


**Supplementary Fig. 18 | IS621-mediated GFP inversion in *E. coli*.** **a**, Schematic of the GFP inversion assay. **b**, Full-length IS621 bRNA sequence numbered from 1 to 177. The target guide regions (LTG and RTG) and donor guide regions (LDG and RDG) are shaded in blue and purple, respectively. **c**, Schematic of TBL guide slippage designs. Target DNA sequences are shown in blue. The bRNA regions corresponding to nucleotides 50–58 and 74–86 are shown for all designs. **d**, Flow cytometry plots of cells carrying pReporter alone, pEffector alone or both plasmids with the wild-type bRNA (positive control). **e**, Flow cytometry plots for the TBL-target slippage designs.

**a**

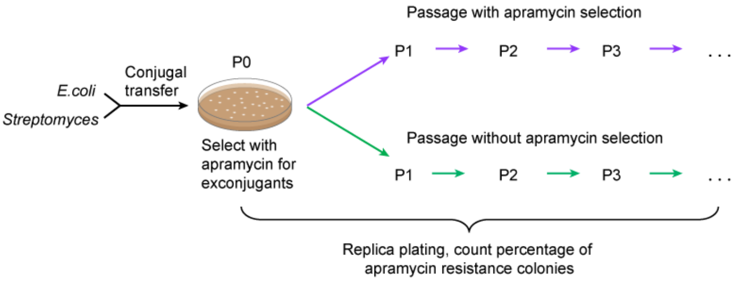



**b**

| Plasmid | Description |
| --- | --- |
| pSBR06 | Integrated by *in-cis* IS110, non-replicating |
| pSBR44b | Integrated by *in-trans* IS110, non-replicating |
| pSET152 | Integrated by φC31 *attP-int*, non-replicating |
| pYH7 | pIJ101 replicon, self-replicating, multicopy |
| pGM1190 | pSG5 replicon, self-replicating, multicopy, temperature sensitive |

**c**

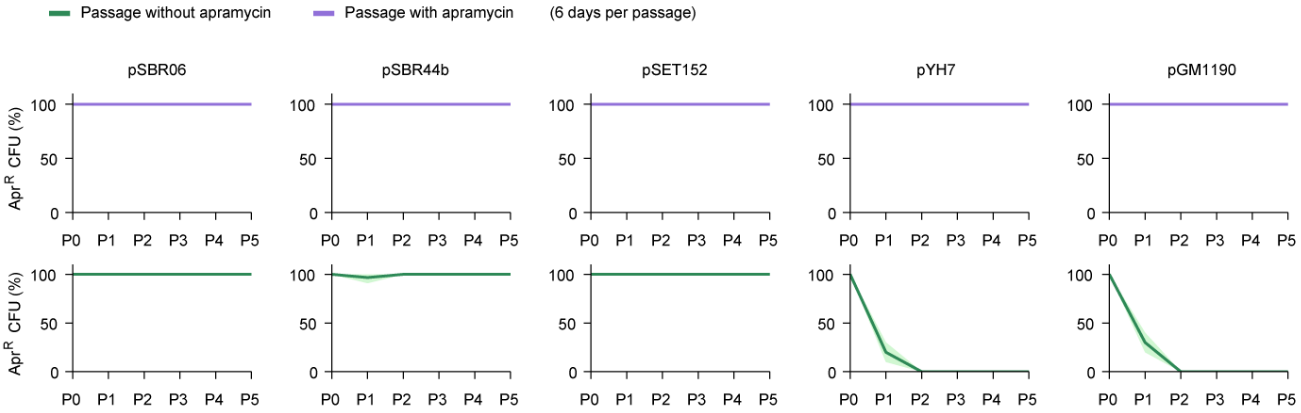



**Supplementary Fig. 19 | Plasmid loss during serial passage.** **a**, Experimental workflow. **b**, Properties of the plasmids tested in the assay. **c**, Percentage of apramycin-resistant colonies with or without continuous apramycin selection. Lines and shaded regions indicate the mean ± s.d. of three independent biological replicates; ten colonies were examined per replicate at each passage.

**a**

| Strain | Representative product or platform | Product class and application |
| --- | --- | --- |
| *Streptomyces lividans* TK24 | Heterologous expression host | Natural-product discovery and pathway engineering |
| *Streptomyces albidoflavus* J1074 | Heterologous expression host | Natural-product discovery and pathway engineering |
| *Streptomyces hygroscopicus* subsp. *jinggangensis* 5008 | Validamycin A | Aminocyclitol; agricultural fungicide |
| *Streptomyces avermitilis* MA-4680 | Avermectins | Macrocyclic lactones; antiparasitic agents |
| *Saccharopolyspora erythraea* NRRL 2338 | Erythromycin | Macrolide antibiotic; antibacterial agent |
| *Saccharopolyspora spinosa* NRRL 18395 | Spinosyns | Macrolide insecticides |

**b**

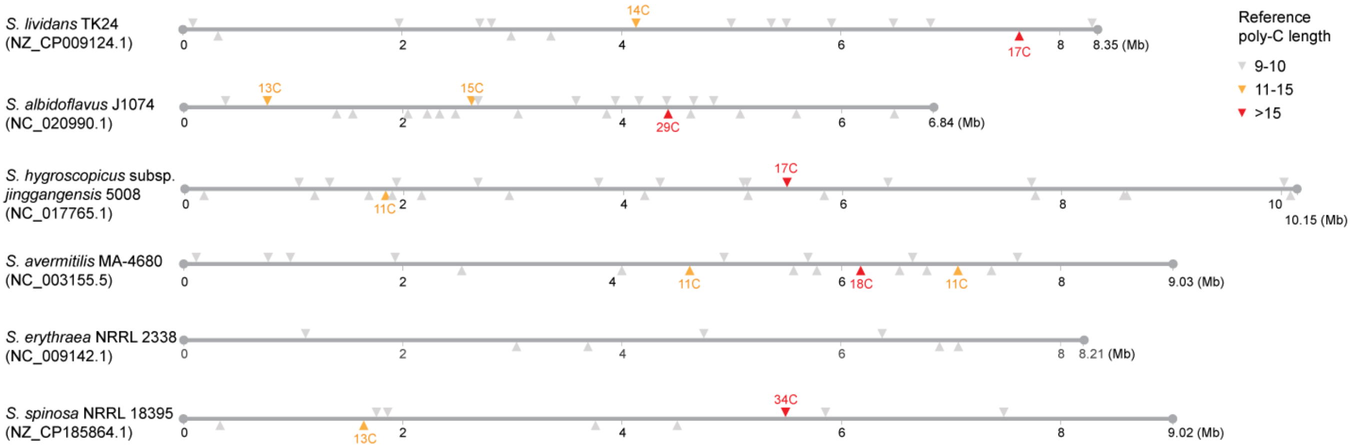


**c**

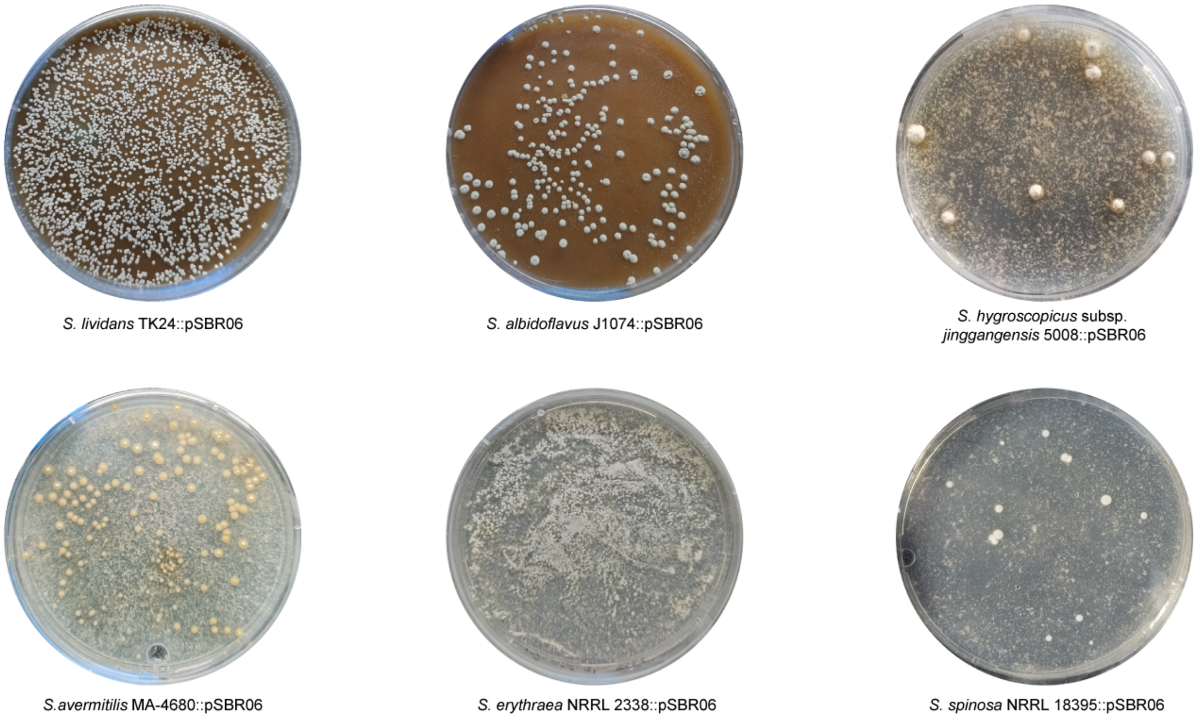


**Supplementary Fig. 20 | IS110-mediated integration across diverse actinomycete hosts.** **a**, Representative products or biotechnological uses of the tested strains. **b**, Genomic distribution of poly-C tracts in each strain. **c**, Conjugation plates showing apramycin-resistant exconjugants obtained with pSBR06.

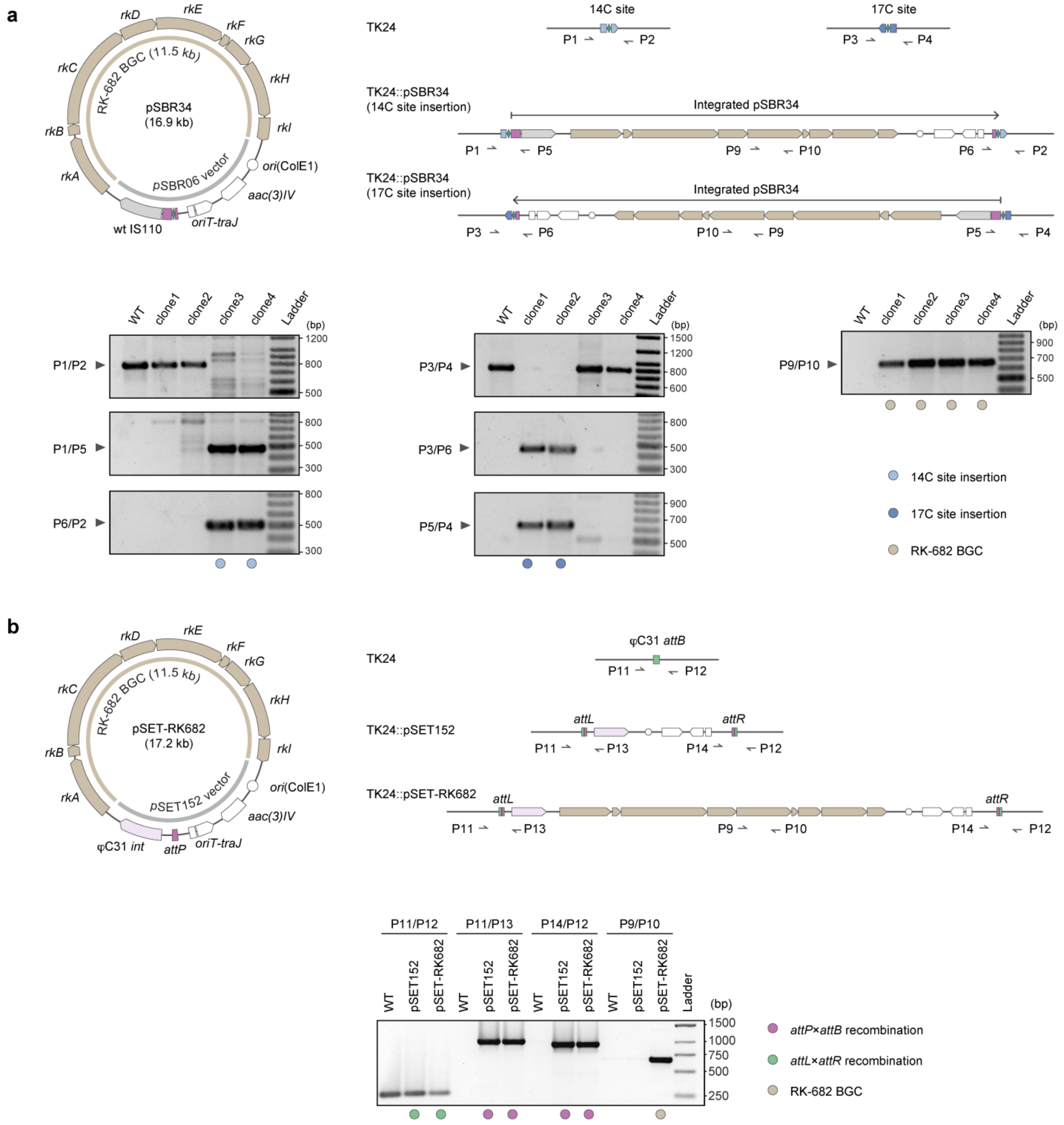


**Supplementary Fig. 21 | Genotyping of IS110- and φC31-*attP*/*attB*-mediated RK-682 BGC delivery.** **a**, Plasmid map of pSBR34 (pSBR06 carrying the RK-682 BGC) and primer design for PCR genotyping of TK24::pSBR34. Single insertions at either the nominal 14C or 17C sites were detected, while no dual-target integrants were recovered among the isolated colonies. Empty-target amplicons were not detected after pSBR34 integration, supporting complete occupancy of the target site after pSBR34 insertion. **b**, Plasmid map of pSET-RK682 (pSET152 carrying the RK-682 BGC) and primer design for PCR genotyping of TK24::pSET152 and TK24::pSET-RK682. The genomic φC31 *attB* site remained detectable by non-quantitative amplification in both pSET152 and pSET-RK682 integrants, although no loss of apramycin resistance from TK24::pSET152 was detected during serial passage, consistent with previously reported low-frequency *attL* × *attR* recombination.

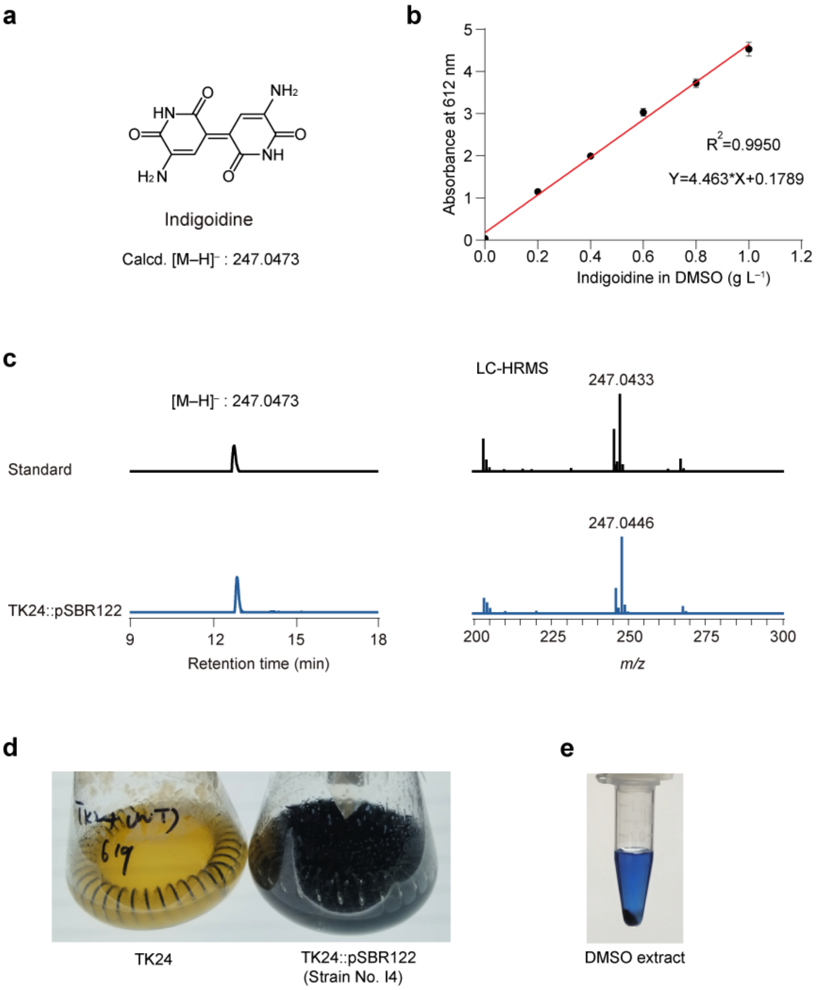



**Supplementary Fig. 22 | Characterization of indigoidine. a**, Chemical structure of indigoidine. **b**, Standard curve of authentic indigoidine (Cas no. 2435-59-8) dissolved in DMSO. **c**, LC-HRMS analysis of authentic indigoidine and DMSO extract of TK24::*indC* mycelia. **d**, Representative photograph of shake-flask cultures of wild-type TK24 and TK24::*indC*. **e**, Representative photograph of DMSO extract of indigoidine from mycelia.

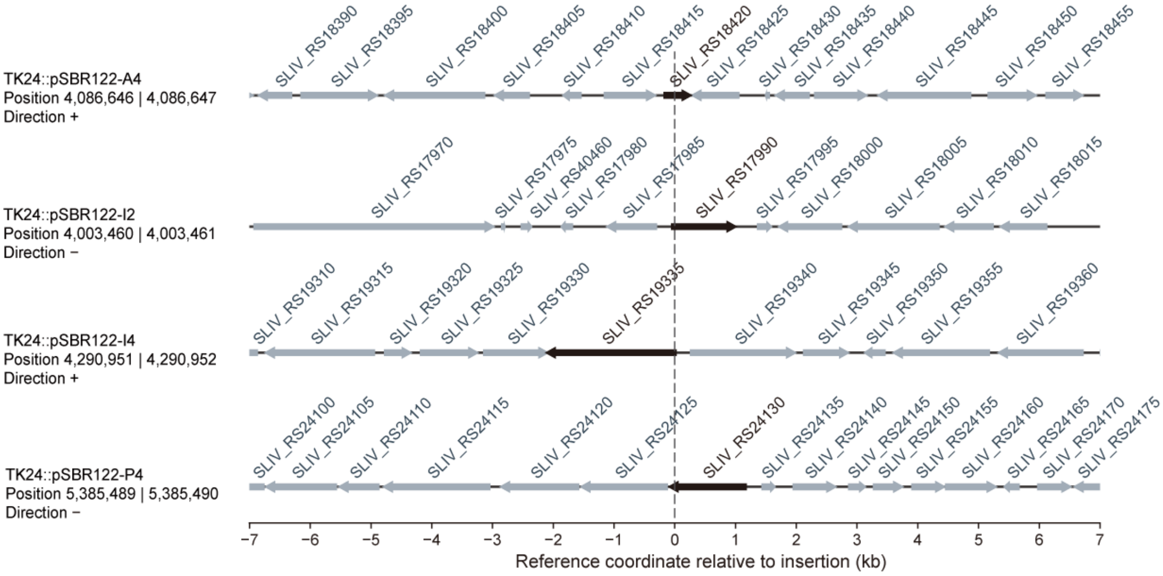



**Supplementary Fig. 23 | WGS-defined genomic insertion sites in TK24::pSBR122 strains.** Genomic regions surrounding the pSBR122 insertion sites in the three highest-producing isolates (A4, I2 and I4) and the lowest-producing isolate (P4, No. 191) are shown. TK24 reference genome NZ_CP009124.1. Vertical dashed lines (position 0) indicate insertion sites, black arrows indicate disrupted genes: SLIV_RS18420 (hypothetical protein), SLIV_RS17990 (Leu/Phe/Val dehydrogenase), SLIV_RS19335 (ATP-binding SpoIIE-family protein phosphatase) and SLIV_RS24130 (glycosyltransferase), respectively. Inserted pSBR122 are not shown to scale.

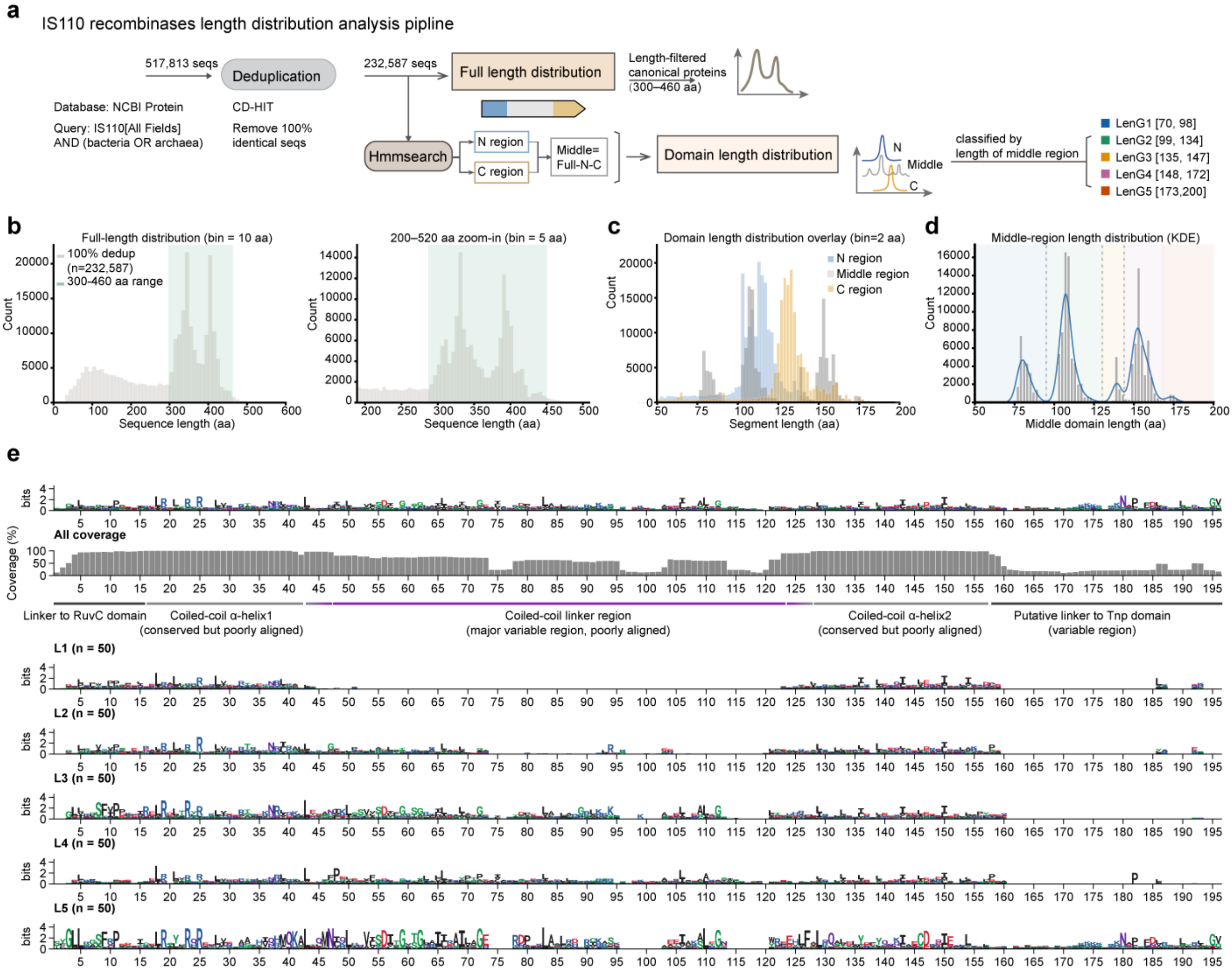


**Supplementary Fig. 24 | Length distributions and sequence conservation of IS110 family recombinases.** **a**, Workflow for analyzing protein and regional length distributions. **b**, Full-length protein length distribution in the nr100 sequence collection ($n = 232{,}587$). Left, gray histogram with a bin width of 10 aa; the 300–460-aa interval is highlighted in light green. Right, an enlarged view of the 200–520-aa interval with a bin width of 5 aa. **c**, Overlaid length-distribution histograms for the N-terminal RuvC domain (blue), C-terminal Tnp domain (orange), and middle region (gray), with a bin width of 2 aa. **d**, Middle-region length distribution shown as a gray histogram (bin width, 2 aa) with an overlaid kernel density estimation (KDE) curve in blue. **e**, Cross-group sequence conservation in a joint alignment of 250 middle-region sequences, comprising 50 sampled representatives from each length group. The upper logo summarizes all 250 sequences, and the accompanying coverage track shows the percentage of non-gap residues at each alignment position. Putative structural regions are annotated beneath the coverage track. The five lower logos represent group-specific subalignments extracted from the joint alignment without realignment, ordered from LenG1 to LenG5 by increasing middle-region length. All logos share the columns retained at ≥10% non-gap coverage in the combined alignment.

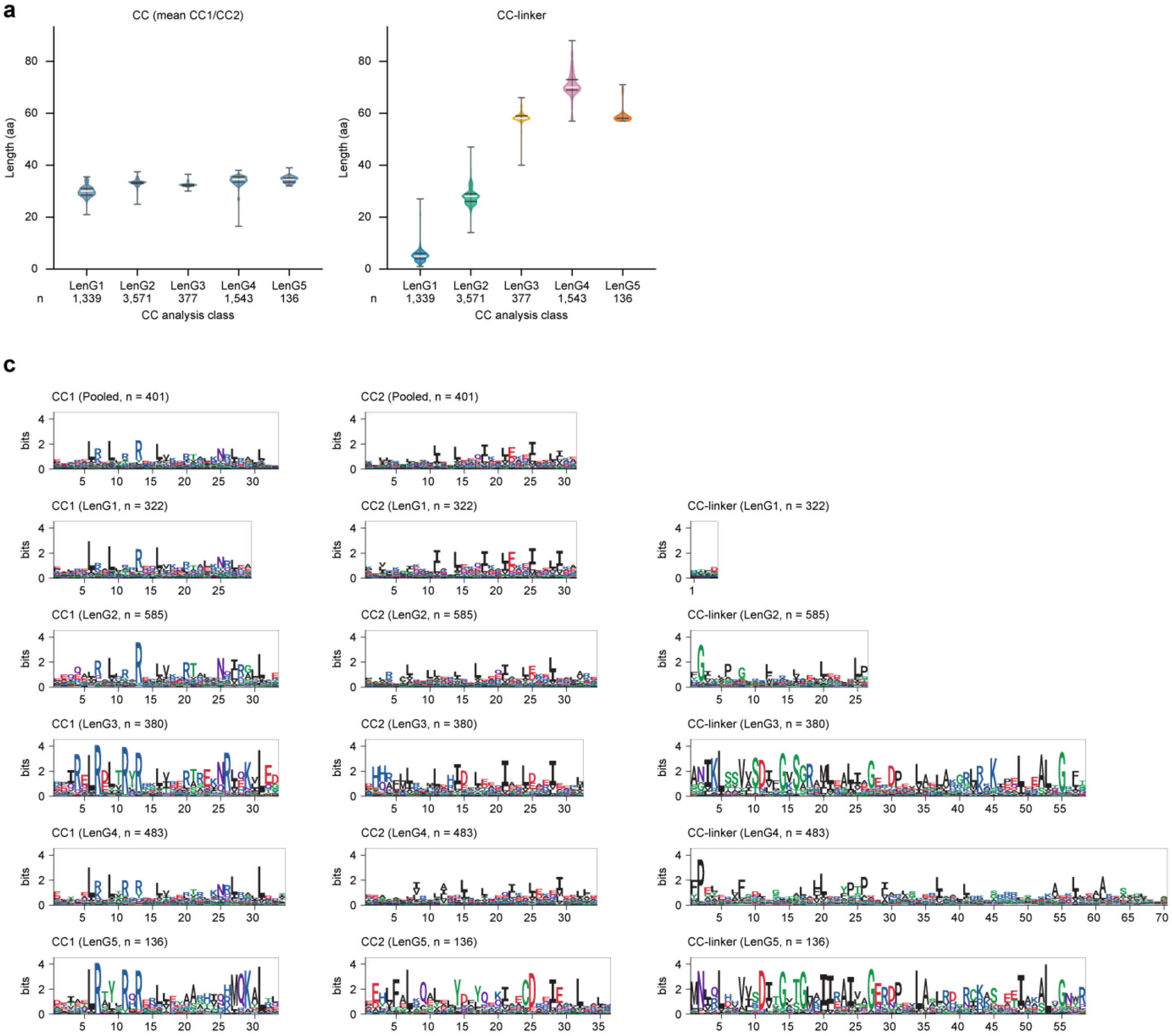


**Supplementary Fig. 25 | Length variation and sequence conservation of coiled-coil helices and CC-linkers across middle-region length groups. a,** Length distributions of coiled-coil helices (CC, mean length of CC1 and CC2 per recombinase) and CC-linkers across LenG1–LenG5. Sample sizes are indicated below each group. **b,** Sequence logos of CC1, CC2 and CC-linkers. The top row shows CC1 and CC2 for the pooled representative set, and the subsequent rows show group-specific sequence logos for LenG1–LenG5. Sequence representatives were selected based on the complete CC1–CC-linker–CC2 region, as described in Methods. Only alignment columns with ≥50% non-gap coverage are displayed.

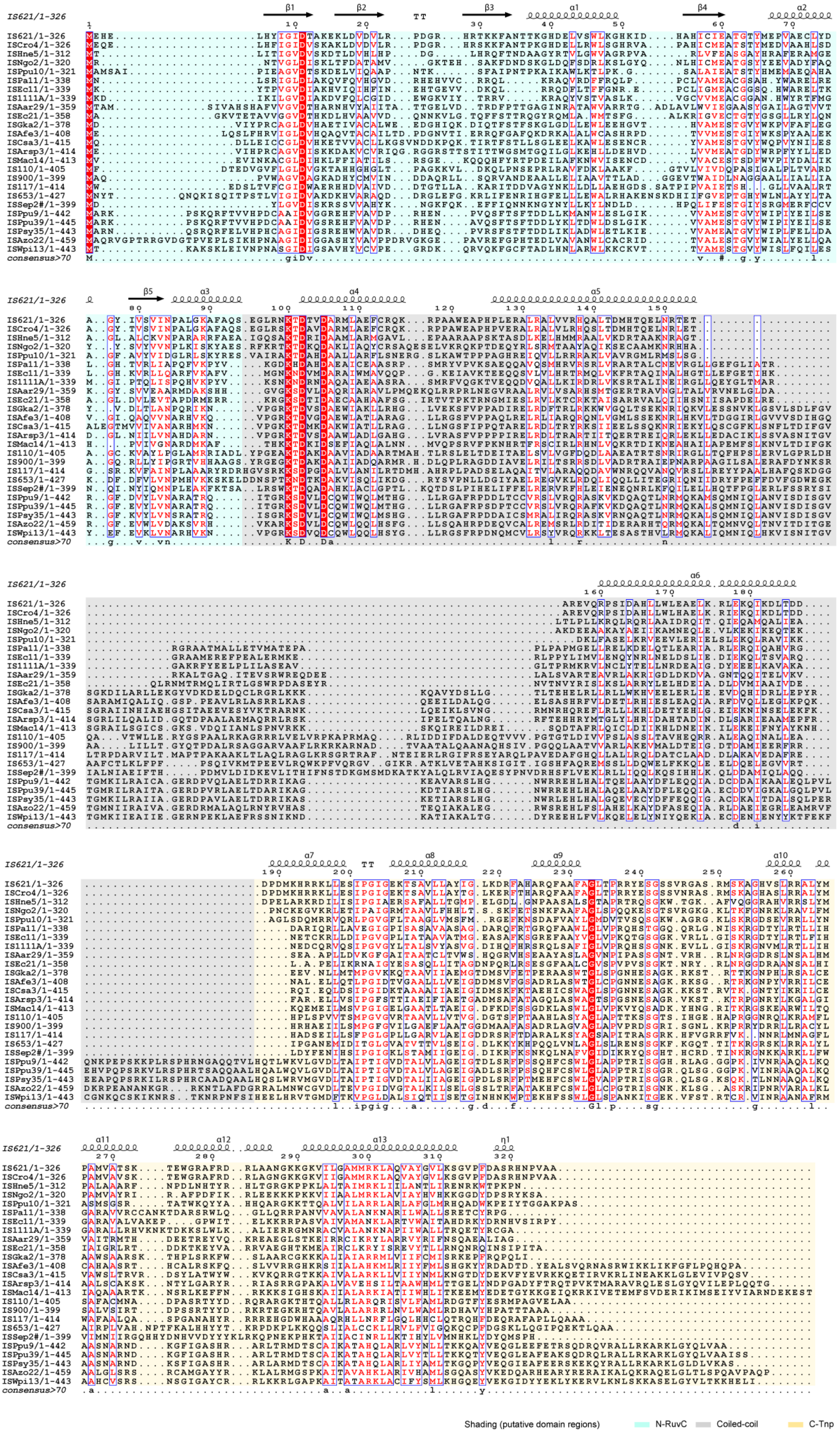



**Supplementary Fig. 26 | Multiple sequence alignment of representative IS110 family recombinases.** Full-length amino acid sequences of representative IS110 family recombinases were aligned using MAFFT (E-INS-i), and the alignment was visualized using ESPript 3 (similarity colouring, %Equivalent; colour scheme, Normal). Secondary structure elements of IS621, derived from its cryo-EM structure (PDB: 8WT6), are displayed above the alignment.

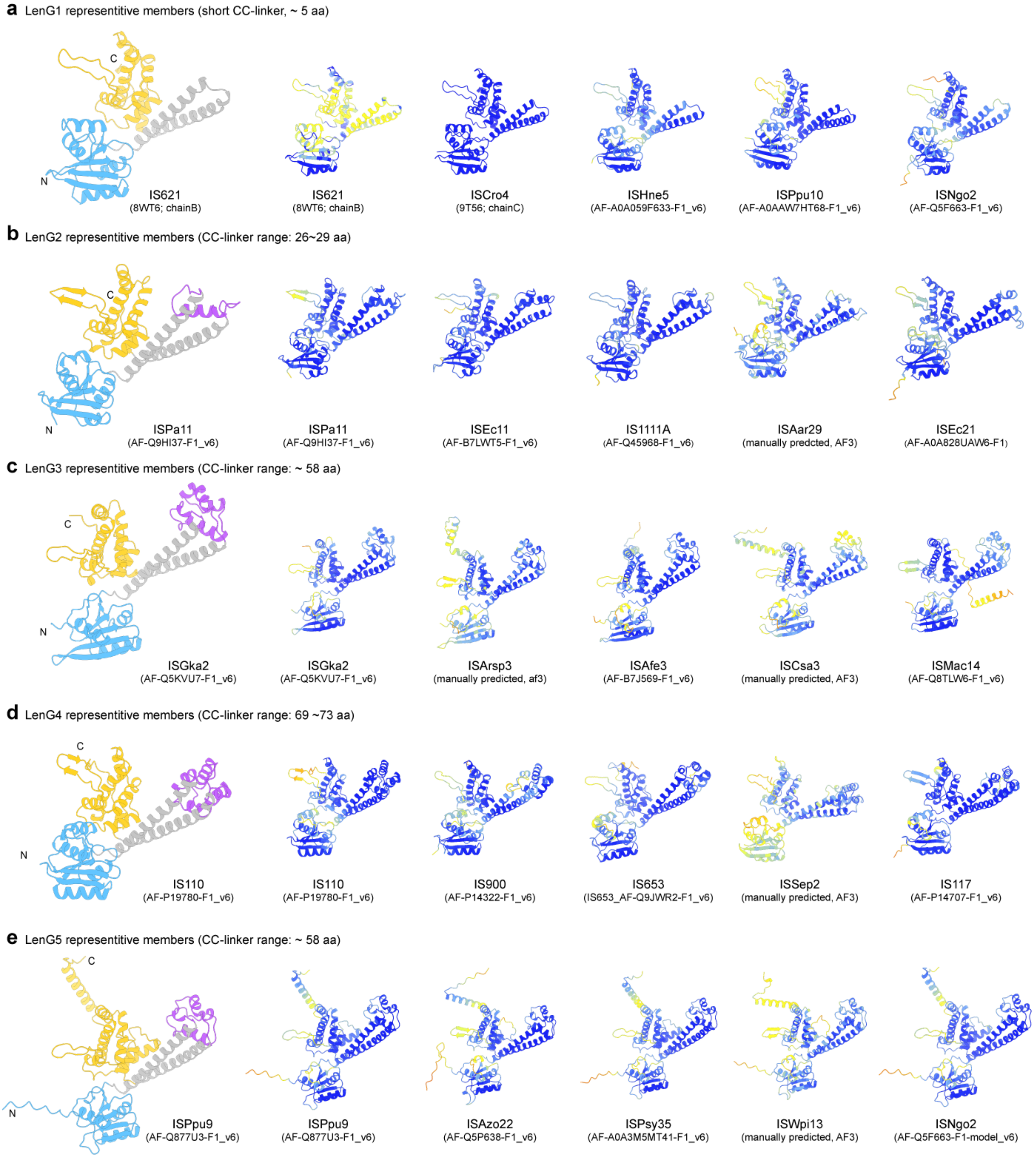


**Supplementary Fig. 27 | Representative structures of IS110 family recombinases. a–e,** Three-dimensional structures of representative recombinases from LenG1–LenG5, respectively, with five representatives per group. Left, domain-coloured structures highlighting N-RuvC (blue), coiled-coil helices (grey), CC-linker (purple) and C-Tnp (yellow). Right, corresponding representative protomers coloured according to the B-factor field. Experimentally determined structures of IS621 (PDB: 8WT6) and ISCro4 (PDB: 9T56) were obtained from the PDB; the remaining structures were retrieved from AFDB v6 or predicted using AlphaFold 3.

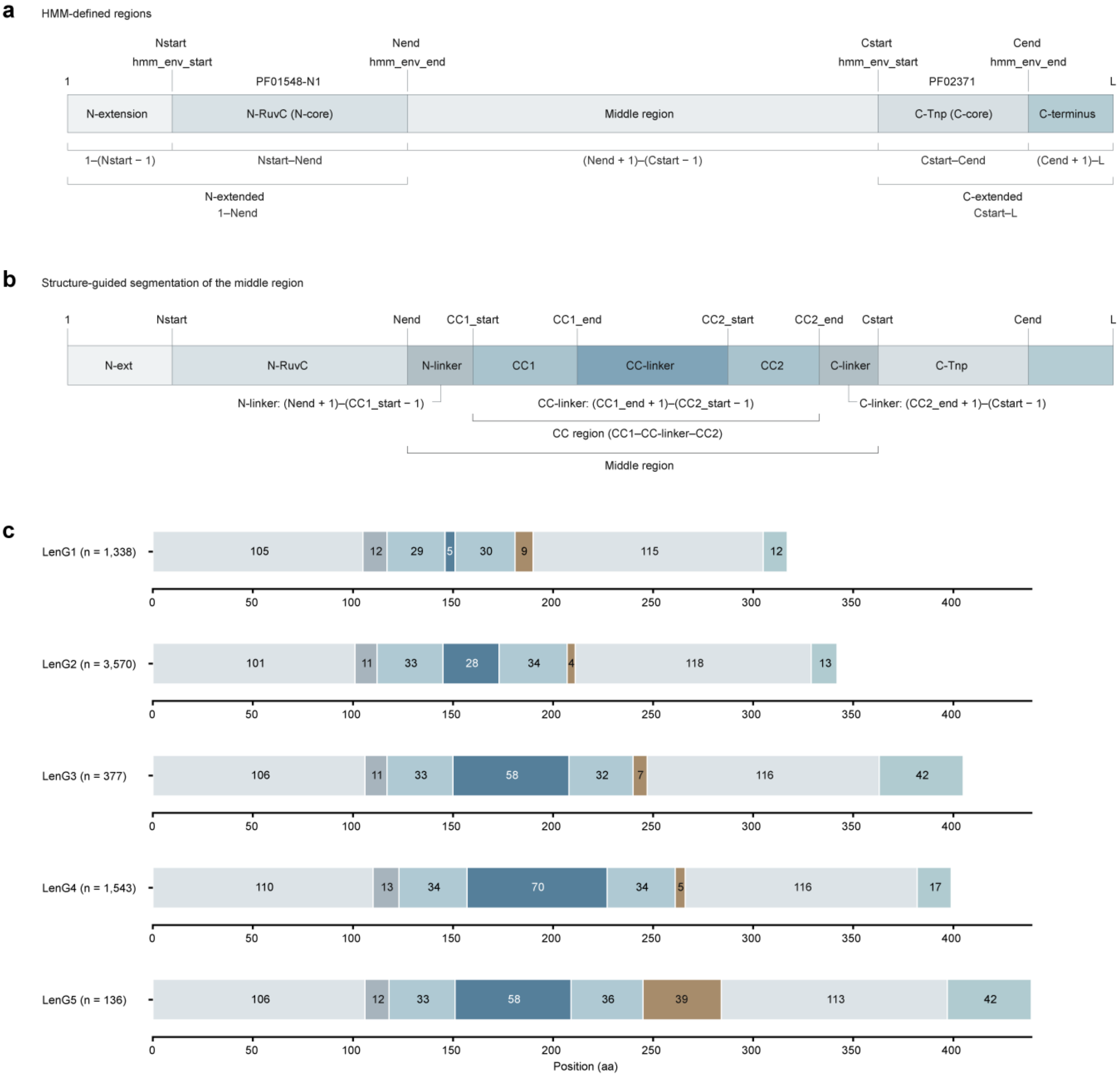



**Supplementary Fig. 28 | Regional architectural variation across IS110 recombinase length groups.** **a,** Definition of protein regions using the envelope coordinates of the PF01548-derived and PF02371 profile HMMs. Core and extended regions are indicated separately. **b,** Structure-guided segmentation of the middle region into two coiled-coil helices (CC1 and CC2), the intervening CC-linker and the flanking N- and C-linkers. N-ext, N-terminal extension; $L$, full-length protein length. All coordinates are inclusive, and schematics in **a** and **b** are not drawn to scale. **c,** Comparison of regional lengths across the five middle-region length groups (LenG1–LenG5). Numbers within segments indicate regional lengths in amino acids, and $n$ denotes the number of recombinases analysed in each group.

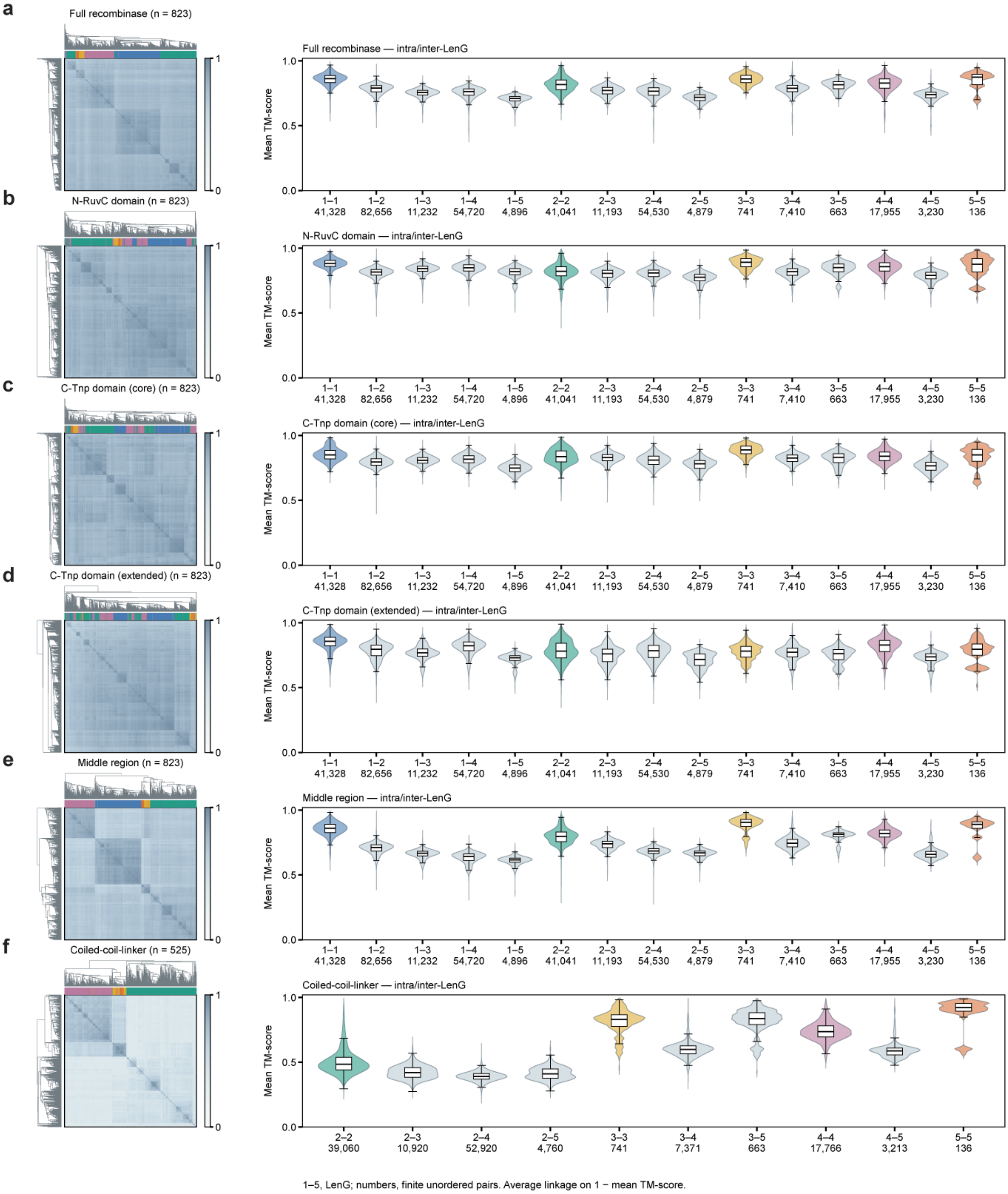



**Supplementary Fig. 29 | Regional structural similarity of IS110 recombinases within and between length groups. a–f,** Pairwise TM-score heatmaps with UPGMA dendrograms (left) and distributions of intra- and inter-LenG mean TM-scores (right) for the full-length recombinase (**a**), N-RuvC domain (**b**), C-Tnp domain (core) (**c**), C-Tnp domain (extended) (**d**), middle region (**e**) and CC-linker (**f**). Hierarchical clustering was performed independently for each region using average linkage on 1 − mean TM-score. Coloured strips indicate middle-region length groups (LenG1–LenG5). Embedded box plots indicate the median and interquartile range. Numbers below the horizontal axes denote the numbers of unique unordered structure pairs. Each analysis included 823 structures, except for the CC-linker (n = 525).

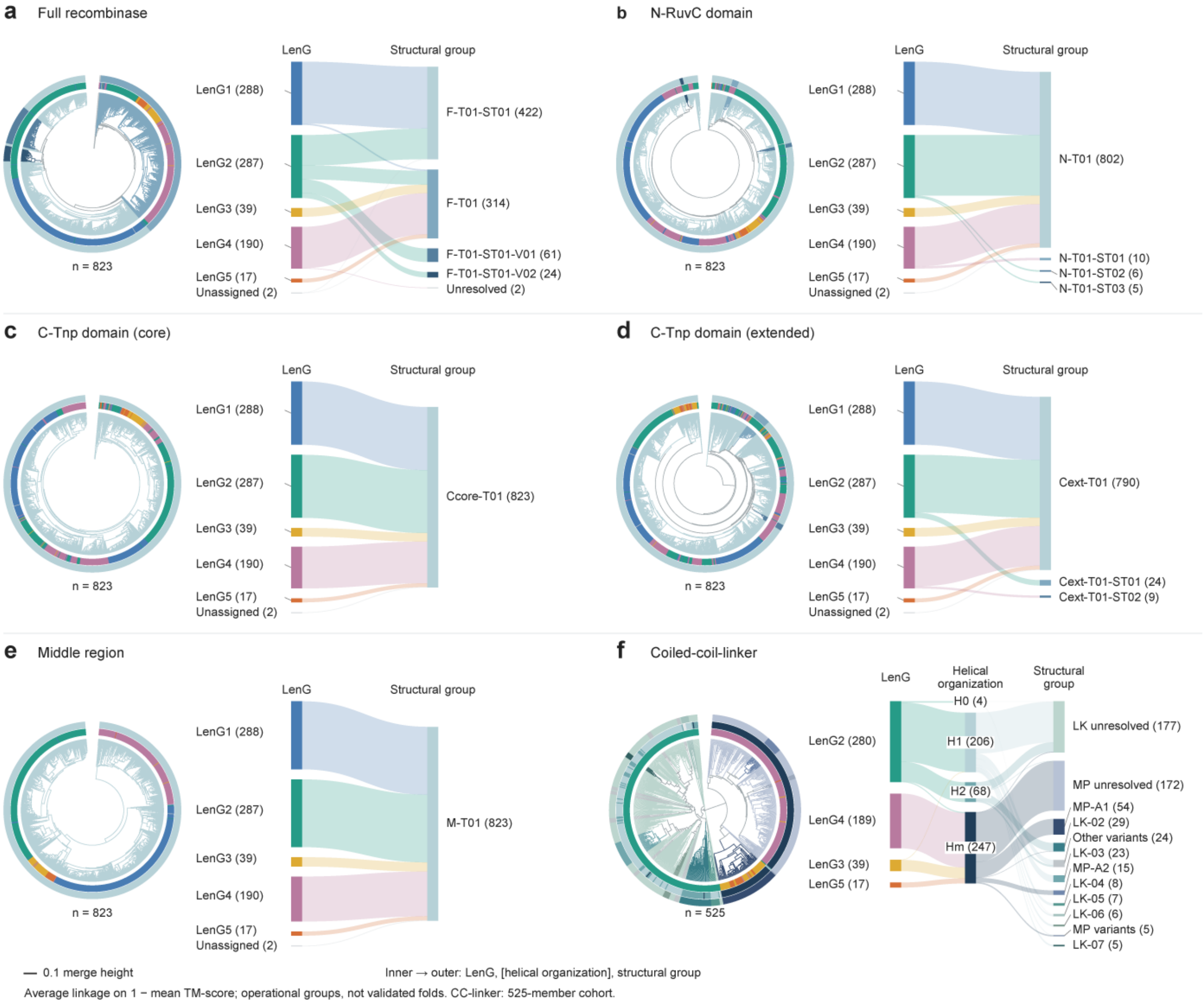



**Supplementary Fig. 30 | Regional structural similarity and diversification of IS110 recombinases. a–f,** Circular UPGMA dendrograms and alluvial diagrams for the full recombinase (**a**), N-terminal RuvC domain (**b**), C-terminal Tnp core (**c**), extended C-terminal Tnp region (**d**), middle region (**e**) and CC-linker (**f**). Dendrograms were constructed by average-linkage clustering using 1 − mean pairwise TM-score as the structural dissimilarity metric. Concentric annotation rings indicate length group (LenG), helical organization (for the CC-linker only) and structural group, from the inside out. Alluvial diagrams show the correspondence between these classifications, with flow widths proportional to the number of members. Panels **a–e** include 823 recombinases, whereas panel **f** comprises 525 members eligible for CC-linker structural analysis. Structural groups represent operational similarity-based assignments rather than independently validated folds. Scale bar, 0.1 merge height.

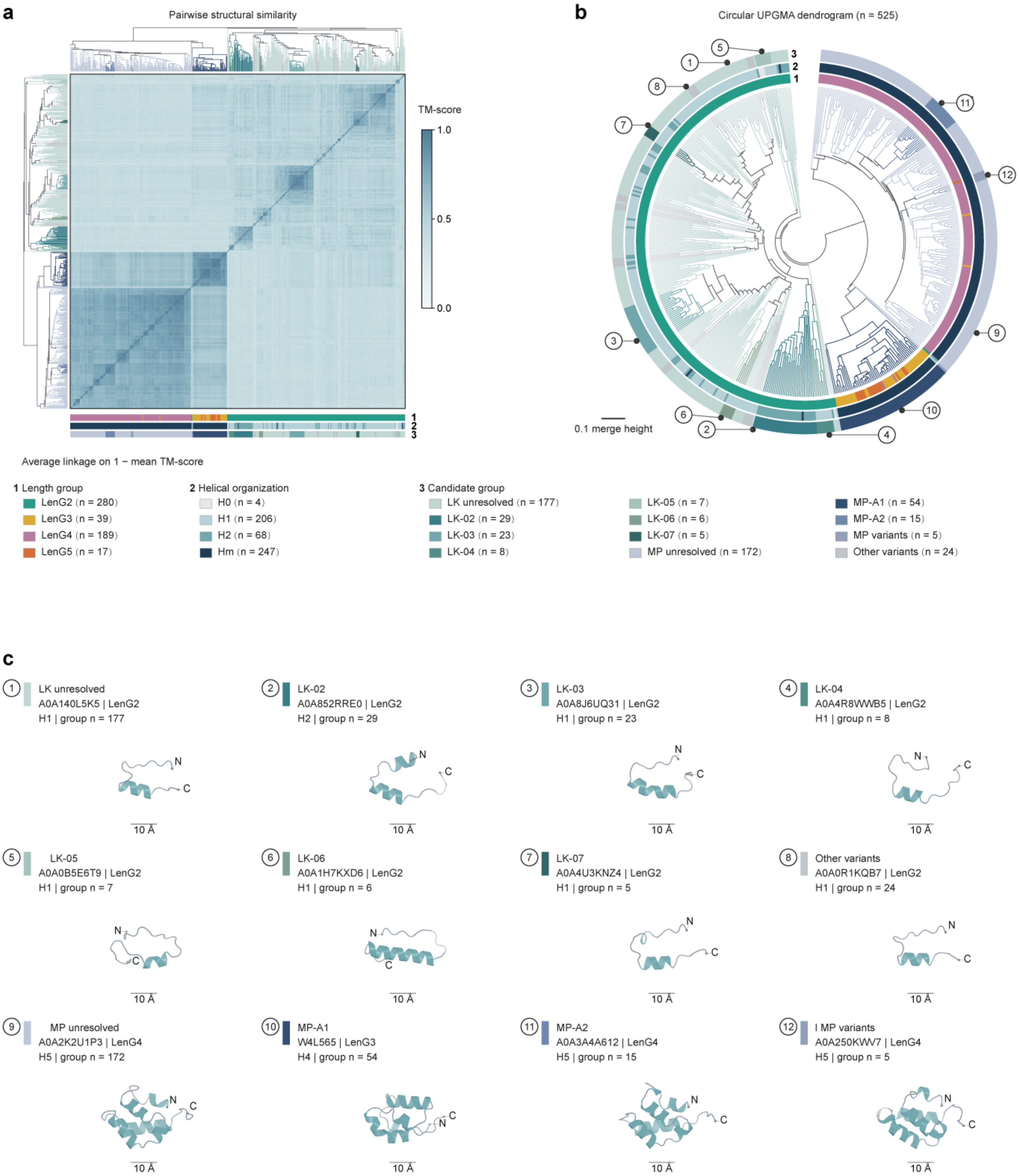



**Supplementary Fig. 31 | Structural diversity of CC-linkers in IS110 recombinases. a,** Pairwise TM-score matrix of 525 CC-linker structures, hierarchically clustered using average linkage on 1 − mean TM-score. **b,** Corresponding circular UPGMA dendrogram. Annotation tracks 1–3 in **a** and **b** indicate middle-region length group, helical organization and candidate structural group, respectively. H0, H1, H2 and Hm denote zero, one, two and three or more qualifying helical units, respectively. Branches are coloured by candidate structural group when all descendant members share the same assignment, and grey otherwise. The dendrogram scale bar represents a merge height of 0.1. **c,** Representative structures of the 12 displayed groups, annotated with protein accession, length group, exact number of helical units and group size. Circled numbers (1–12) link the representative structures in **c** to their corresponding positions in **b**. Unresolved and pooled groups do not represent validated discrete structural subtypes. Structural scale bars, 10 Å.

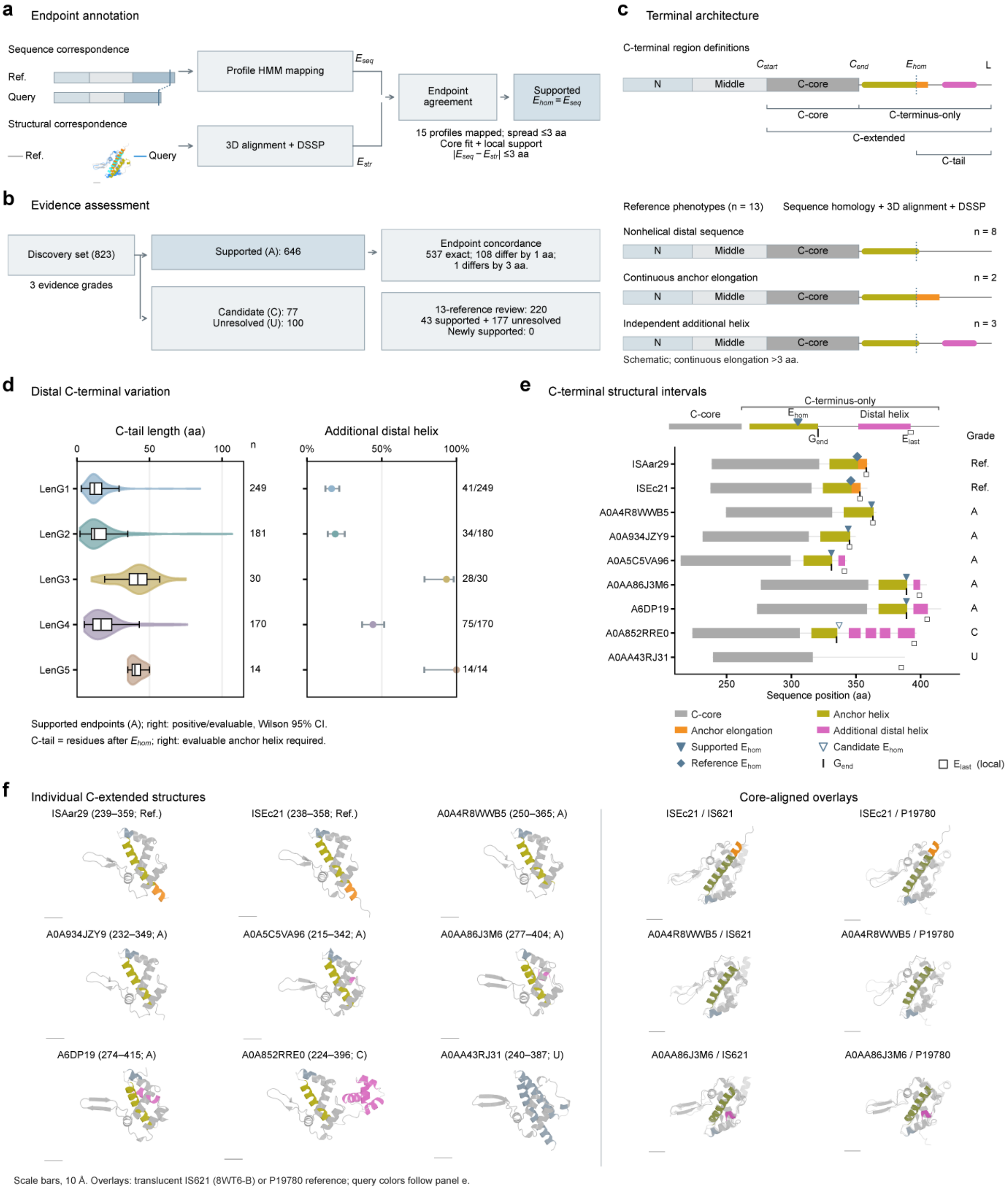


**Supplementary Fig. 32 | C-terminal architectural variation across IS110 recombinases. a,** Homology-guided annotation of the C-terminal endpoint based on sequence correspondence and local structural agreement. **b,** Evidence assessment of endpoint assignments across 823 recombinases. **c,** Definitions of C-terminal regions and three representative terminal structural phenotypes identified among 13 reference members. **d,** Distribution of C-tail lengths and frequency of additional distal helices across the five middle-region length groups (LenG1–LenG5). Only members with supported endpoints were included; proportions of additional distal helices are shown with Wilson 95% confidence intervals. **e,** C-terminal structural intervals of nine representative recombinases, showing the C-core, anchor helix, continuous anchor elongation, additional distal helices and annotated endpoints. $E_{hom}$, homologous endpoint; $G_{end}$, anchor-helix endpoint; Elast, endpoint of the last locally identified helix. A, supported; C, candidate; U, unresolved; Ref., reference annotation. **f,** Individual C-extended structures of the nine representatives and C-core-aligned superpositions of three selected examples against experimental IS621 (PDB 8WT6, chain B) and IS110 (AF-P19780-F1-model_v6). Structural colours correspond to the intervals in **e**, with reference structures shown in translucent grey. Scale bars, 10 Å.

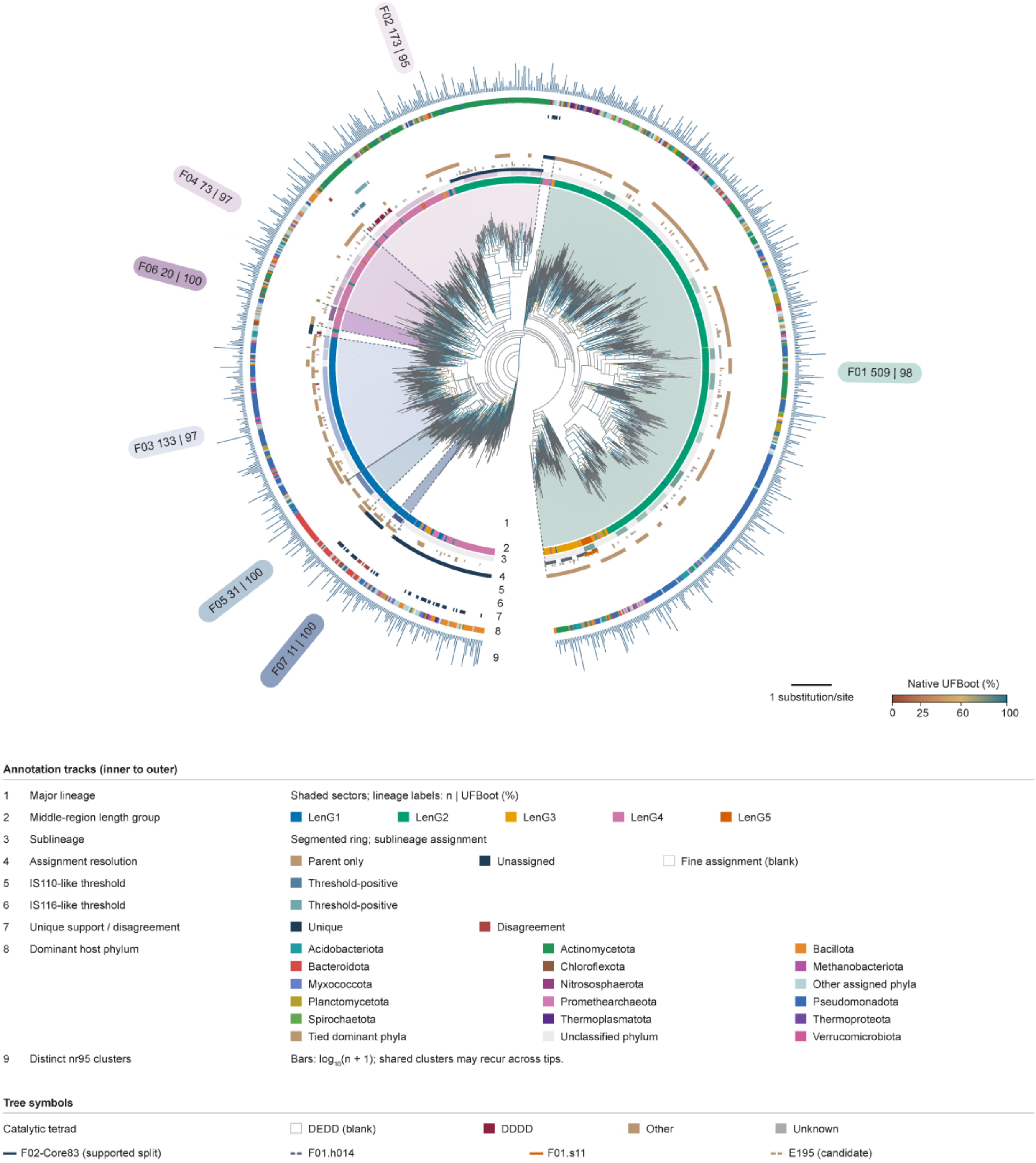


**Supplementary Fig. 33 | Phylogenetic relationships and associated diversification of IS110 recombinases.** Maximum-likelihood phylogram of 1,079 representative IS110 recombinases based on full-length protein sequence alignments. Shaded sectors indicate the seven major lineages (F01–F07), with labels showing the number of members and ultrafast bootstrap (UFBoot) support. Annotation tracks from inner to outer indicate (1) major lineage, (2) middle-region length group (LenG1–LenG5), (3) sublineage, (4) assignment resolution, (5) IS110-like profile assignment, (6) IS900-like profile assignment, (7) unique profile support or assignment disagreement, (8) dominant host phylum and (9) the number of distinct 95% sequence-identity clusters represented by each tip, displayed on a $\log_{10}(n + 1)$ scale. Catalytic RuvC motif variants, selected internal splits and reference recombinases are indicated by the corresponding symbols. Branch colours indicate UFBoot support, and branch lengths represent amino acid substitutions per site.

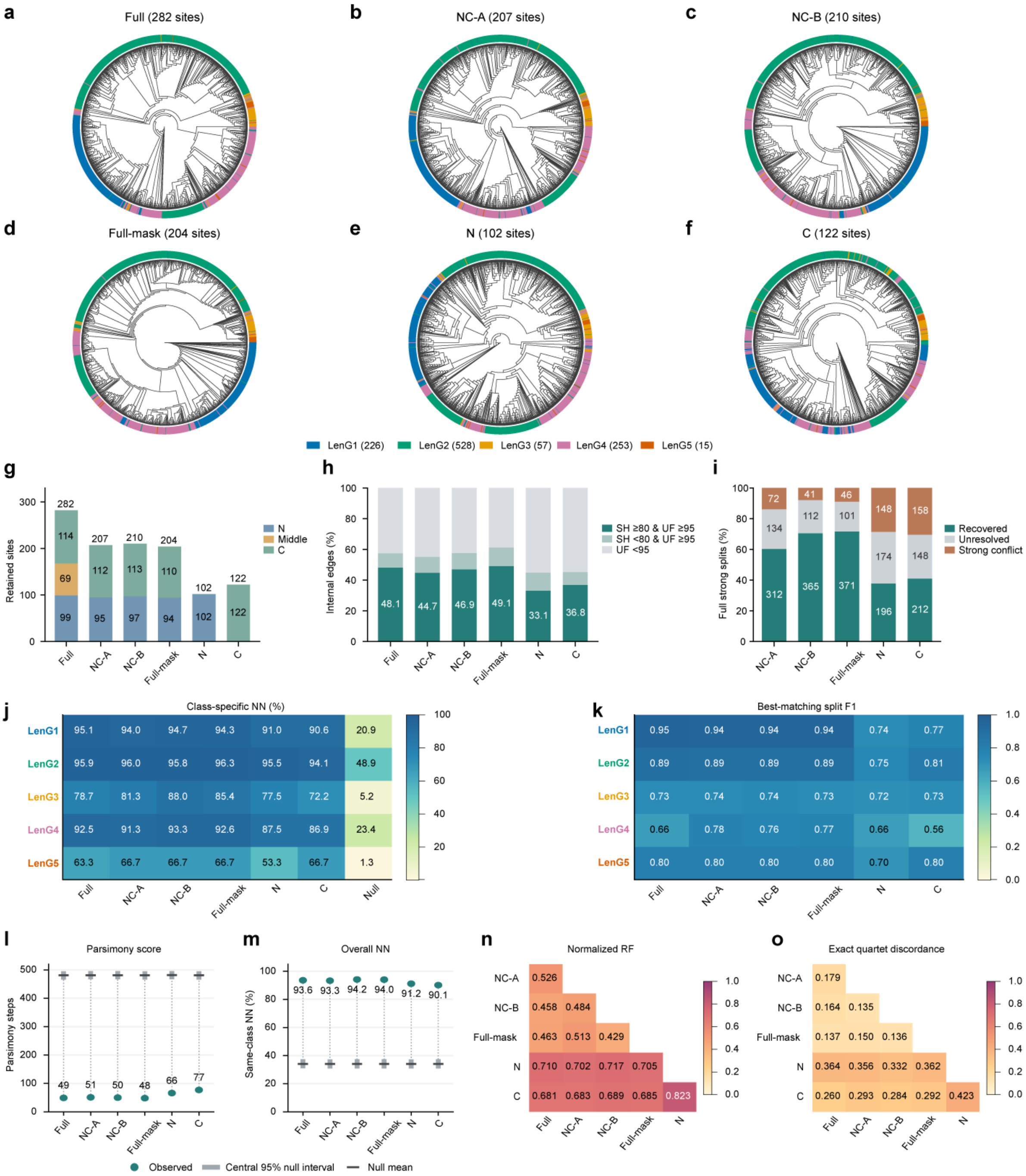



**Supplementary Fig. 34 | Phylogenetic association of middle-region length classes and cross-tree concordance.** **a–f**, Maximum-likelihood phylogenies of the same 1,079 representative IS110 recombinases inferred from six alignment configurations (Full, NC-A, NC-B, Full-mask, N and C). Outer rings indicate middle-region length classes (LenG1–LenG5). Circular cladograms were oriented for visual comparison without altering tree topology. **g**, Regional composition of retained alignment sites. **h**, Distribution of internal branch support based on SH-aLRT (SH) and ultrafast bootstrap (UF). **i**, Recovery, unresolved status and strongly supported conflicts of the 518 strongly supported Full-tree splits (SH $\geq$ 80 and UF $\geq$ 95). Numbers indicate split counts. **j**, Class-specific same-class nearest-neighbour (NN) proportions and their random-label expectations (Null). **k**, Maximum F1 scores quantifying membership agreement between each length class and either side of any phylogenetic split (F1 = 1 indicates exact class exclusivity). **l,m**, Parsimony scores (l) and overall same-class NN proportions (m) compared with 9,999 class-size-preserving label permutations. Circles, grey bars and horizontal ticks indicate observed values, central 95% null intervals and null means, respectively. NN was calculated using unweighted topological distances, averaging over all equally nearest neighbours. **n,o**, Pairwise normalized Robinson–Foulds (RF) distances (n) and exact quartet discordance (o).

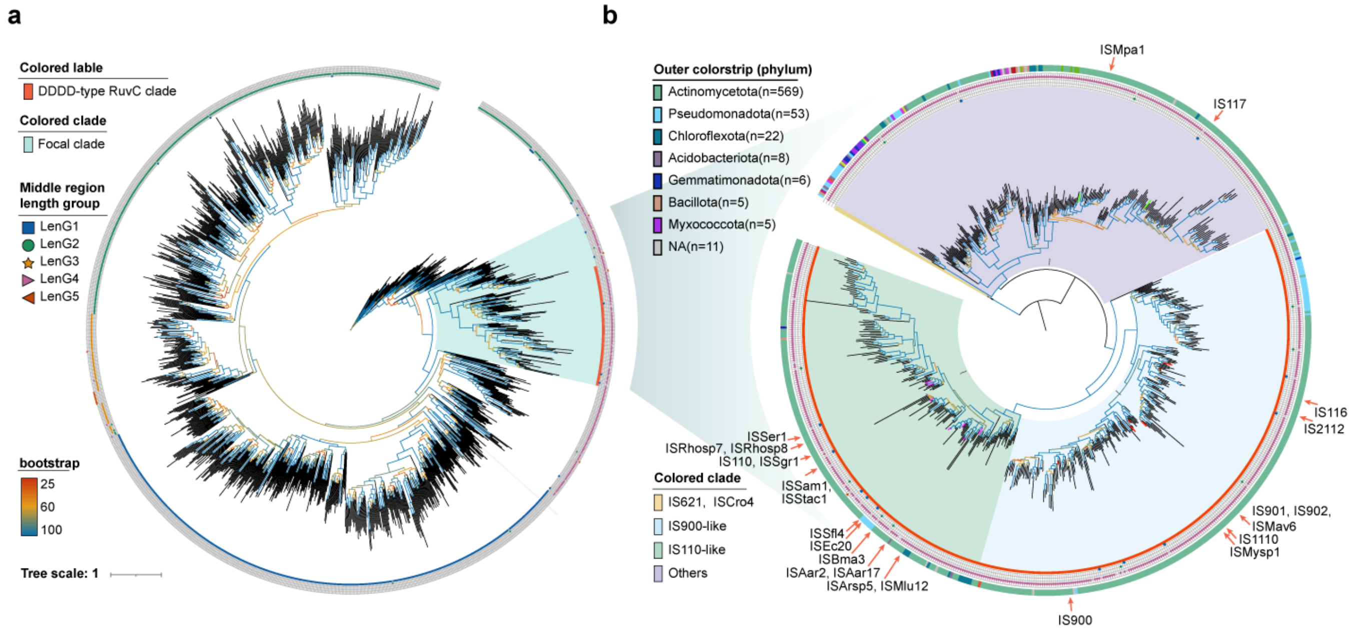



**Supplementary Fig. 35 | Phylogenetic distribution and diversification of DDDD-type IS110 recombinases.** **a**, Maximum-likelihood phylogeny of representative IS110 recombinases, annotated with middle-region length groups (LenG1–LenG5) and DDDD-type RuvC clades. The shaded sector indicates the focal clade selected for further investigation. **b**, Expanded phylogenetic analysis of recombinases associated with the focal clade, highlighting the IS110-like and IS900-like groups and their relationships with historically characterized IS elements. The outer colour strip indicates host phylum, with tip counts provided in parentheses. Branch colours indicate ultrafast bootstrap support, and arrows mark representative IS elements.

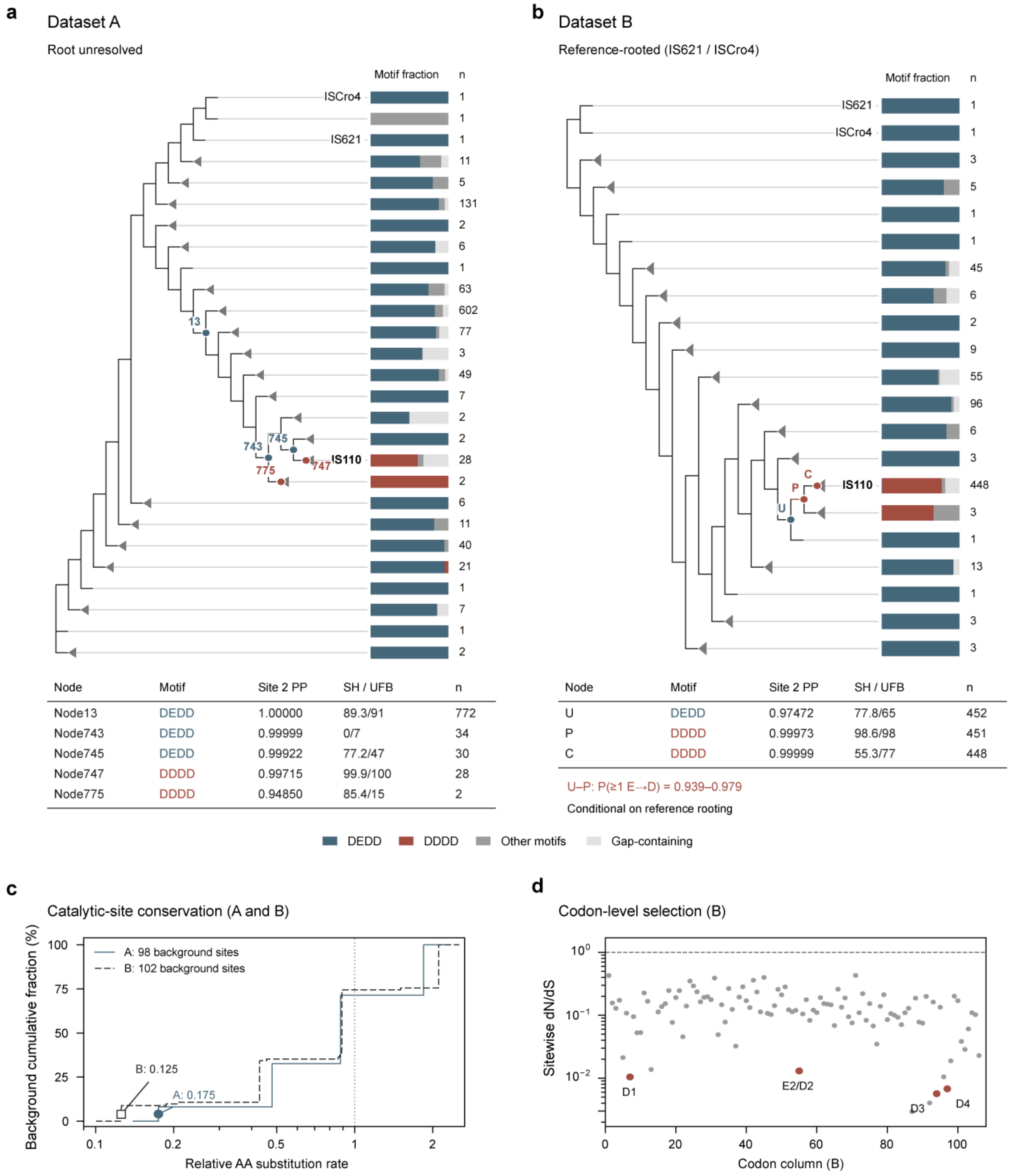


| Node | Motif | Site 2 PP | SH / UFB | n |
| --- | --- | --- | --- | --- |
| Node13 | DEDD | 1.00000 | 89.3/91 | 772 |
| Node743 | DEDD | 0.99999 | 0/7 | 34 |
| Node745 | DEDD | 0.99922 | 77.2/47 | 30 |
| Node747 | DDDD | 0.99715 | 99.9/100 | 28 |
| Node775 | DDDD | 0.94850 | 85.4/15 | 2 |

| Node | Motif | Site 2 PP | SH / UFB | n |
| --- | --- | --- | --- | --- |
| U | DEDD | 0.97472 | 77.8/65 | 452 |
| P | DDDD | 0.99973 | 98.6/98 | 451 |
| C | DDDD | 0.99999 | 55.3/77 | 448 |

**Supplementary Fig. 36 | Evolutionary diversification and selective constraints of the RuvC catalytic motif in IS110 recombinases. a,b**, Ancestral-state reconstruction of the RuvC catalytic tetrad in datasets A (1,083 tips) and B (706 tips). Collapsed maximum-likelihood cladograms show observed motif composition and reconstructed ancestral states at selected nodes. Tables summarize reconstructed motifs, marginal posterior probabilities of the second catalytic residue (site 2 PP), branch support values (SH-aLRT/UFBoot) and descendant tip counts (n). Dataset A is shown without validated rooting, whereas dataset B is rooted using IS621 and ISCro4 as references. **c**, Empirical cumulative distributions of relative amino acid substitution rates at non-catalytic RuvC sites, with the estimated rates of the four catalytic sites indicated for each dataset. **d**, Sitewise dN/dS estimates obtained by fixed-effects likelihood (FEL) analysis of 667 coding sequences from dataset B. Red dots indicate the four catalytic positions, and the dashed line indicates dN/dS = 1. Inferred motif transitions are conditional on the adopted tree topology and rooting strategy.

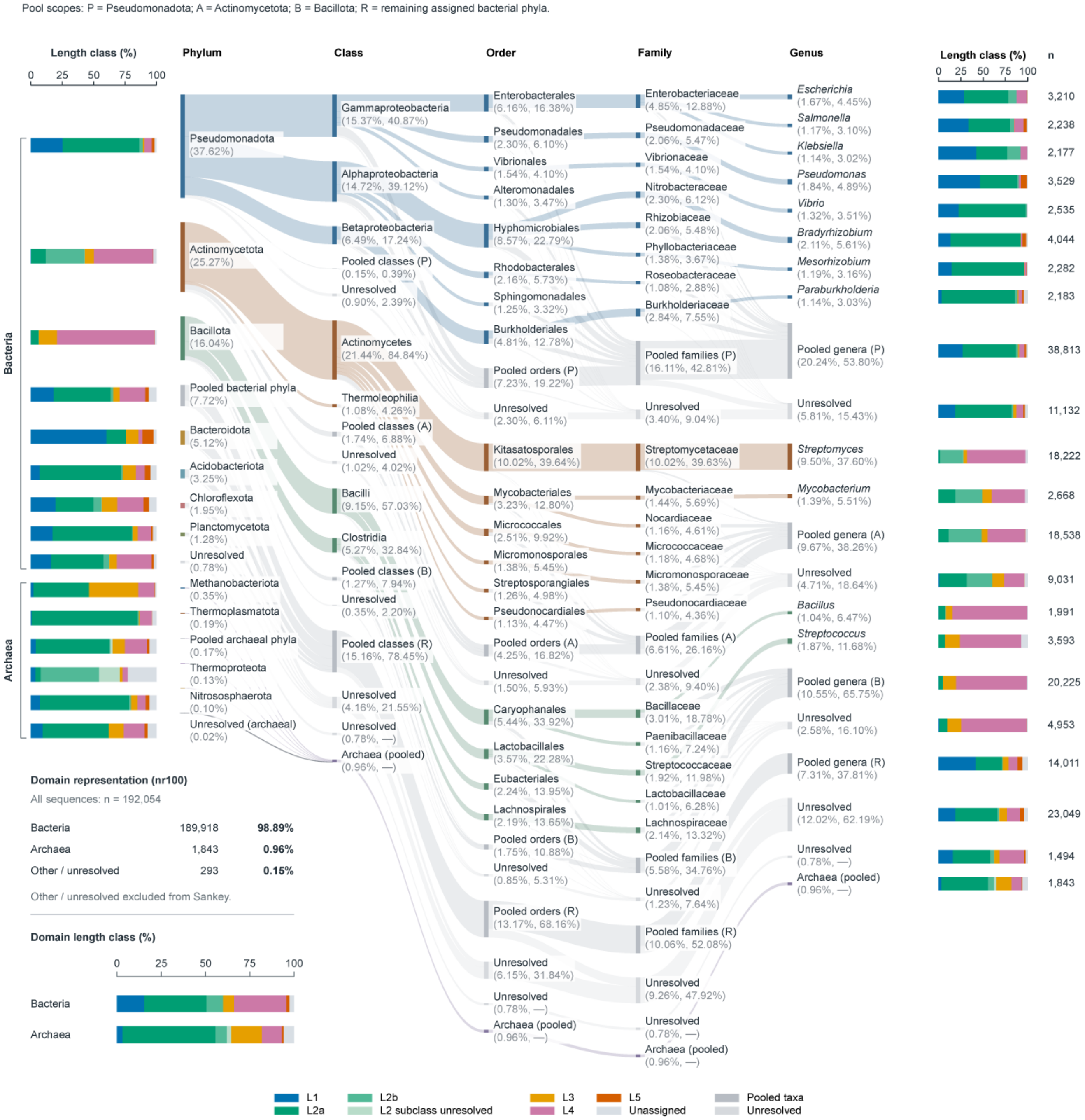


**Supplementary Fig. 37 | Taxonomic distribution of IS110 recombinases and their middle-region length groups.** The Sankey diagram shows the taxonomic distribution of 191,761 non-redundant (nr100) bacterial and archaeal IS110 recombinases from phylum to genus, with ribbon widths proportional to sequence counts. Percentages indicate global representation at the phylum level and both global and within-phylum representation at lower ranks, where applicable. Low-abundance named taxa are pooled, whereas missing taxonomic assignments are designated as unresolved. Archaeal taxa are pooled below the phylum level. Stacked bars show the relative composition of middle-region length groups within each indicated taxonomic group.

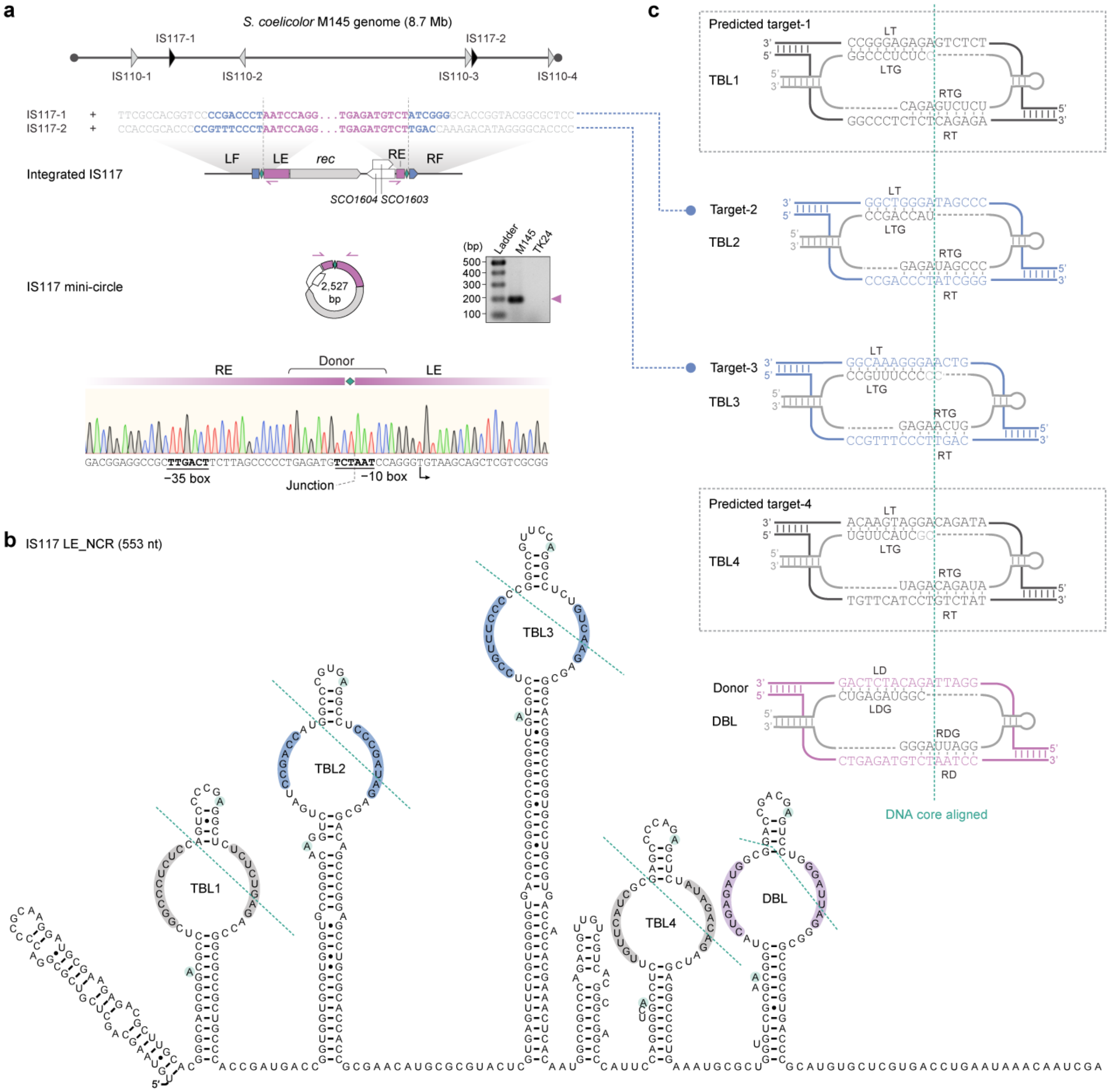


**Supplementary Fig. 38 | Re-interpreting IS117 in the context of bridge recombination. a**, Two integrated copies of IS117 are present in the *S. coelicolor* M145 genome. IS117 (2,527 bp) is larger than the IS110 (1,540 bp) owing to a longer LE (562 bp) and additional cargo gene (528 bp). IS117 minicircle was detected by PCR using a divergent primer pair. Sanger sequencing of the PCR product confirmed the RE-LE junction sequence. Notably, the two integrated copies are flanked by different target sequences, (CCGACCCT/ATCGGG) or (CCGTTTCCCT/TGAC). **b**, Predicted multiple stem-loop array of IS117 LE_NCR. Flipped-out A nucleotides characteristic of bRNAs are shaded in light green. **c**, Predicted base-pairing of TBL2 and TBL3 with two distinct targets, and of the DBL with the donor. The substrates of the other loops remain unknown.

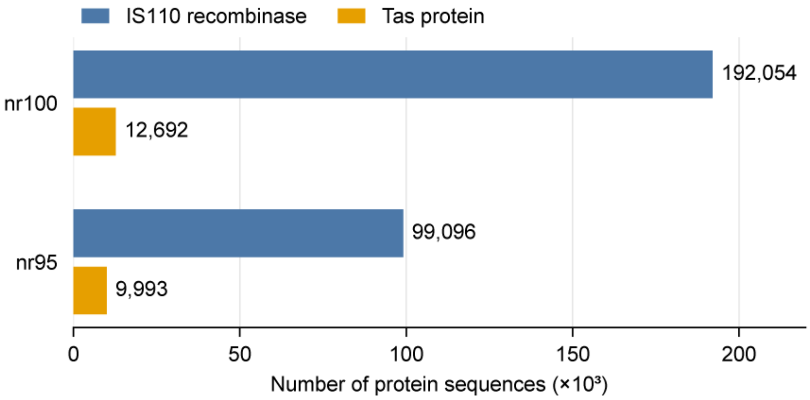


**Supplementary Fig. 39 | Comparison of non-redundant sequence repertoires of IS110 recombinases and Tas proteins.** Numbers of representative protein sequences in the two collections following sequence deduplication at 100% (nr100) and 95% (nr95) amino acid sequence identity thresholds.

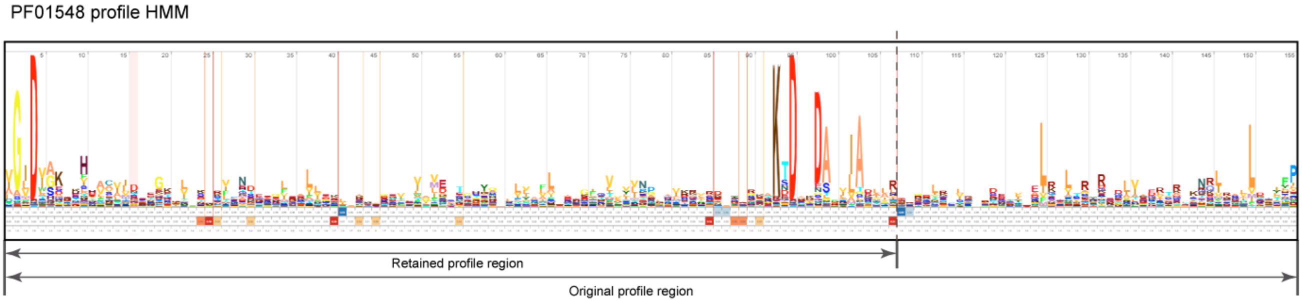


**Supplementary Fig. 40 | Modification of the PF01548 HMM profile to delineate the N-terminal RuvC domain.** Inspection of the PF01548 alignment indicated that the original profile encompassed both the N-terminal RuvC domain and the first α-helix of the coiled-coil region. The profile boundaries were therefore revised to correspond to the N-terminal RuvC domain, guided by previously reported domain definitions[1,6]. The PF01548 alignment-full file was downloaded from InterPro, and alignment columns corresponding to model positions 1–107 were retained to exclude the first coiled-coil α-helix. The resulting alignment was used to build a revised profile, designated PF01548-N1, using HMMER hmmbuild.

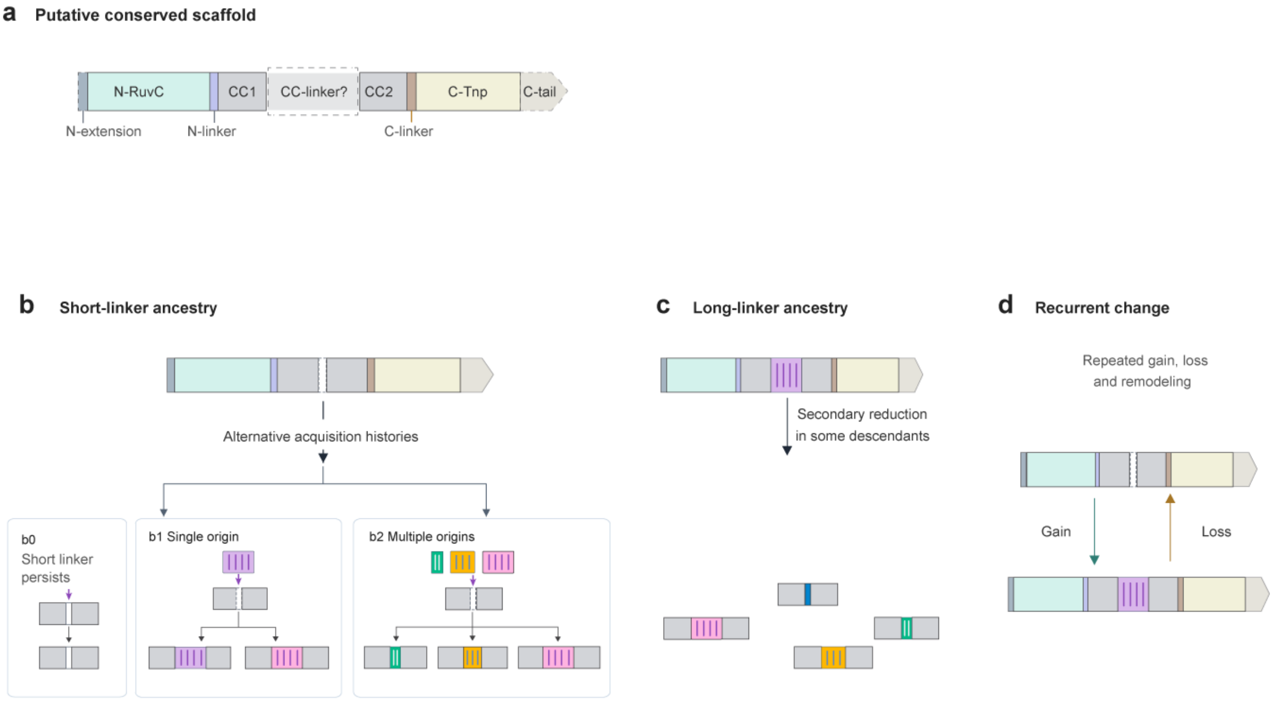


**Supplementary Fig. 41 | Hypothetical evolutionary scenarios for CC-linker diversification in IS110 recombinases.** **a**, Putative conserved ancestral protein scaffold with an unresolved CC-linker configuration. **b**, Short-linker ancestry, involving retention of the ancestral state (b0), a single ancestral acquisition followed by structural remodeling (b1), or multiple independent acquisitions (b2). **c**, Long-linker ancestry, involving retention or secondary shortening of an ancestral structured CC-linker. **d**, Recurrent gain, loss and structural remodeling of CC-linkers across multiple lineages, potentially accompanying either scenario in **b** or **c**. These scenarios represent evolutionary hypotheses rather than reconstructed evolutionary histories.

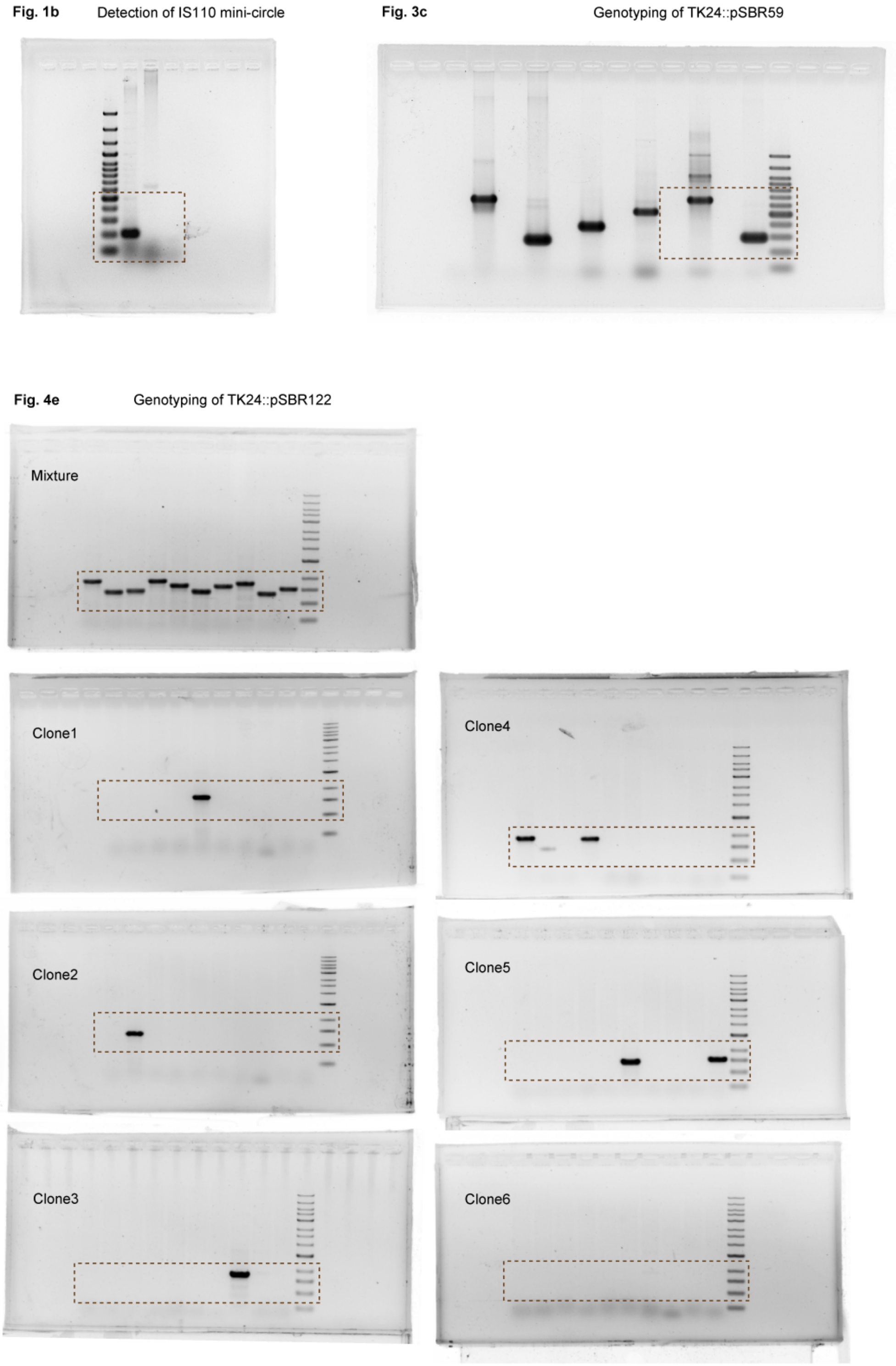



**Supplementary Fig. 42 | Uncropped images of gels in Main Text.**

**Supplementary Fig. 5b**

Analysis of IS110 excision

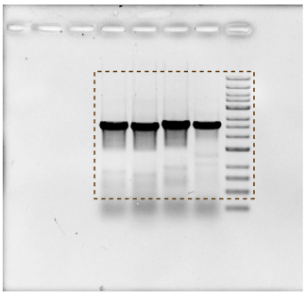

**Supplementary Fig. 38a**

Detection of IS117 mini-circle

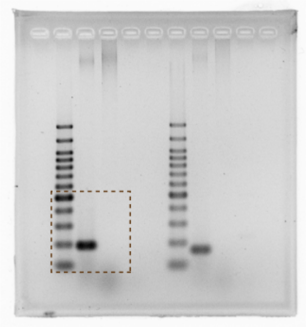

**Supplementary Fig. 6b**

Genotyping of TK24::pSBR06

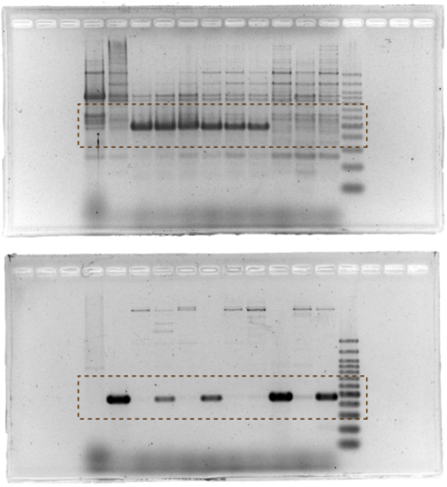

**Supplementary Fig. 6c**

Genotyping of TK24::pSBR44b

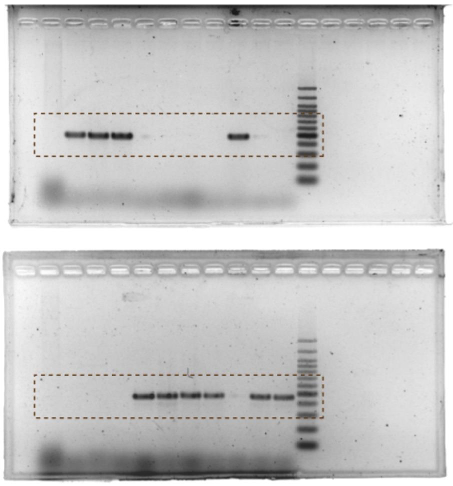

**Supplementary Fig. 21**

Genotyping of TK24::pSBR34

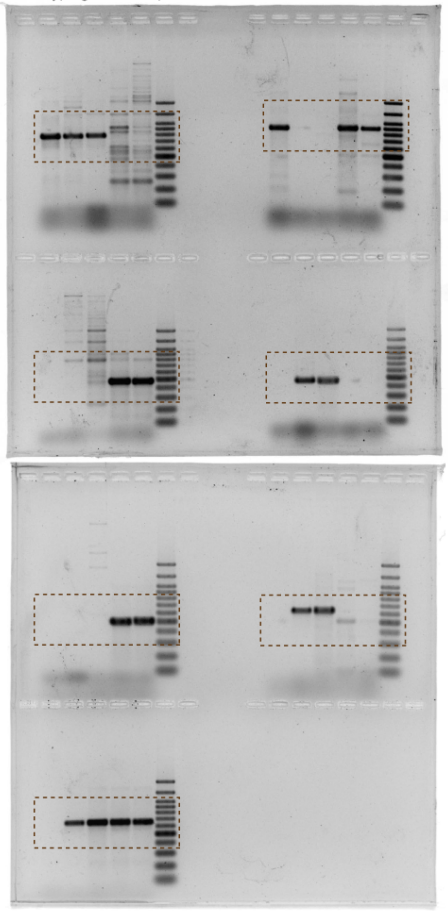

Genotyping of TK24::pSET152, TK24::pSET-RK682

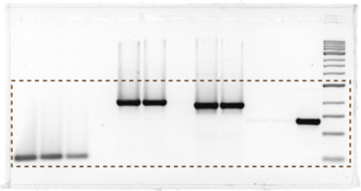

**Supplementary Fig. 43 | Uncropped images of gels in Supplementary Figures.**
